# Maternal RNA dynamics and energy-store changes during early embryogenesis in the kissing bug *Rhodnius prolixus*

**DOI:** 10.64898/2026.12.14.773918

**Authors:** Mateus Berni, Vitor Coelho, Tarcisio Fontenele de Brito, Stephanie Serafim de Carvalho, Attilio Pane, Helena Araujo, Isabela Ramos, Carlos Logullo, Rodrigo Nunes-da-Fonseca

## Abstract

The maternal-to-zygotic transition (MZT) couples maternal RNA remodeling with the onset of embryonic gene expression, but its timing outside rapidly developing dipterans is poorly resolved. We compared unfertilized eggs of the Chagas disease vector *Rhodnius prolixus* with embryos at 0–6 h and 6–12 h after oviposition using RNA-seq, RT-qPCR and energy-store measurements, and integrated a published 12–48 h transcriptome series. Abundance-change ranking identified 602 and 524 changed genes across the two intervals. Most early increases (76%) involved transcripts already present in unfertilized eggs, only ten genes rose from <1 to ≥5 TPM by 0–6 h, and zygotic markers such as *twist* and *even-skipped* remained undetectable for 12 h. Glycogen decreased and triglycerides increased without coordinated changes in enzyme transcripts, whereas oxidative-phosphorylation transcript abundance dipped in the single retained 0–6 h library. In the published series, 350 candidate genes, including twist, hairy and caudal, increased in abundance from 12 to 48 h. Including public unfertilized and 0 h samples in the early reference reduced the set to 132. The 350 candidates had shorter 3′UTRs and modestly fewer introns in the representative transcript, and their tested proximal promoters showed no Zelda/TAGteam enrichment despite abundant maternal *zelda* transcripts. Thus, early *R. prolixus* development is dominated by remodeling of maternal RNAs and energy stores, whereas developmental-regulator transcripts increase from around blastoderm formation, without enrichment of the canonical dipteran promoter signature.

**Simple Summary:** Early animal development depends on molecules that the mother places in the egg, before the embryo’s own genes take control. This handover has been studied mostly in fast-developing flies and fish, and little is known about it in other insects. We studied the kissing bug *Rhodnius prolixus*, a blood-feeding insect that transmits Chagas disease and whose embryos develop slowly. By measuring gene activity in unfertilized eggs and in embryos during the first 12 hours after egg laying, and by comparing these data with a public dataset covering later stages, we found that the first 12 hours are dominated by changes in messages inherited from the mother and by the use of stored energy, with glycogen decreasing and fat increasing. Messages of genes that build the body plan increased in abundance later, between 12 and 48 hours, around the time the embryo forms its first cell layer. Unlike in the fruit fly, the control regions of these genes were not enriched for the short sequence signal recognized by a key fly regulator. These results suggest that the timing and control of this handover vary among insects and provide a reference for studying the development of an important disease vector.

## 1. Introduction

The triatomine bug *Rhodnius prolixus* is a major vector of *Trypanosoma cruzi*, the agent of Chagas disease, and a classical model of insect physiology whose genome revealed adaptations to hematophagy and parasite interaction [1]. As a hemimetabolous, short-germ insect, it specifies anterior segments early and generates posterior segments sequentially from a growth zone, an ancestral mode of insect embryogenesis that contrasts with the simultaneous segmentation of long-germ *Drosophila melanogaster* [2]. Early embryogenesis is slow: at 28 °C, nuclear divisions take place in the interior of the egg during the first 6 h after oviposition, nuclei reach the periphery between 6 and 12 h, the blastoderm forms between 12 and 24 h, with membranes surrounding blastoderm nuclei by about 18 h, gastrulation begins at about 24 h, segmentation starts between 36 and 48 h, and nymphs hatch after about 14 days [3,4]. This extended timeline makes *R. prolixus* a valuable model for investigating how the earliest developmental transitions are orchestrated over a long time period rather than compressed into a few hours.

Across animals, the first steps of development rely on RNAs and proteins deposited during oogenesis, and developmental control is progressively transferred to the zygote during the maternal-to-zygotic transition (MZT), which couples the clearance of maternal transcripts with zygotic genome activation (ZGA) [5–8]. Rather than an abrupt switch, the MZT integrates RNA decay, translational control, chromatin remodeling, cell-cycle changes, and metabolic reprogramming [7,9]. In *Drosophila melanogaster*, maternal RNA clearance is initiated by maternally encoded RNA-binding proteins such as Smaug, Brain tumor, and Pumilio and reinforced by zygotic microRNAs [10–12], this latter process being conserved in vertebrates [13]. At egg activation, *Drosophila* eggs also undergo extensive changes in translation, poly(A)-tail length, and protein phosphorylation without new transcription [14,15], and activation can occur independently of fertilization [16]. Because the same gene can contribute both maternally supplied and zygotically transcribed RNAs, changes in steady-state RNA abundance alone do not identify the origin of a transcript.

In *D. melanogaster*, ZGA proceeds in minor and major waves [17,18] and depends on the pioneer-like factor Zelda, which binds TAGteam (CAGGTAG) elements and establishes chromatin accessibility at early enhancers and promoters [19–23]. Zelda acts together with the GA-binding factors GAGA factor (GAF, encoded by *Trithorax-like*) and CLAMP [24,25]. The earliest zygotic transcripts of flies and vertebrates are short and intron-poor, consistent with the constraint imposed by rapid nuclear cycles [26,27]. A transcriptomic atlas of 61 species from 13 phyla recently described these features, showing that zygotic genes are shorter, have fewer introns, and are phylogenetically younger than maternal genes, and that ZGA timing tracks a proxy for the nuclear-to-cytoplasmic ratio [28].

Whether this regulatory logic applies to other arthropods remains open to debate. Even among drosophilids, the sets of maternally deposited and zygotically expressed transcripts evolve rapidly [29], and the transcription factors that initiate genome activation also differ between lineages. Zelda is a Pancrustacea-specific factor that participates in the MZT and posterior segmentation of the beetle *Tribolium castaneum*, is required for gastrulation and posterior elongation in *R. prolixus* [30] and activates zygotic gene expression during blastoderm formation in the cockroach *Blattella germanica* [31]. Even within Diptera, its deployment varies: *Drosophila zelda* transcripts are maternally provided, whereas in the mosquito *Aedes aegypti*, *zelda* is first expressed zygotically at cellularization, while the candidate pioneer transcriptional factors CLAMP, GAF, and Grainyhead are maternally supplied [32]. Spiders lack Zelda altogether; in *Parasteatoda tepidariorum*, zygotic gene activation and endoderm specification instead depend on *fuchi nashi*, a lineage-specific, fast-evolving GATA-like gene whose knockdown alters chromatin accessibility [33]. MZT in Hemipterans, however, remains largely unexplored. In *R. prolixus*, transcriptomes of previtellogenic ovaries and mature unfertilized eggs identified thousands of maternally deposited transcripts, including *zelda* and *pumilio* [34], and profiling from vitellogenic ovaries to the germ-band anlage revealed widespread maternal deposition of developmental genes [35]. Targeted studies have shown that maternal Bone Morphogenetic Protein (BMP) and Toll signaling, as well as Calpain proteases, pattern the embryonic dorsal–ventral axis and that *Toll*, *dorsal*, *cactus,* and *short gastrulation* transcripts, mainly maternal at 0–6 h, are produced zygotically by 18–24 h [3,36,37]. In addition, segmentation genes such as *giant* and *mille-pattes* are maternally supplied or expressed in localized domains from blastoderm stages onward [4,38,39]. However, when the embryonic expression program emerges at the genome scale and which cis-regulatory elements are involved remain unknown.

Here, we generated RNA-seq data from unfertilized eggs and fertilized embryos during the first 12 h after oviposition, together with RT-qPCR data and measurements of energy stores. We also integrated an independent 12–48 h time series and analyzed promoter motifs of early-changing and candidate zygotic genes. Compared with previous transcriptomes of this species, which sampled ovaries, mature eggs and embryos at 0, 12, 24 and 48 h [34,35], these data add resolution within the first 12 h after oviposition and relate RNA dynamics to energy stores. We show that the first 12 h of embryogenesis are dominated by changes in the abundance of maternally supplied RNAs and by remodeling of energy reserves, whereas a larger set of developmental regulators increases in abundance later, between blastoderm and germ-band formation. Promoters of neither early-changing nor later candidate genes are enriched for the Zelda/TAGteam signature that marks the Drosophila MZT, suggesting that the regulatory logic of genome activation may have diverged in this hemipteran.

## 2. Materials and Methods

### 2.1. Insect rearing and sample collection

*R. prolixus* were maintained at 28°C and 70–80% relative humidity and fed on rabbit blood as previously described [3]. Animal care and experimental protocols followed the guidelines of the Committee for Evaluation of Animal Use for Research of the Federal University of Rio de Janeiro (CEUA-UFRJ #01200.001568/2013-87, order number 155/13). Developmental stages follow the staging system previously established under these conditions [3,4]. Briefly, unfertilized eggs (UNF) were laid by virgin females and fertilized embryos (FE) by mated females. Eggs were collected in 6-h windows: UNF 0–6 h after oviposition, and FE 0–6 h or 6–12 h after oviposition. The same pools of mated females were used for 0–6 h and 6–12 h embryo collections, to decrease sample variability. Samples were immediately placed in TRIzol Reagent (Thermo Fisher Scientific). All times refer to oviposition rather than to a directly observed fertilization event; the UNF/FE comparison therefore includes possible effects of maternal mating status as well as fertilization-associated and developmental changes.

### 2.2. RNA extraction, library construction and sequencing

Total RNA was extracted from pools of 18 eggs/embryos using TRIzol following the manufacturer’s protocol, treated with DNase I (Thermo Fisher Scientific) and quantified by NanoDrop. RNA integrity was evaluated on an Agilent TapeStation (Agilent Technologies, CA, USA). Library preparation and sequencing were performed at the Central Laboratory of High Performance Technologies in Life Sciences (LaCTAD, University of Campinas, Brazil). The six libraries of the primary dataset were indexed with Illumina TruSeq adapters and sequenced together in a single lane of an Illumina HiSeq 2500 rapid-run flow cell as single-end 101-bp reads (flow cell and lane in Table S1). Strand-specificity analysis (RSeQC infer_experiment) assigned 49.5–50.4% of reads to each orientation, confirming that they are unstranded. The primary dataset comprises two UNF libraries (UNF-a and UNF-b), two FE 0–6 h libraries (FE 0–6 h-a and FE 0–6 h-b) and two FE 6–12 h libraries (FE 6–12 h-a and FE 6–12 h-b) (original sample identifiers in Table S1). FE 0–6 h-b had read and mapping statistics comparable to those of the other libraries, but its expression levels agreed less well with RT-qPCR measured on separate 0–6 h samples (Pearson r = 0.63 versus 0.77 for FE 0–6 h-a across 19 assays; Table S1). It was therefore excluded from the primary analysis; hereafter, “FE 0–6 h” refers to library FE 0–6 h-a. Because this choice was guided by RT-qPCR, agreement between RT-qPCR and RNA-seq at this stage is not an independent validation. As the stage is represented by a single library, we repeated the classification pipeline (i) substituting FE 0–6 h-b for FE 0–6 h-a and (ii) using both as replicates. Neither analysis reproduced the transient-increase class (only 3.9% and 1.5% of its 204 genes, respectively, were again assigned to it), which we therefore treat as specific to FE 0–6 h-a rather than as a general feature of the 0–6 h transition. Two further libraries labeled FE 0–6 h (F1, F2), prepared in a separate batch with a strand-specific protocol, contained a much larger ribosomal fraction and clustered apart from all other samples (Figure S1); because their developmental stage could not be confirmed, they were not used to define any gene class and are shown only in quality-control analyses.

### 2.3. Read processing, mapping and quantification

Reads were quality- and adapter-trimmed with Trim Galore, a wrapper of Cutadapt (-q 20, – length 20) [40]. Ribosomal reads were removed computationally by alignment with BWA-MEM [41] against a curated *R. prolixus* rRNA reference, retaining unmapped reads. Clean reads were aligned to the genome of *R. prolixus*, RefSeq assembly GCF_049639745.1 [42], with STAR [43], and transcripts were assembled per sample with StringTie and merged across samples [44]. Transcript abundances were estimated with Salmon [45], and transcript TPMs were summed per RefSeq gene using the GFF3 annotation. To remove differences in the TPM budget attributable to rRNA and to additional assembled transcripts (our retained libraries captured 72–75% of TPM on shared protein-coding genes, versus >99% for the public libraries), every library was renormalized over a common universe of 12,241 protein-coding genes represented in all quantified libraries before arithmetic group means were calculated. This common denominator does not remove differences in library preparation and does not provide absolute RNA copies per egg. RPKM values are used only where they are the native output of GFOLD (Figure 1 and expression filters of GFOLD-based sets) and for intronic read density.

**Figure 1.**
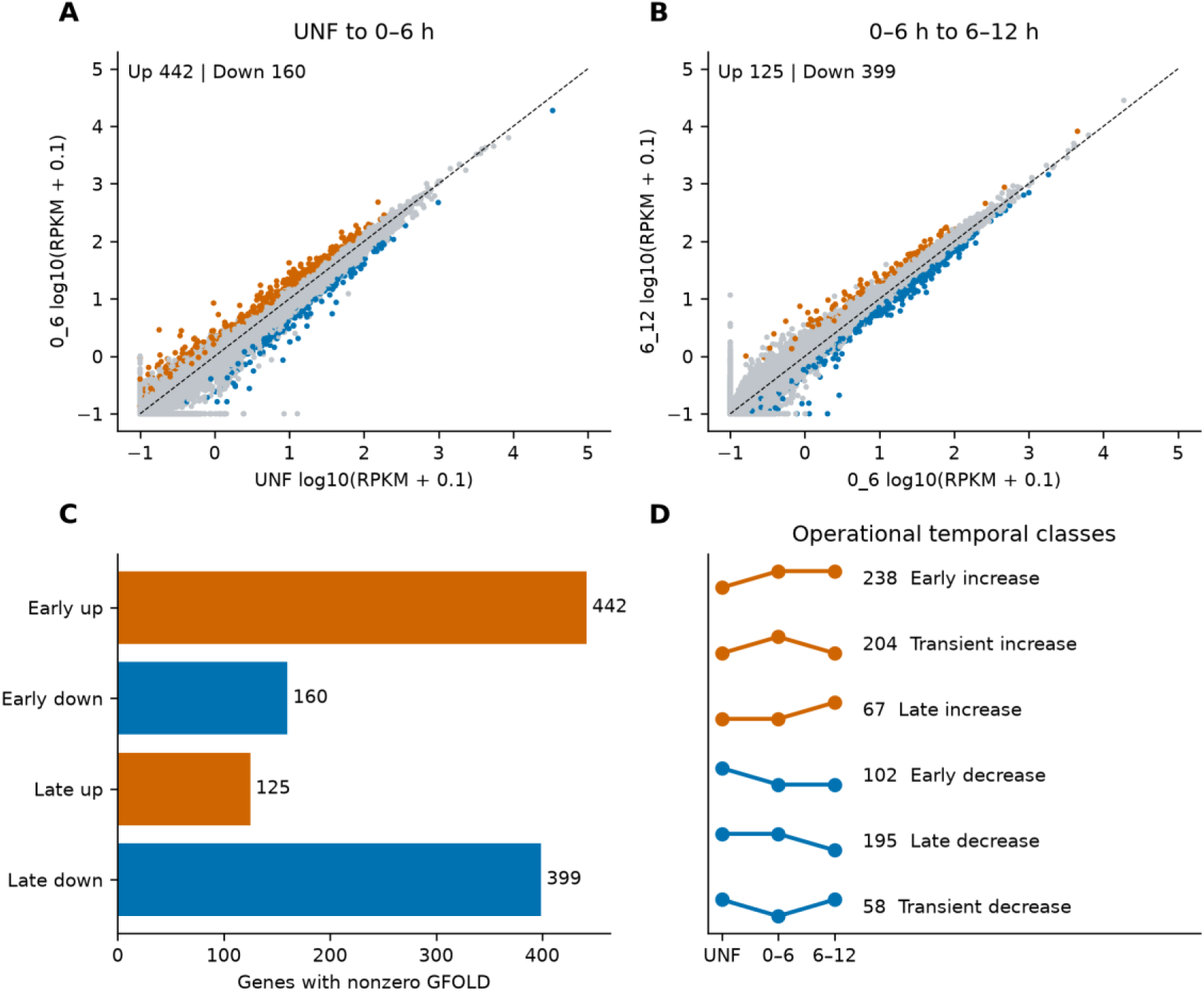
RNA changes between unfertilized and fertilized *R. prolixus* eggs form candidate temporal classes. (A, B) Gene-level expression, log_10_(RPKM + 0.1), in unfertilized eggs (UNF) versus fertilized embryos at 0–6 h (A) and in 0–6 h versus 6–12 h embryos (B). Orange and blue indicate positive and negative GFOLD scores; gray indicates GFOLD = 0. (C) Number of genes with nonzero GFOLD per contrast. (D) Candidate temporal classes defined by the signs of both contrasts; trajectories are schematic. Nonzero GFOLD scores rank candidate changes and are not replicate-based significance tests; the 0– 6 h stage is represented by a single library.

### 2.4. Abundance-change ranking and temporal classes

Because the FE 0–6 h stage is represented by a single library, expression changes were ranked with GFOLD v1.1.4, which estimates a posterior generalized fold change suited to limited replication [46]. Two contrasts were evaluated over 16,149 annotated genes: UNF (two libraries) versus FE 0–6 h, and FE 0–6 h versus FE 6–12 h (two libraries). A nonzero GFOLD score defines an operational change in the indicated direction; it is not a replicate-based false-discovery rate, and a zero score is not evidence of equivalence. Combining the signs of both contrasts defined six candidate classes: early increase (up/no change), transient increase (up/down), late increase (no change/up), early decrease (down/no change), late decrease (no change/down) and transient decrease (down/up). Control sets of non-changing genes had GFOLD = 0 and |log_2_FC| < 0.5 in both contrasts and RPKM ≥ 1 in at least one stage. Because the single FE 0–6 h library enters the two contrasts with opposite signs, a library-specific deviation would generate an apparent transient trajectory; transient classes are therefore treated as candidates for validation. Gene classes, normalized expression matrices and gene sets are provided in Data S1.

### 2.5. Functional annotation and Gene Ontology enrichment

RefSeq proteins were annotated with eggNOG-mapper v2 [47], and GO terms were propagated through is_a ancestry in go-basic (release 2026-07-26) [48] with GOATOOLS [49]. Hypergeometric tests used expressed, GO-annotated genes as background and terms represented by 10–500 background genes. All eligible terms, including those without target overlap, were included in Benjamini–Hochberg (BH) correction within each gene set. Significant terms were collapsed for display when their contributing genes overlapped with a Jaccard index ≥ 0.6. Enrichment and promoter analyses used the six classes together with contrast-level sets (early up and early down, late up and late down: all genes with a positive or negative GFOLD score in the first or second contrast), which overlap the classes by construction. Orthologs of *D. melanogaster* MZT regulators and zygotic genes were identified as reciprocal best hits with DIAMOND in more-sensitive mode (E < 10^−10^) [50].

### 2.6. Gene architecture

For each protein-coding gene, a representative coding transcript was selected by longest CDS, then longest spliced transcript, and finally transcript identifier. The annotated gene span, representative-transcript intron number, and spliced 3′UTR length were calculated independently; genes without an annotated 3′UTR were excluded from UTR comparisons. Maximum intron number and maximum 3′UTR length across coding isoforms were tabulated as sensitivity measures. Groups were compared with two-sided Mann–Whitney tests, reporting rank-biserial effect sizes and BH correction across all architecture comparisons. Early classes were compared with expressed non-changing genes, and later candidates with genes expressed maternally (≥ 10 TPM in UNF) outside the candidate set. As a biological positive control, the identical test was applied to *Drosophila* genes with known maternal/zygotic status from single-embryo allele-specific RNA-seq [18]; it correctly detects shorter 3′UTRs and fewer introns in zygotically active genes relative to maternal-only genes (Figure S2), confirming sensitivity to a genuine architectural signature.

### 2.7. Integration of an independent developmental time course

To extend the analysis beyond 12 h, we reanalyzed RNA-seq data from Pascual and Rivera-Pomar [35] (BioProject PRJNA694974), which include unfertilized eggs and embryos sampled at single time points 0, 12, 24, and 48 h after oviposition from pools of 150 embryos. Both colonies were reared at 28 °C [35]. The original study describes 24 h embryos as cellular blastoderm and 48 h embryos as the onset of germ-band formation [35]; in this manuscript, based on the staging of our colony at the same temperature [3,4], we relate 12, 24 and 48 h approximately to the onset of blastoderm formation, the onset of gastrulation and early segmentation, respectively. Because colonies and staging criteria differ between laboratories, these correspondences are approximate. Reads were depleted of rRNA with the same BWA-MEM reference, quantified with Salmon against RefSeq transcripts and summed per gene. The public study does not report whether libraries were poly(A)-selected or rRNA-depleted. The primary analysis used the 12, 24 and 48 h libraries, which share one protocol. The public UNF library (74.6% ribosomal reads, 12.2 of 48.2 million reads retained after depletion and the lowest mapping rate of the series) and the 0 h library (10.5 million reads after depletion) were used only in sensitivity analyses, because the unfertilized stage of this work is represented by the libraries generated here.

Following Campo-Bes et al. [28], sharp-onset candidates had < 1 TPM at 12 h and in each group mean of this study, and ≥ 10 TPM at 48 h. Gradual candidates had a pre-onset maximum ≥ 1 TPM, log_2_[(TPM_48_ + 1)/(TPM_12_ + 1)] ≥ 2, ≥ 10 TPM at 48 h and 48 h expression more than four times the highest group mean of this study. The classes are mutually exclusive, and “candidate zygotic expression” denotes an increase in abundance compatible with an embryonic contribution rather than directly measured synthesis. Maternal-decline genes had ≥ 10 TPM in our UNF group and at 12 h and log_2_[(TPM_48_ + 1)/(TPM_12_ + 1)] ≤ −1; stable controls had ≥ 10 TPM in UNF and |log_2_ ratio| < 0.5 between 12 and 48 h. Sensitivity analyses applied the early thresholds to individual retained libraries, used 24 h as the endpoint, or added the public UNF and 0 h samples to the early reference. First threshold crossings were tabulated at 1, 5, and 10 TPM. Cross-dataset similarity used Spearman correlations of log_2_(TPM + 1); principal component analyses used the 2,000 most variable protein-coding genes expressed at ≥ 1 TPM in at least two libraries.

### 2.8. Intronic signal

Public libraries were quantified with Salmon against an index of RefSeq spliced transcripts plus annotated intronic segments masked for exons. Intronic segments were defined between the merged exons of all annotated transcripts of each gene, masked for exons of any gene and retained if ≥ 100 nt; intronic reads were summed per protein-coding gene for genes with ≥ 1 TPM in at least one public library and ≥ 500 nt of total intronic sequence, and expressed as reads per kb of intron per million reads assigned to shared protein-coding exons and introns (intronic RPKM). The 48 h/12 h ratio of mean intronic signal of candidates (10^−4^ RPKM pseudocount) was compared with 20,000 control sets sampled without replacement within 20 bins of exonic read count at 48 h. We additionally compared the fraction of increases among genes with any change, computed a 10,000-sample bootstrap over genes and leave-one-gene-out ratios, and quantified the contribution of the highest-signal genes (seed 7). These procedures assess dependence on gene sampling, not variability among biological samples.

### 2.9. Promoter and binding-site analyses

Promoter analyses were run with MEME Suite 5.5.9 [51] and 296 JASPAR 2026 CORE insect profiles [52]. The representative coding transcript defined the annotated TSS proxy. We extracted 2-kb upstream regions and core regions (−500/+100 bp), respecting strand; mitochondrial genes were excluded, and regions had to retain ≥ 95% of the requested length with ≤ 1% N. For candidate ZGA and transient-increase genes, 5-kb upstream regions and the outermost annotated TSS were also examined. Controls were drawn from stable genes (later sets) or expressed non-changing genes (early sets), used at most once per analysis, with up to three controls per target matched for GC fraction (± 0.03) and length (± 5%) and ranked by expression similarity. Three seeds (7, 17, 42) varied control selection, with seed 7 as the primary run.

SEA [53] tested the full motif collection with an order-2 background; we report within-run q-values and a stricter BH correction across all 14 primary gene-set/region combinations. STREME [54] searched for five motifs of 6–15 bp in the candidate ZGA and transient-increase sets, and held-out E-values were used to judge support; Tomtom similarities were treated as annotations [55]. An independent exact-sequence analysis counted overlapping occurrences on both strands of TAGteam (CAGGTAG/CAGGTAA), GAGAG, (GA)_4_, (CT)_5_, GGGCGG, CACGTG, TGACGTCA, and TATAAA, compared by one-sided Fisher tests with BH correction. FIMO [56] exported candidate sites at P < 10^−4^ as sequence predictions. A synthetic TAGteam implantation served as a technical positive control; a biological positive control applying the same test to ChIP-confirmed Zelda target promoters in *Drosophila* is reported in Figure S3. Promoter sequences, motif results and predicted sites are provided in Data S2.

### 2.10. Metabolite measurements and metabolic RNA modules

UNF eggs and FE embryos at 0–6 h and 6–12 h were collected from the same colony and feeding scheme used for RNA sampling, frozen in liquid nitrogen and stored at −70 °C until analysis. Each replicate consisted of a pool of eggs. Energy stores were quantified as previously described [57,58], following protocols already applied to *R. prolixus* embryos [59]. For glycogen, eggs were homogenized in 200 mM sodium acetate, pH 4.8, and homogenates were centrifuged at 200 × g for 10 min to remove chorion fragments. Supernatants were incubated with 1 U of α-amyloglucosidase (Sigma-Aldrich) for 4 h at 40 °C, and the released glucose was measured by the glucose oxidase method at 510 nm; free glucose, measured in parallel samples without enzyme, was subtracted, and glycogen was calculated from a standard curve processed under the same conditions. For triglycerides and total protein, eggs were homogenized in buffer as previously described [59]. Triglycerides were quantified with a colorimetric enzymatic kit after 15 min at 37 °C, with absorbance read at 500 nm, and total protein was determined colorimetrically, with bovine serum albumin as standard. Values were divided by the number of eggs per pool and expressed as µg per embryo; five to nine pools were analyzed per stage, and stages were compared by one-way ANOVA with Tukey’s test (P < 0.05). Metabolic modules (glycogen, trehalose, glycolysis, lipase, lipogenesis, and oxidative phosphorylation, OXPHOS) were assembled from RefSeq product annotations and restricted to shared genes reaching ≥ 1 TPM in an early group. Module log_2_ ratios (+1 TPM pseudocount) were compared with the complementary set of expressed genes by two-sided Mann–Whitney tests, with BH correction across all module/contrast tests (Table S2).

### 2.11. Quantitative PCR

UNF eggs and FE embryos were collected seven days after female blood feeding (second or third gonotrophic cycles) at 0–6 h or 6–12 h after oviposition. Three independent pools of adult females were used to collect eight samples of ten eggs per condition, which were homogenized in TRIzol and stored at −70 °C. One microgram of DNase-treated RNA was reverse-transcribed with the High Capacity cDNA Reverse Transcription Kit (Thermo Fisher Scientific). Reactions (8 µL) contained 4 µL qPCRBIO SyGreen Mix Separate-ROX (PCR Biosystems), 0.3 µM of each primer and 2.6 µL of cDNA (1:50) and were run on a StepOnePlus system (Thermo Fisher Scientific, MA, USA). Primer efficiencies were derived from calibration curves. Expression was normalized to *EF-1* as the single reference gene (ΔCt = Ct_target_ − Ct_EF-1_; ΔΔCt relative to the UNF mean; relative expression 2^−ΔΔCt^). A post hoc reference-gene stability analysis (BestKeeper, geNorm and NormFinder approaches [60–62], computed directly from the raw Ct values; Figure S4) found that Histone H3, used together with *EF-1* in earlier analyses of this dataset, was at least as stable as *EF-1* across stages once a single outlier sample was excluded (between-stage variance 0.0045 versus 0.157 Ct^2^, respectively). Spearman correlations between RT-qPCR and RNA-seq were essentially unchanged whether normalizing to *EF-1* alone, H3 alone, or their geometric mean, because switching the normalizer shifts every assay’s fold change by approximately the same constant within each contrast (Figure S5); we retained *EF-1*, the reference gene prespecified for this dataset, as the primary normalizer. Because a constant shift can reverse the sign of near-zero fold changes, sign agreement is interpreted only for the larger changes. Valid Ct values were 10–35 for targets and 10–30 for *EF-1*. Conditions were compared with Kruskal–Wallis and exact two-sided Mann–Whitney tests with global BH correction over 61 pairwise tests (21 assays × 3 contrasts, minus two contrasts without valid Ct values). Primer pairs, originally designed on a previous transcript set, were re-mapped to the current transcriptome: 17 of 21 assays matched a single locus, whereas four (RPRC000561, no exact target; RPRC005272 and RPRC011859, multiple loci; RPRC008002, primers identical to RPRC006017) were excluded from comparisons with RNA-seq (Table S3). For comparison, RNA-seq log_2_ ratios were computed as log_2_[(mean TPM_B_ + 1)/(mean TPM_A_ + 1)] from Salmon TPMs summed per assembled StringTie locus, without protein-coding renormalization, because some primer targets correspond to unannotated loci (e.g., XLOC_000260). Because the qPCR and RNA-seq samples are not paired, correlations are reported as exploratory.

### 2.12. Use of Generative AI

Claude (Anthropic; Claude Opus models, 2025–2026 versions) was used to assist in writing and debugging analysis scripts and in language editing of the manuscript. It was not used to generate experimental data. All scripts, outputs and text were reviewed and verified by the authors, who take full responsibility for the content. Analysis code and intermediate outputs are provided in Data S3.

## 3. Results

### 3.1. RNA changes between unfertilized eggs and early embryos are temporally structured and dominated by maternal RNAs

After rRNA depletion, libraries yielded 7.9–20.5 million reads with 95.6–97.9% unique alignment. Replicates were highly concordant where available (UNF, r = 0.996; FE 6–12 h, r = 0.997); the FE 0–6 h stage is represented by a single library (Section 2.2), and the three stages remained globally similar (Spearman ρ ≥ 0.98; Figure S1), consistent with a targeted remodeling of an abundant maternal transcriptome. Because replicate-based differential-expression tests are not applicable to a single library, we ranked abundance changes with GFOLD, which estimates a posterior fold change suited to limited replication [46]. GFOLD ranked 602 genes as changed between UNF and FE 0–6 h (442 increased, 160 decreased) and 524 between 0–6 h and 6–12 h (125 increased, 399 decreased), involving 864 distinct genes (Figure 1A–C). Combining both contrasts yielded 238 early increases, 204 transient increases that peaked at 0–6 h and declined by 6–12 h, 67 late increases, 102 early decreases, 195 late decreases and 58 transient decreases (Figure 1D). Much of the decrease during the second interval therefore reflects the resolution of the early increase rather than a new program. Because the same FE 0–6 h library contributes to both contrasts, these classes are best viewed as candidate trajectories rather than a replicated result; the transient-increase class, in particular, was not recovered when the second 0–6 h library was substituted or combined (Section 2.2).

The early increases predominantly involved RNAs already detectable in unfertilized eggs. Of the 442 genes that increased by 0–6 h, 336 (76%) had RPKM ≥ 1 in UNF, and the median increase was twofold. Prior detection in unfertilized eggs shows that these genes are maternally represented, but it does not exclude a zygotic contribution to their increase; relative abundance can also change through shifts in transcriptome composition or, in poly(A)-selected libraries, through changes in poly(A)-tail length. Across the genome, only ten genes rose from < 1 TPM in UNF to ≥ 5 TPM at 0–6 h, and only three did so by 6–12 h. Orthologs of canonical zygotic regulators were undetectable or near background throughout the first 12 h: *twist*, *Dichaete*, *even-skipped,* and *runt* remained at ≤ 0.04 TPM, and *caudal*, *hairy* and *sloppy-paired* at ≤ 1.3 TPM (see Section 3.5). In contrast, orthologs of MZT regulators were abundantly deposited and stable, including *zelda* (44–56 TPM), *CLAMP* (13– 18 TPM), and *GAF/Trithorax-like* (3–6 TPM), whereas the maternal clearance factors *pumilio* (11, 35 and 12 TPM) and *brain tumor* (46, 82 and 57 TPM) followed the transient-increase pattern (see Section 3.5). The FET-family gene *cabeza*, the single orthogroup reported as activated at ZGA across 61 animal species [28], declined rather than increased over this window (154, 130 and 95 TPM).

The architecture of the early classes pointed in the same direction. Transient-increase genes were exceptionally long (median span 52.8 kb versus 10.2 kb for expressed non-changing genes; P = 3 × 10^−52^; rank-biserial r = 0.65), intron-rich (21.5 versus 7 introns; P = 6 × 10^−47^) and carried long 3′UTRs (1,250 versus 527 nt; P = 1 × 10^−8^), and early-increase genes were also long and intron-rich (28.1 kb, 10 introns; Figure S6). Genes increasing only at 6–12 h showed the opposite profile (6.4 kb, 3 introns, 237-nt 3′UTRs), as did transient decreases (2.1 kb, 2 introns). Because long, highly expressed genes accumulate more reads, they are more readily ranked as changed; this detection bias was not modeled and may contribute to the architectural contrast. Taken together, abundance changes during the first 12 h predominantly involve maternally detectable transcripts, with very limited evidence for new sharp-onset expression.

### 3.2. Transient increase of chromatin and developmental regulators in the FE 0–6 h library

After correction over the complete universe of eligible GO terms, genes increasing between UNF and 0–6 h (early up) and the transient-increase class were enriched for chromatin remodeling, chromatin binding, negative regulation of transcription by RNA polymerase II, and morphogenesis-related terms (FDR ≤ 10^−4^; Figure 2). The same chromatin and transcriptional-repression terms recurred among genes decreasing between 0–6 h and 6– 12 h (late down), consistent with a regulatory module that rises after oviposition and declines within 12 h; because these sets overlap by construction, this recurrence is not an independent replication. Genes increasing between 0–6 h and 6–12 h (late up) were associated with cytoplasmic translation and redox-driven transmembrane transport, whereas genes decreasing between UNF and 0–6 h showed no significant enrichment (Figure 2). Developmental labels such as “brain” or “appendage” reflect annotation transferred from *Drosophila* and should not be read as activation of the corresponding structures.

**Figure 2.**
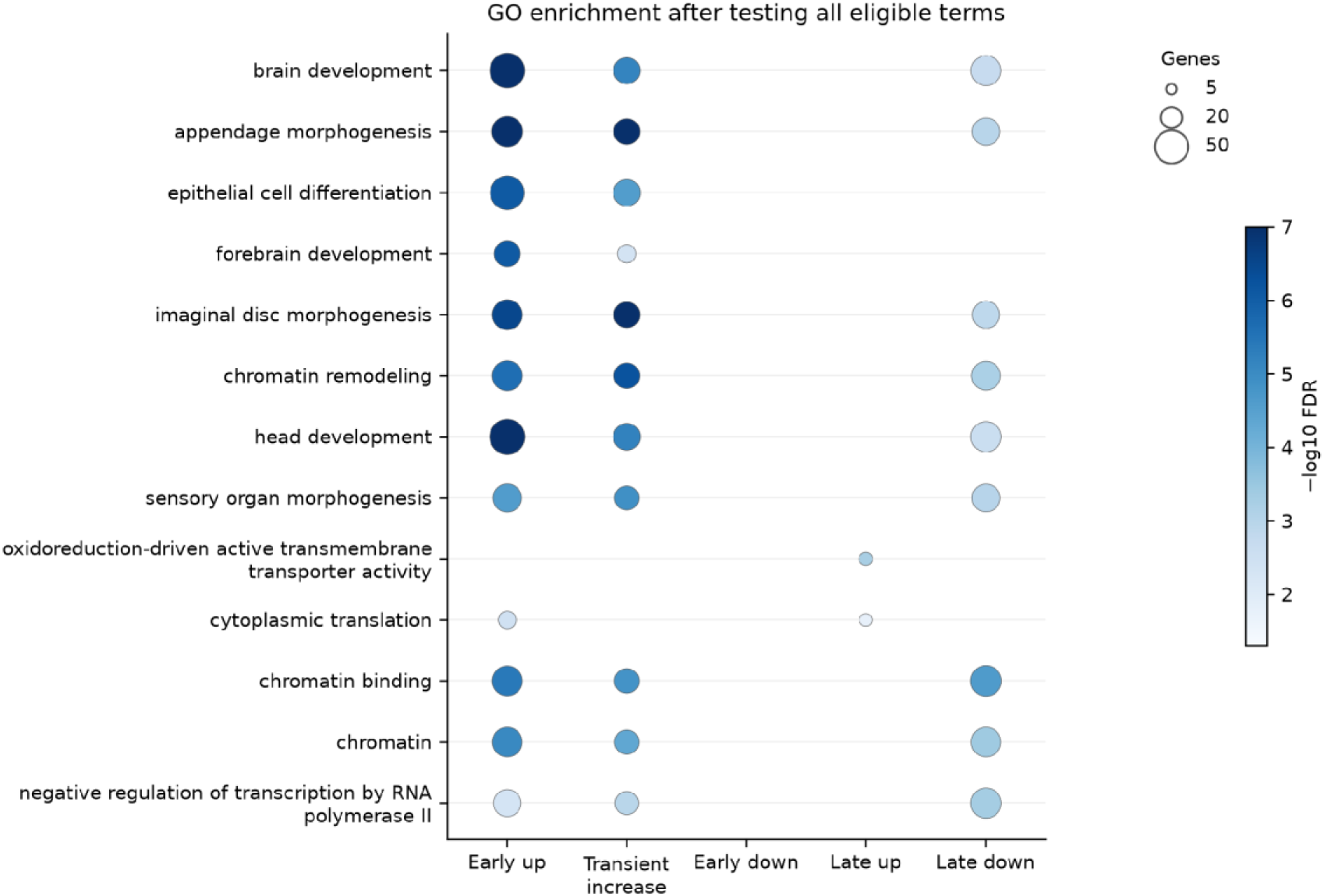
Functional associations of early response sets. Hypergeometric enrichment against expressed, GO-annotated genes, with Benjamini–Hochberg correction over all eligible terms within each set; up to four nonredundant terms with at least five contributing genes per set are shown, and dots indicate FDR < 0.05. Dot size, number of contributing genes; color, −log_10_ FDR. Early up, late up and late down are contrast-level sets (all genes with a positive or negative GFOLD score in the corresponding contrast); early up and late down overlap the transient-increase class, so columns are not independent. Labels reflect annotations transferred from *Drosophila*.

### 3.3. RT-qPCR partially supports the early RNA-seq trajectories

We assayed 21 genes by RT-qPCR in independent collections of eight samples per stage (Figure 3). Seventeen assays mapped uniquely to the current transcriptome and were compared with RNA-seq. Sign agreement was best for the first contrast, UNF to 0–6 h (Spearman ρ = 0.55, P = 0.021; 11 of 17 changes in the same direction; Figure 3A), and the decrease of RPRC010204 was significant by RT-qPCR (−2.3 log_2_; q = 0.010) and of similar magnitude in RNA-seq (−1.7). Ranks were also correlated for 0–6 h to 6–12 h (ρ = 0.55, P = 0.027; Figure 3B), but only 7 of 16 changes agreed in sign, and the correlation was weaker between the non-adjacent stages (ρ = 0.30, P = 0.26; 10 of 16 in the same direction; Figure 3C). The transient behavior of *pumilio* (RPRC005018) was reproduced in direction, with a strong decrease between 0–6 h and 6–12 h by RT-qPCR (q = 0.032), although the fold changes of *pumilio* and *Notch* (RPRC008058) were larger by RT-qPCR, partly because several 6–12 h samples had high Ct values, and *cv-2* (RPRC008621) changed in opposite directions in this contrast (decrease by RT-qPCR, increase by RNA-seq); the two methods are therefore compared by direction rather than magnitude. Most other RT-qPCR differences had wide confidence intervals and did not pass correction. These results support the direction of the larger changes after oviposition and thus provide partial support, but they do not validate the transient trajectories or individual genes, particularly for the second interval, which relies on a single FE 0–6 h library.

**Figure 3.**
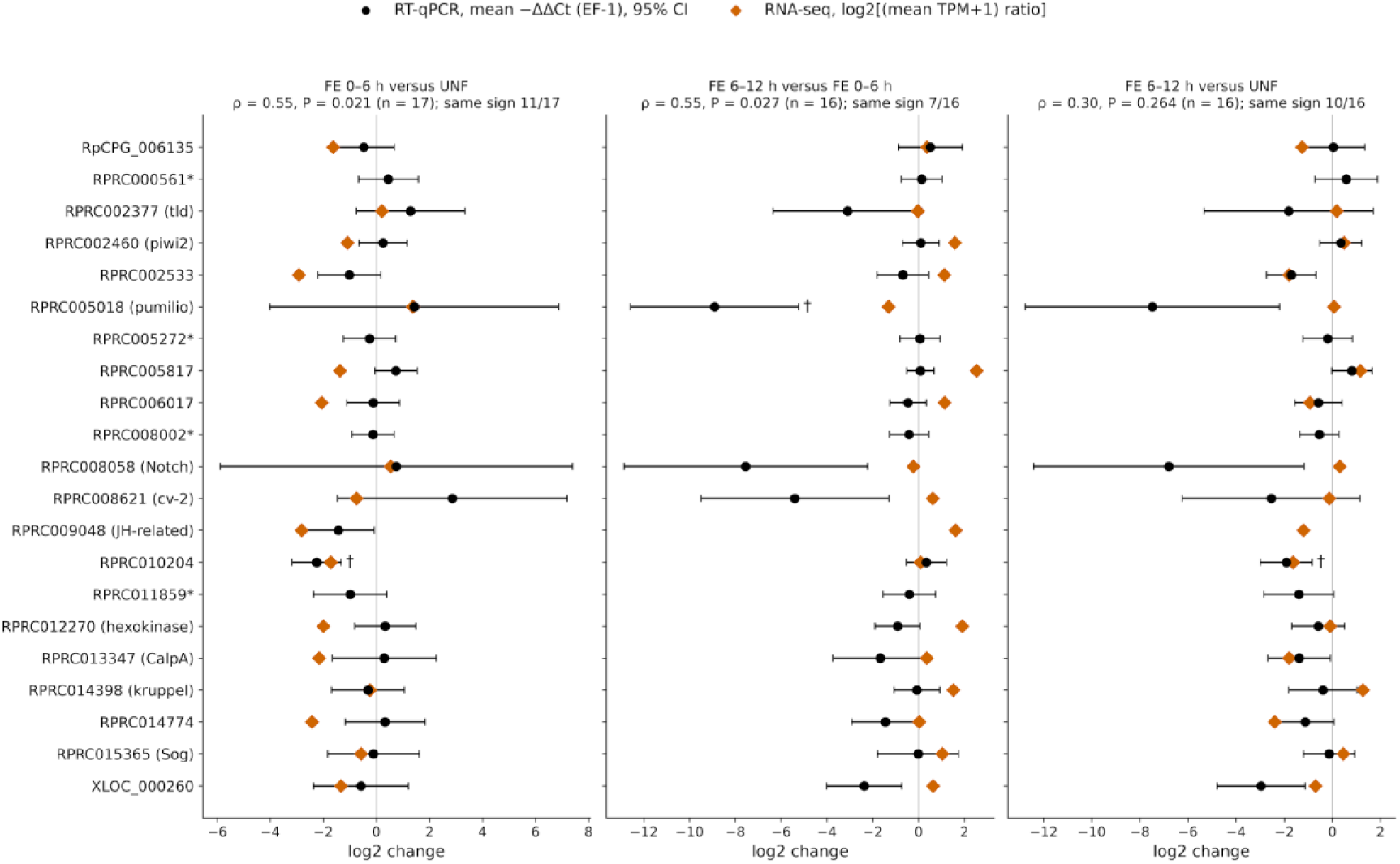
RT-qPCR of 21 assays compared with RNA-seq. (A) FE 0–6 h versus UNF; (B) FE 6–12 h versus FE 0–6 h; (C) FE 6–12 h versus UNF. Black circles, mean −ΔΔCt with *EF-1* as reference gene (log_2_ scale), with approximate 95% confidence intervals of the difference between groups (up to eight samples of ten eggs per stage); † global BH q < 0.05 (Mann–Whitney). Orange diamonds, RNA-seq log_2_[(mean TPM + 1) ratio] from two libraries per group (one for 0–6 h). Asterisks after identifiers mark four assays without a unique target in the current transcriptome, excluded from correlations. Spearman ρ and sign agreement are computed over comparable assays only and are exploratory, because qPCR and RNA-seq samples are not paired. Large negative values for *pumilio*, *Notch* and *cv-2* in (B, C) reflect high Ct values in several 6–12 h samples.

### 3.4. Energy stores are remodeled while enzyme transcripts remain largely unchanged

Early embryos must mobilize maternal reserves before zygotic control is established, and egg activation in Drosophila remodels metabolic proteins largely post-transcriptionally [14]. To ask whether the RNA remodeling that follows oviposition is accompanied by a metabolic transition, we therefore measured total protein, triglycerides, and glycogen per embryo (Figure 4A–C). Total protein did not change significantly among stages, whereas triglycerides increased from approximately 13.9 to 16.9 µg per embryo by 6–12 h (∼21%) and glycogen decreased from approximately 7.9 µg per embryo in UNF eggs to 7.6 µg at 0– 6 h and 6.8 µg at 6–12 h, a reduction of roughly 14% that was significant relative to both earlier stages. Stored carbohydrate therefore declines while neutral lipid accumulates within the first 12 h, before blastoderm formation [3]. These are measurements of stocks rather than fluxes, and constant total protein does not exclude simultaneous synthesis and degradation.

**Figure 4.**
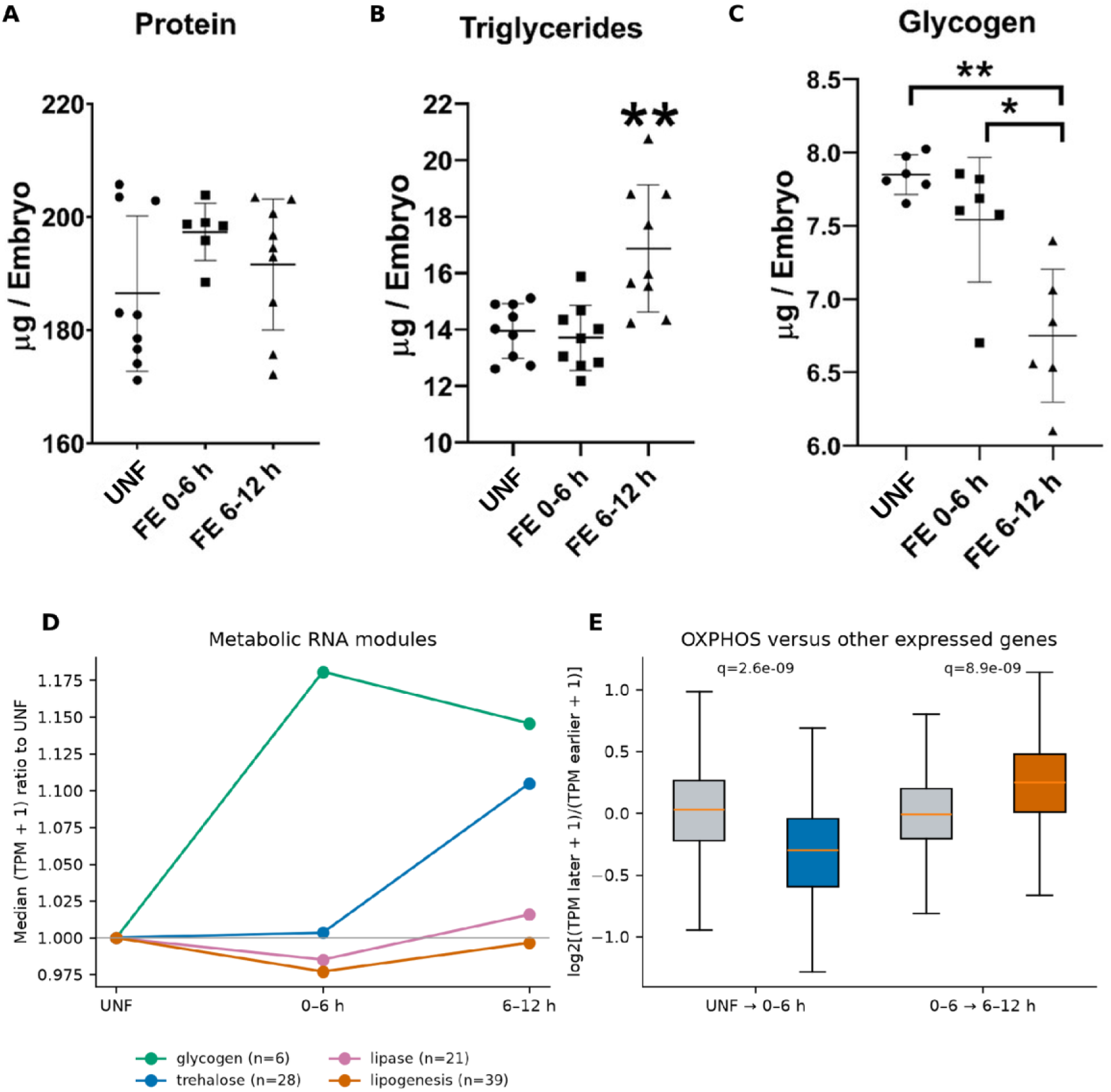
Energy stores are remodeled while enzyme transcripts remain largely unchanged. (A–C) Total protein, triglycerides and glycogen per embryo in unfertilized eggs (UNF) and fertilized embryos collected 0–6 h and 6–12 h after oviposition. Each symbol is one pool of eggs; bars show mean ± SD; one-way ANOVA with Tukey’s test (*P < 0.05, **P < 0.01); in (B), ** marks FE 6–12 h versus each earlier stage, and in (C), brackets indicate the compared pairs; n = 5–9 pools per stage. (D) Median (TPM + 1) ratio to UNF of four expressed metabolic modules (glycogen, trehalose, lipase and lipogenesis; gene numbers in legend); the glycolysis module (n = 12) is reported in Table S2 and not plotted; none of these five modules differed from the complementary expressed genes (q ≥ 0.29). (E) log_2_ ratios of 83 oxidative-phosphorylation genes (colored) versus all other expressed genes (gray) for each transition; boxes show median and interquartile range, whiskers 1.5 × IQR, outliers omitted; two-sided Mann–Whitney tests, BH-corrected across all module/contrast tests. Panels A–C are stock measurements, not metabolic fluxes.

Transcripts of the corresponding metabolic modules showed no coordinated change (Figure 4D). Relative to the complementary set of expressed genes, glycogen (n = 6), trehalose (n = 28), glycolysis (n = 12), lipase (n = 21) and lipogenesis (n = 39) modules did not differ in either contrast (all q ≥ 0.29; Table S2). Among individual enzymes, glycogen phosphorylase, glycogen synthase, trehalose-6-phosphate synthase, and trehalase changed by less than 20%, and only glycogenin was ranked as increased within the transient class. The single module with a clear RNA-level signature was OXPHOS: its 83 expressed genes decreased as a block between UNF and 0–6 h (median log_2_ ratio −0.30; q = 2.6 × 10^−9^) and recovered between 0–6 h and 6–12 h (+0.25; q = 8.9 × 10^−9^; Figure 4E). Because the 0–6 h stage is represented by one library, these q-values describe the shift of the 83-gene distribution relative to other genes, not reproducibility across embryos. Thus, the reciprocal changes in glycogen and triglycerides are not mirrored by the transcripts of the enzymes that would execute them, which is consistent with regulation at the level of translation, protein activity, or other post-transcriptional mechanisms; direct measurements of enzyme activity and flux will be required to identify the mechanism.

### 3.5. A larger set of developmental regulators increases in abundance between 12 and 48 h

To place the embryonic expression program in time, we integrated our samples with an independent series sampled at 12, 24, and 48 h after oviposition [35]. Our transcriptomes were most similar to the 12 h embryos (Spearman ρ = 0.79–0.80) and progressively less similar to 24 h (0.76–0.77) and 48 h (0.75–0.76) embryos (Figure 5A), consistent with our 0–12 h samples preceding those stages; PC1 separated the two datasets, which differ in library preparation and batch as well as in sampling (Figure S1). Using the same annotation and a common normalization, we identified 350 candidate zygotic-expression genes: 125 with sharp onset (< 1 TPM before and at 12 h, ≥ 10 TPM at 48 h) and 225 with a gradual increase. By comparison, ten genes crossed from < 1 to ≥ 5 TPM by 0–6 h and three by 6–12 h; because thresholds, intervals, and datasets differ, these numbers are not direct measures of the size of two comparable waves. Developmental regulators absent or low in our 0–12 h samples (≤ 1.3 TPM, except *odd-skipped* at 2.1–2.7 TPM) rose steadily in this window, including *twist* (1.7, 17, and 100 TPM at 12, 24, and 48 h), *Dichaete* (1.5, 16, and 68 TPM), a *hairy*-family gene (1.1, 14 and 101 TPM), *sloppy-paired* (6.3, 21, and 79 TPM), *odd-skipped* (1.7, 7.9 and 46 TPM) and *caudal* (0.6, 7.5, and 19 TPM), whereas *even-skipped*, represented by a single ortholog (LOC141453725), received no more than three reads in any library, including the 48 h sample (Figure 5C). *cabeza* dropped at 24 h and rose to 206 TPM at 48 h, compatible with a zygotic contribution superimposed on an abundant maternal pool. Early classes, by contrast, remained near baseline or declined over 12–48 h (Figure 5D).

**Figure 5.**
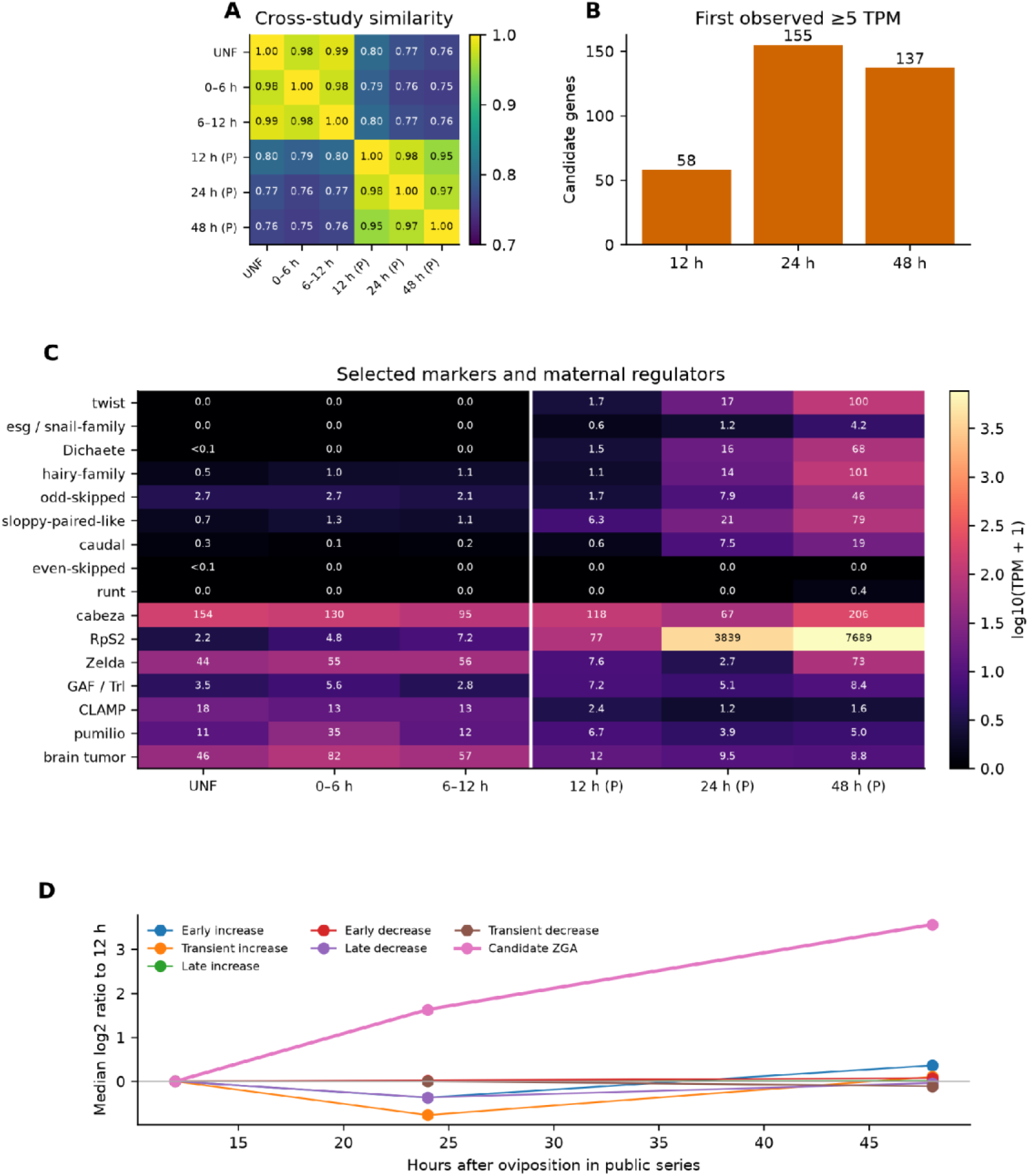
Developmental regulators increase in abundance between 12 and 48 h in an independent series. (A) Spearman correlations of log_2_(TPM + 1) between group profiles of this study (6-h collection windows) and public stages sampled at single time points (P; data from [35]). (B) First observed crossing of 5 TPM among the 350 candidates; this threshold does not define transcriptional onset. (C) Expression (TPM; color, log_10_[TPM + 1]) of zygotic markers, maternal regulators, *cabeza* and *RpS2*; family labels reflect annotation. (D) Median log_2_[(TPM_stage_ + 1)/(TPM_12h_ + 1)] of early classes and candidate ZGA genes across the public series. Expression is renormalized over 12,241 shared protein-coding genes.

The timing of this program is best described as a window rather than a point. Taking 5 TPM as the detection threshold, 58, 155, and 137 candidates first crossed it at 12, 24, and 48 h, respectively; with 10 TPM the distribution shifted to 37, 91, and 222 (Figure 5B). The median increase was comparable in the two intervals (Figure 5D), and because candidates are selected on their 48 h expression, the set favors genes still rising at that stage. The definition is also sensitive to the early reference (Figure S7). Requiring the thresholds in each library of this study retained 340 of 350 genes, whereas using 24 h as the endpoint yielded 95 genes (76 shared). Adding the public UNF library reduced the set to 248 genes, and adding both the public UNF and 0 h libraries reduced it to 132; we therefore regard these 132 genes as a conservative core and the 350 as the primary, reference-dependent set. The public UNF sample, which had the highest ribosomal fraction and the lowest mapping rate of the series, contained transcripts of *twist* (38 TPM), *sloppy-paired* (47 TPM), and *Dichaete* (11 TPM) that were absent or low (≤ 1.4 TPM) both in our two UNF libraries and in the public 0 h embryos (1.0, 1.4, and 0.1 TPM), so we did not use it to define the primary set; this discordance could reflect sample quality, sample identity, or genuine maternal expression, and it echoes the widespread maternal expression of developmental genes reported for this species [35]. Ribosomal-protein transcripts illustrate the limits of cross-series comparison: *RpS2* rose from 77 to 3,839 and 7,689 TPM between 12, 24, and 48 h, but was also high in public UNF and 0 h samples (945 and 7,312 TPM) and low in ours (2–7 TPM), so we do not use it as a marker of ZGA; such discrepancies show that differences between datasets can affect some gene classes systematically, and our interpretation therefore rests primarily on changes within the public 12–48 h series. Overall, the series supports a later rise of embryonic developmental regulators beginning around blastoderm formation and continuing through gastrulation and early segmentation [3], while the absolute onset of transcription remains unresolved.

### 3.6. Candidate zygotic genes only partly share the canonical architecture

Relative to expressed maternal genes, the 350 candidates defined in the public 12–48 h series carried shorter 3′UTRs (median 284 versus 443 nt; q = 4 × 10^−9^), had a modest reduction in intron number in the representative transcript (6 versus 7; q = 0.02; identical medians of 7 using the maximum across isoforms) and were, if anything, longer (12.1 versus 9.7 kb; q = 5 × 10^−4^; Figure S6). The sharp-onset subset showed a similar, modest reduction in intron number (6 versus 7; q = 0.007) and no significant difference in span. The short, intron-poor profile reported across animals [26,28] is therefore recovered only partially: candidates have shorter 3′UTRs and modestly fewer introns but are not shorter genes, whereas the transient class, which depends on a single library, is its mirror image.

### 3.7. Intronic reads are consistent with, but do not demonstrate, later transcription

Intronic coverage in the public libraries was sparse. Of the 350 candidates, 326 had sufficient intronic length for analysis. Their mean intronic RPKM rose from 0.0064 at 12 h to 0.013 at 24 h and 0.029 at 48 h, whereas stable genes remained flat (0.018, 0.020 and 0.017; n = 2,374) and maternal-decline genes decreased after 24 h (0.072, 0.084 and 0.043; n = 655) (Figure S8A). The pooled 4.4-fold gain was not robust: it did not exceed expression-matched control sets (empirical P = 0.057), its gene-bootstrap 95% interval spanned 1.2–38, leave-one-out ratios ranged from 2.8 to 18.2, five genes contributed 77% of the 48 h signal, and 244 of 326 candidates had no intronic reads at 48 h (Figure S8B,D). What passed these controls was the direction of change: among candidates whose intronic signal changed, 79 increased and 6 decreased (92.9%), versus a median of 83.9% in matched controls (empirical P = 0.003; Figure S8C). Because candidates were selected for increasing exonic signal in the same libraries, this directional bias may partly reflect co-variation of intronic and exonic reads rather than independent evidence of transcription. These data are consistent with an increased transcriptional contribution in part of the candidate set, but they neither establish de novo synthesis for most candidates nor exclude transcription before 12 h.

### 3.8. No reproducible Zelda/TAGteam enrichment at candidate promoters

We next asked whether elements that coordinate the *Drosophila* MZT mark promoters of *R. prolixus* early or later genes. The primary 2-kb analysis retained all 350 later candidates and 1,050 unique matched controls (core: 349 and 1,029), with GC balance close across comparisons (absolute standardized mean difference < 0.06). In the primary seed, no gene set showed enrichment of the Zelda/vfl profile in any region (all within-run q ≥ 0.87; for later candidates, q = 1.0 in 2-kb and 0.98 in core regions; Figure 6A,B), including 5-kb upstream regions and the outermost annotated TSS. The test was technically able to detect the motif: a synthetic TAGteam implantation was readily detected (q = 1.5 × 10^−44^), and the same exact-sequence test recovered strong TAGteam enrichment at ChIP-confirmed Zelda target promoters in *Drosophila* (Figure S3). Exact both-strand TAGteam counts were similar in candidate and control core promoters (Figure 6C).

**Figure 6.**
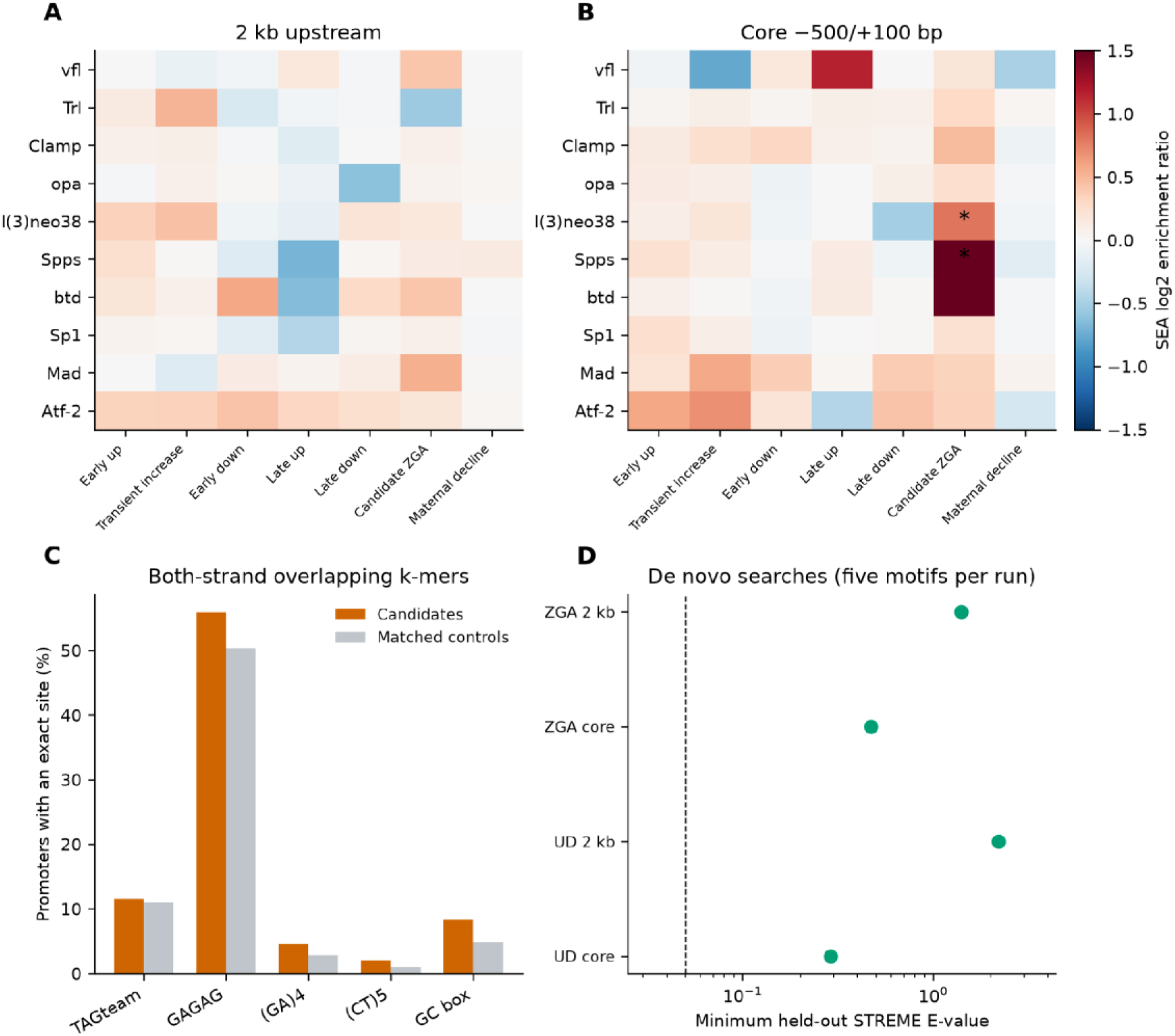
Promoter motif analysis with locally extracted sequences and matched controls. (A, B) SEA log_2_ enrichment ratios of selected JASPAR 2026 insect profiles in 2-kb upstream (A) and core −500/+100 bp (B) regions of early classes and of later candidate ZGA and maternal-decline genes (primary seed 7). Asterisks indicate within-run q < 0.05; none survives correction across all 14 primary comparisons. Colors saturate at ±1.5. (C) Percentage of core promoters of later candidates and matched stable controls containing exact both-strand motifs; no test passes BH correction. (D) Minimum held-out STREME E-value among five motifs per run; dashed line, E = 0.05. UD, transient increase. Motif predictions do not establish factor binding or dispensability.

The only within-run signals were in core promoters of later candidates, for the CT-rich l(3)neo38 profile (1.74-fold; q = 0.009) and the GC-box Spps profile (3.06-fold; q = 0.020). Neither passed correction across all primary set/region tests (q = 0.13 and 0.29), and both depended on control selection: l(3)neo38 passed the within-run threshold in one of three seeds, Spps in two and CLAMP in one. Exact k-mer tests, including GAGAG, (GA)_4_, (CT)_5_ and GC boxes, yielded no q < 0.05 in the primary seed (Figure 6C), and *de novo* searches did not recover supported motifs (minimum held-out STREME E = 0.29; Figure 6D). FIMO provides 2,331 predicted sites with coordinates for follow-up (Data S2). Thus, we detected no TAGteam enrichment in the proximal promoter regions of either early classes or later candidates, and the weak GA/CT- and GC-rich associations of later candidates are method- and control-dependent.

## 4. Discussion

### 4.1. Remodeling of maternal RNA and energy stores dominates the first 12 h

Our data resolve the early history of *R. prolixus* into two phases that differ in the nature of the underlying changes. During the first 12 h after oviposition, abundance changes predominantly involve maternally present transcripts: they include a transient increase of chromatin and developmental regulators in the single retained 0–6 h library, a reversible decrease of OXPHOS transcripts and a reciprocal change in glycogen and triglyceride stocks, while canonical zygotic regulators remain at or near background. Between 12 and 48 h, a larger set of developmental regulators increases in abundance in an independent series, a window that spans blastoderm formation, gastrulation, and the onset of segmentation [3]. This separation also holds in developmental terms: in *Drosophila*, maternal clearance and the minor and major waves of ZGA are completed by cellularization, within 2–3 h, whereas in this species comparable developmental regulators rise only from blastoderm formation onward [9,17,18]. A later embryonic program is consistent with the scaling of ZGA timing by the nuclear-to-cytoplasmic ratio proposed across animals [28]: the large, yolk-rich egg of *R. prolixus* would require more nuclear divisions before the threshold is reached. Because we did not measure nuclear number, interphase duration, or cytoplasmic volume, this hypothesis remains to be tested directly, ideally by comparing equivalent developmental stages rather than absolute times. We emphasize that steady-state RNA-seq cannot exclude a minor wave of zygotic transcription during the first 12 h, particularly for genes that are also maternally supplied or expressed in few nuclei; what the data exclude is a widespread sharp-onset program of the kind observed later. Localized expression of *mille-pattes* at about 10 h and of gap genes at blastoderm stages [4,39] is compatible with this caveat, as such patterns may reflect either localized maternal transcripts, as described for *giant* [38], or transcription restricted to few nuclei; probes for nascent transcripts will be needed to distinguish these alternatives.

### 4.2. Post-transcriptional regulation as a candidate basis for the early phase

In the single FE 0–6 h library, the genes that increase during the first 6 h are long, intron-rich and carry long 3′UTRs, the opposite of the features that characterize early zygotic transcripts [26,27]. Gene length alone does not preclude transcription within a 6-h window, because Pol II elongation rates of 2.4–3.0 kb/min in *Drosophila* embryos would traverse a 50-kb gene in less than 20 min [63]; the relevant constraints are the duration of uninterrupted interphases, initiation, and processing, none of which we measured. The architectural bias is therefore descriptive, but combined with the prior presence of these RNAs in unfertilized eggs, it makes post-transcriptional mechanisms a parsimonious explanation, although a zygotic contribution to genes that are also maternally supplied cannot be excluded. Long 3′UTRs provide platforms for RNA-binding proteins that control stability, translation, and polyadenylation, and in *Drosophila* egg activation reshape poly(A)-tail length and translation of thousands of maternal mRNAs without new transcription [14,15]. If our libraries were poly(A)-selected, changes in poly(A) length would alter apparent abundance without changes in molecule number, an alternative that can be tested with random-primed or poly(A)-length assays. Increased stability alone can preserve maternal molecules but cannot create new ones; apparent increases without transcription therefore require either preferential decay of other transcripts, which raises relative abundance in a compositional measure such as TPM, or more efficient capture of existing molecules, for instance through poly(A)-tail elongation. The transient increase of *pumilio* and *brain tumor*, maternal clearance factors in *Drosophila* [12], supported for *pumilio* by RT-qPCR, nominates candidate regulators of this phase. Because the transient classes depend on a single 0–6 h library and RT-qPCR agreement was weaker for the second interval, additional biological replicates of this stage are the priority for confirming their dynamics.

The distinction between egg activation, fertilization and maternal mating status also matters. Our comparison is between eggs laid by virgin and mated females, and in *Drosophila* activation occurs without sperm [16]. Unfertilized eggs are therefore a reference for maternal content rather than an unactivated state, and time-matched series of unfertilized eggs will be needed to separate fertilization-dependent changes from those driven by oviposition or aging. Earlier comparisons between fertilized and unfertilized eggs detected expression differences already at 0–6 h [3], which raised the possibility of a very early onset of zygotic transcription [4]; our genome-wide data suggest that such early differences mostly involve maternally supplied transcripts.

### 4.3. A metabolic transition that is not mirrored by enzyme transcripts

The metabolic data provide an independent line of evidence that the early embryo is physiologically active before its developmental regulators are expressed. Glycogen declines and triglycerides increase within 12 h, yet the transcripts encoding the enzymes of carbohydrate and lipid turnover do not change in a coordinated way. In *Drosophila*, egg activation reorganizes the proteome and phosphoproteome, including metabolic and RNA-binding proteins, largely through post-translational routes before the zygotic genome contributes [7,14]. Our observations extend this logic to a hemipteran with much slower developmental timing: even across an interval in which a fly would have completed ZGA and gastrulation, the metabolic transition is not accompanied by transcriptional changes in the relevant enzymes, consistent with regulation by maternally supplied proteins. This interpretation remains to be tested, because stock measurements cannot establish conversion of glycogen into lipid and constant total protein does not exclude turnover. The coordinated dip and recovery of OXPHOS transcripts suggests that respiratory capacity is the part of metabolism touched by early RNA-level regulation; whether it reflects regulated decay of maternal transcripts encoding respiratory-chain components, dilution or mitochondrial selection could be addressed with respiration measurements and enzyme activity assays.

### 4.4. The rise of developmental regulators brackets, but does not date, the onset of ZGA

The increase of *twist*, *Dichaete*, *hairy*, *sloppy-paired,* and *caudal* between 12 and 48 h, genes absent or low (≤ 1.3 TPM) in our unfertilized eggs and early embryos and low in the public 0 h sample, is compatible with a substantial embryonic contribution that begins around blastoderm formation. This timing agrees with targeted comparisons with time-matched unfertilized eggs, in which *Toll*, *dorsal*, *cactus,* and *short gastrulation* transcripts become zygotic by 18–24 h [3], and with the tenfold zygotic increase of *mille-pattes* by 36–48 h [39]. Three features of the analysis prevent a more precise date. First, the sharp-onset definition excludes genes already expressed at 12 h, and selection on 48 h expression favors late or persistent genes. Second, first-crossing distributions depend strongly on the threshold. Third, the public unfertilized sample contains developmental transcripts absent from all other early libraries; this may reflect the lower quality of that library, sample identity or genuine maternal expression, and it reinforces the earlier observation that many developmental genes are maternally represented in *R. prolixus* [35]. Sparse intronic coverage offers directional but not quantitative support for new synthesis. Metabolic labeling of nascent RNA, transcriptional inhibition or single-embryo time series between 6 and 24 h, together with genome-wide comparisons with time-matched unfertilized eggs such as those performed for individual genes by <u>Berni et al.</u> [3], will be needed to define the minor and major waves in this species. The absence of *even-skipped* transcripts through 48 h, when *odd-skipped*, *sloppy-paired,* and *hairy* are readily detected, contrasts with its blastoderm and growth-zone expression in the hemipteran *Oncopeltus fasciatus* [64] and may reflect expression in few growth-zone cells diluted in whole-egg samples, a later onset or a reduced role in early segmentation; *in situ* analysis will be needed to distinguish these possibilities.

### 4.5. Zygotic candidates only partly follow the canonical architecture

Across animals, zygotic genes are shorter, intron-poor and younger than maternal genes [26,28]. The *R. prolixus* candidates share only shorter 3′UTRs, with a modest reduction in intron number and longer genomic spans. One interpretation is that the constraint imposed by short nuclear cycles is relaxed when the genome is first activated during a slow blastoderm stage, so that architectural selection would be a consequence of developmental tempo, a prediction testable in other slow-developing insects. An alternative is that a set defined by increases between 12 and 48 h contains genes activated after the first transcriptional wave and is not equivalent to the earliest nascent genes of rapidly dividing embryos. Short 3′UTRs, which govern post-transcriptional control rather than transcription time, may reflect a distinct pressure on genes that must be expressed promptly.

### 4.6. A promoter landscape without the canonical Zelda signature

In *Drosophila*, Zelda-bound TAGteam elements are the dominant signature of early zygotic promoters and enhancers [19,20,22]. In *R. prolixus*, *zelda* transcripts are abundantly deposited, yet TAGteam motifs are not enriched at promoters of either early or later genes, under multiple region definitions, controls, and seeds. This negative result is bounded: Zelda may act at distal enhancers, divergent sites, or a subset of targets; annotated transcripts are imperfect TSS proxies, and JASPAR insect profiles derive mostly from *Drosophila*. As a positive control, the identical pipeline applied to ChIP-confirmed Zelda target promoters in *Drosophila* [20] strongly recovers TAGteam enrichment (Figure S3), showing that the test detects the signature in a system where it is known to be present. In *R. prolixus*, parental RNAi against *zelda* causes severe gastrulation defects or embryos lacking posterior segments [30], and Zelda participates in the MZT of *Tribolium* and *Blattella* [30,31], so our data do not argue that it is dispensable, but they indicate that its canonical promoter signature is not detectably enriched in proximal promoters of the *R. prolixus* genes studied here. The weak CT-rich and GC-box associations of later candidates are reminiscent of GA-binding factors that open chromatin during *Drosophila* ZGA [24,25], but their sensitivity to controls and their absence in exact k-mer tests provide no evidence for a discrete replacement mechanism. Chromatin-accessibility profiling across these stages, together with perturbation of *zelda*, *GAF* and *CLAMP*, will be required to identify the regulators of the embryonic program.

### 4.7. Limitations

The 0–6 h stage is represented by a single library, because a second library from the same collection was discordant (Table S1), and GFOLD does not replace a replicated design; RT-qPCR supports the direction of the larger early changes but not every trajectory. The inference of later expression relies on an independent dataset generated under different conditions and without replication, and residual technical differences cannot be excluded despite common rRNA depletion and renormalization. Promoter analyses were restricted to annotated TSS-proximal regions. Architectural contrasts and GO enrichments may be inflated by the greater detectability of long, highly expressed genes, which we did not model. Metabolite measurements are stocks per embryo, not fluxes. Finally, bulk RNA-seq cannot resolve spatially restricted maternal determinants or early zygotic expression in few nuclei.

## 5. Conclusions

In conclusion, *R. prolixus* shows an early phase dominated by abundance changes of maternally supplied RNAs and remodeling of energy stores, followed by an increase in the abundance of developmental-regulator transcripts from around blastoderm formation onward, and we detected no enrichment of the Zelda/TAGteam promoter signature that characterizes the *Drosophila* MZT. These findings extend the comparative framework of insect embryogenesis to Hemiptera and provide gene sets, predicted regulatory sites and testable hypotheses on the evolutionary flexibility of MZT timing and regulatory logic.

## Supplementary Materials

The following supporting information is provided as separate files: Table S1: RNA-seq libraries generated in this study; Figure S1: Library-level principal component analysis; Figure S2: Positive control for the gene-architecture test in *Drosophila*; Figure S3: Positive control for the TAGteam k-mer test in *Drosophila*; Figure S4: Reference-gene stability for RT-qPCR normalization; Figure S5: Sensitivity of the RT-qPCR–RNA-seq comparison to the reference gene; Figure S6: Annotated architecture of gene classes; Figure S7: Sensitivity of later expression candidates to operational definitions; Figure S8: Intronic signal and its sensitivity to gene sampling; Table S2: Metabolic RNA modules; Table S3: RT-qPCR primers, Ct values and statistics; Data S1: Expression matrices, gene classes and gene sets; Data S2: Promoter sequences and motif results; Data S3: Analysis code and outputs.

## Author Contributions

Conceptualization, H.A. and R.N.-d.-F.; methodology, M.B., V.C. and R.N.-d.-F.; software, V.C., T.F.B. and A.P.; formal analysis, V.C., T.F.B., A.P., S.S.C., I.R. and C.L.; investigation, M.B., S.S.C., I.R. and C.L.; resources, H.A. and C.L.; data curation, V.C.; writing—original draft preparation, A.P. and R.N.-d.-F.; writing—review and editing, M.B., V.C., T.F.B., S.S.C., A.P., H.A., I.R., C.L. and R.N.-d.-F.; visualization, V.C.; supervision, H.A. and R.N.-d.-F.; project administration, R.N.-d.-F.; funding acquisition, H.A. and R.N.-d.-F. All authors have read and agreed to the submitted version of the manuscript.

## Institutional Review Board Statement

The animal study protocol was approved by the Committee for Evaluation of Animal Use for Research of the Federal University of Rio de Janeiro (CEUA-UFRJ; protocol #01200.001568/2013-87, order number 155/13). Rabbits were used only as a blood source for colony maintenance.

## Informed Consent Statement

Not applicable.

## Data Availability Statement

RNA-seq reads generated in this study will be deposited in the NCBI Sequence Read Archive upon publication. Gene sets, normalized expression matrices, promoter sequences, motif results, predicted binding-site coordinates, RT-qPCR Ct values and analysis scripts are provided in the Supplementary Materials (Tables S2 and S3; Data S1–S3).

## Supporting information

Table S2 - Metabolic RNA modules

Table S3 - RT-qPCR primers and results

Data S1 - Expression matrices and gene sets

Data S2 - Promoter sequences and motif results

Data S3 - Analysis code and outputs

## Acknowledgments

We thank the Integrated Unit of Microscopy and the Integrated Genomics Facility of the Institute of Biodiversity and Sustainability (NUPEM/UFRJ) for access and support. During the preparation of this manuscript, the authors used Claude (Anthropic; Claude Opus models, 2025–2026 versions) for the purposes of assisting with analysis scripts and language editing. The authors have reviewed and edited the output and take full responsibility for the content of this publication.

