## Supplementary Materials - Table S1 and Figures S1-S8 for "Maternal RNA dynamics and energy-store changes during early embryogenesis in the kissing bug *Rhodnius prolixus*"

Berni, M.; Coelho, V.; et al. Maternal RNA dynamics and energy-store changes during early embryogenesis in *Rhodnius prolixus*. Reference numbers refer to the reference list of the main article; the cited references are listed at the end of this file.

**Table S1.** RNA-seq libraries generated in this study. All six libraries were sequenced in the same Illumina HiSeq 2500 run (flow cell H7GH2ADXY, lane 1) as unstranded single-end 101-bp reads. Read numbers and mapping rates are from the initial quality-control mapping to RproC3 with STAR (before computational rRNA depletion). The qPCR correlation is the Pearson coefficient between RT-qPCR (median across the 0–6 h samples) and RNA-seq $\log_2$ TPM for the same 19 assays, excluding RPRC000561 and XLOC_000260.

| Library | Stage | Index | Raw reads (M) | Uniquely mapped (%) | Total mapped (%) | Correlation with RT-qPCR | Status |
|---|---|---|---|---|---|---|---|
| onf5 | UNF 0–6 h | CAGATC | 23.9 | 82.5 | 97.5 | – | Retained |
| onf6 | UNF 0–6 h | TGACCA | 26.1 | 54.4 | 98.8 | – | Retained |
| E9 | FE 0–6 h | CGATGT | 16.4 | 47.5 | 99.0 | $r = 0.77$ | Retained |
| 0_a_6h_D | FE 0–6 h | CCGTCC | 14.4 | 45.8 | 97.8 | $r = 0.63$ | Excluded (lower RT-qPCR agreement) |
| D | FE 6–12 h | GTCCGC | 34.8 | 61.0 | 97.8 | – | Retained |
| E | FE 6–12 h | GTGAAA | 17.4 | 65.0 | 97.1 | – | Retained |

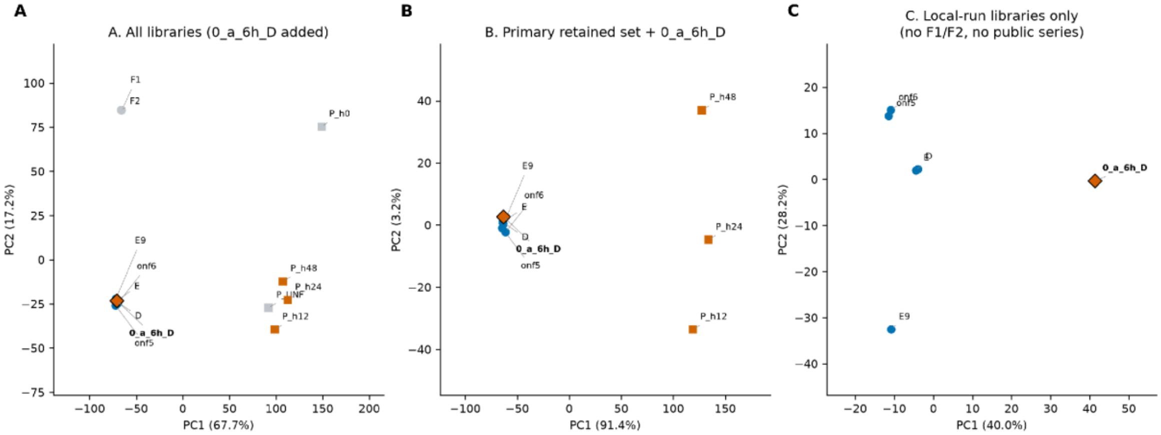


**Figure S1. Library-level principal component analysis on $\log_2$(TPM + 1) of the 2,000 most variable shared protein-coding genes.** (A) All libraries, including F1/F2, the public UNF and 0 h libraries (gray, outside the primary analysis), and 0_a_6h_D. (B) Primary retained libraries with 0_a_6h_D added for reference. (C) Local-run libraries only (onf5, onf6, E9, 0_a_6h_D, D, E), excluding F1/F2 and the public series. Circles, this study; squares, public series (P); 0_a_6h_D highlighted in red. Components are fitted separately for each panel; PC1 mainly separates datasets and may reflect both biological and technical differences. 0_a_6h_D's separation from the other libraries is sensitive to the quantification and ordination method used (main text, Section 2.2).

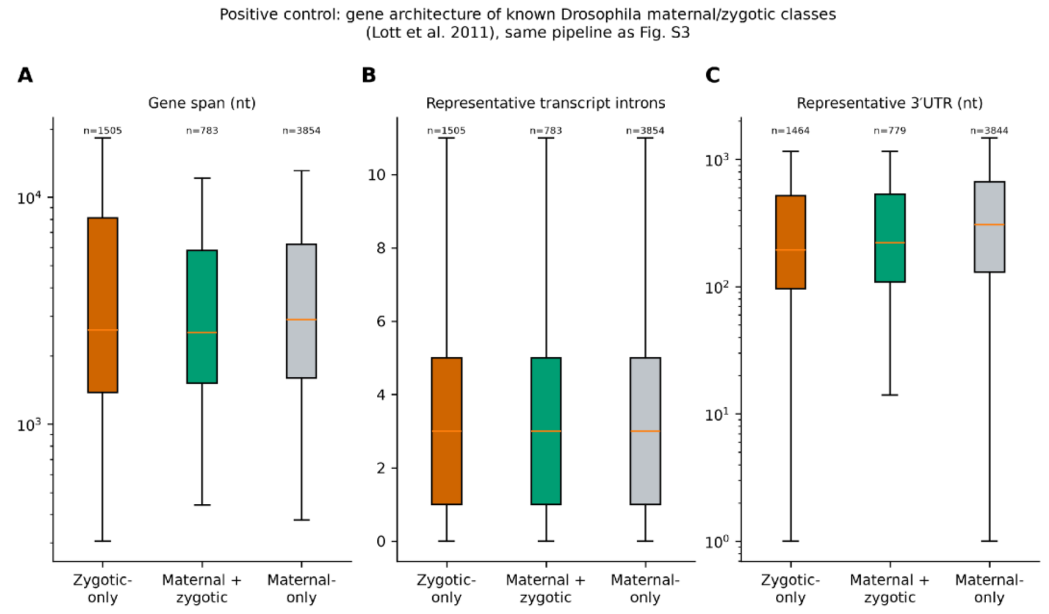


**Figure S2. Positive control: the gene-architecture test correctly separates known *Drosophila* maternal and zygotic gene classes [18].** The same two-sided Mann–Whitney U test used in Figure S6 was applied to genes classified by single-embryo allele-specific RNA-seq as zygotic-only (n = 1,505), maternal+zygotic (n = 783) or maternal-only (n = 3,854; background). (A) Gene span. (B) Representative-transcript intron number. (C) Representative 3′UTR length; A and C are logarithmic. Both zygotically active classes have significantly shorter 3′UTRs than maternal-only genes (rank-biserial −0.16 and −0.13; 95% bootstrap CIs exclude zero; $q = 3 \times 10^{-19}$ and $4 \times 10^{-8}$) and marginally fewer introns ($q = 0.017$ both), with no span difference ($q \geq 0.11$). The test therefore detects a real architectural signature when one exists, in the opposite direction from the long, intron-rich *R. prolixus* transient-increase class (Figure S6) - consistent with that class not sharing the architecture of canonical early zygotic genes.

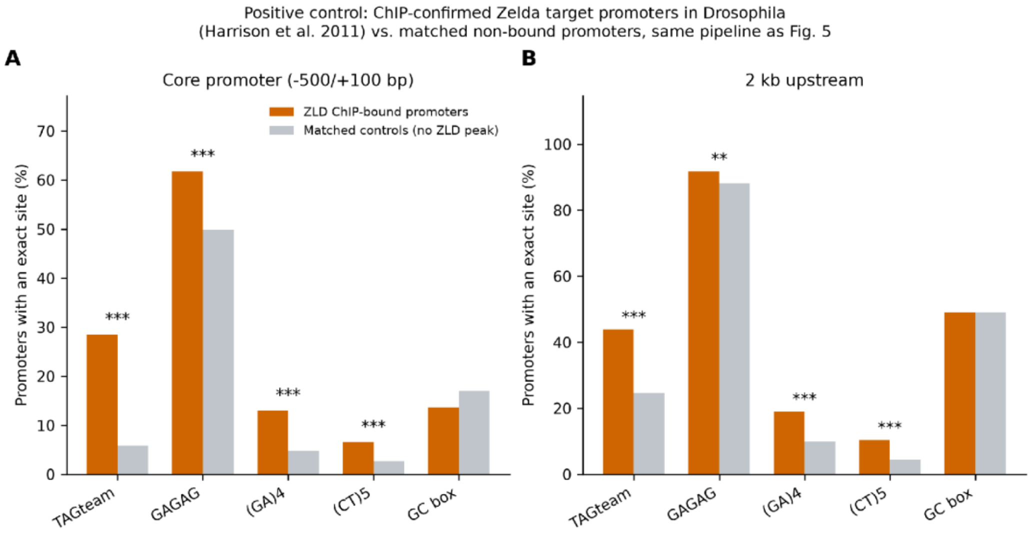


**Figure S3. Positive control: the TAGteam k-mer pipeline detects genuine *Zelda* enrichment in *Drosophila*.** The same both-strand exact-kmer test used in Figure 6 was applied to 897–898 genes with a ChIP-confirmed Zelda promoter peak [20] versus 2,680–2,694 GC- and length-matched genes without a called peak (seed 7, the primary analysis; consistent across seeds). (A) Core promoter (−500/+100 bp). (B) 2 kb upstream. TAGteam, GAGAG, $(GA)_4$ and $(CT)_5$ are all significantly enriched in ZLD-bound promoters (one-sided Fisher tests, BH-corrected; ** $q < 0.01$, *** $q < 0.001$); GC box, an unrelated motif, shows no enrichment in either region ($q \geq 0.59$), confirming specificity. The test therefore recovers a known TAGteam signature in *Drosophila*; this control does not by itself establish its sensitivity in *R. prolixus* promoters.

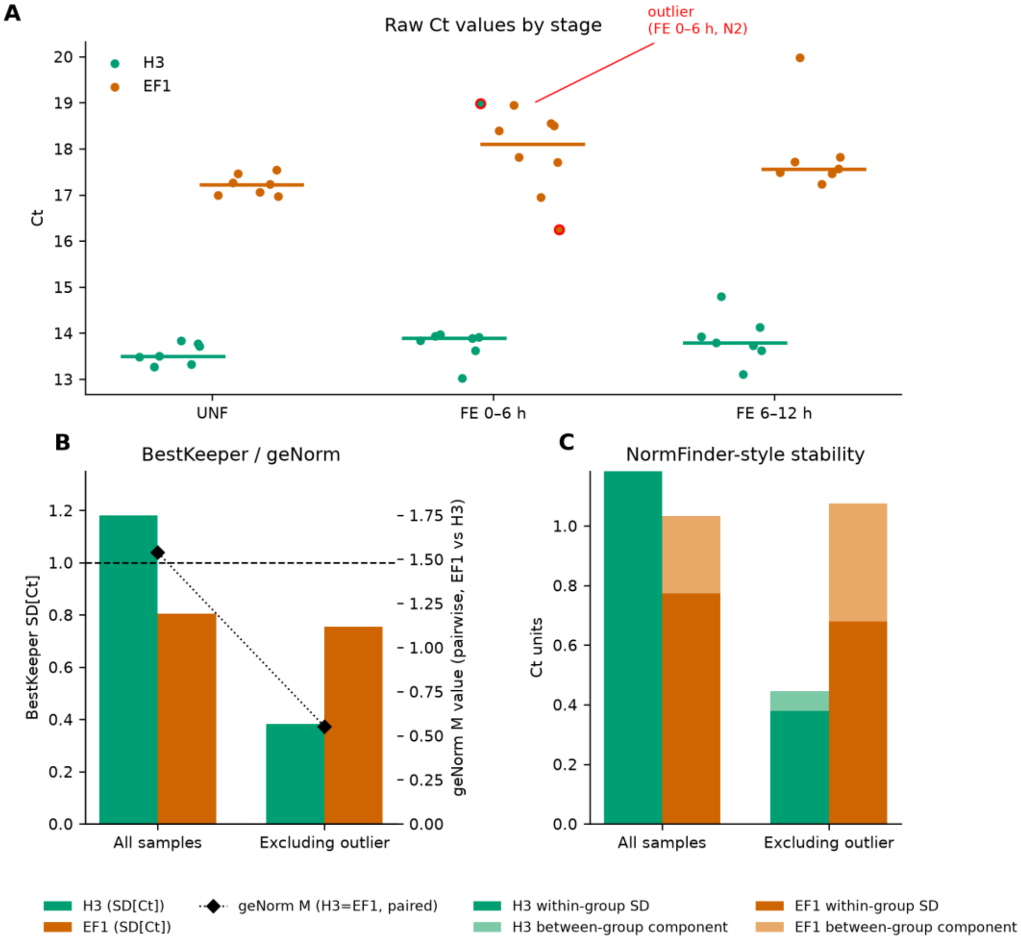


**Figure S4.** Reference-gene stability of *EF-1* and Histone H3 for RT-qPCR normalization, reimplementing the BestKeeper [60], geNorm [61] and NormFinder [62] statistics directly from the raw Ct values, because these are Excel/VBA add-ins rather than scriptable software. (A) Raw Ct values per gene and stage; a single outlier sample (FE 0–6 h, N2) is flagged in red. (B) BestKeeper SD[Ct] (bars, left axis; dashed line, the conventional SD[Ct] = 1 acceptability cutoff) and geNorm pairwise variation M (diamonds, right axis; with only two candidate genes, M is identical for both), with and without the outlier. (C) NormFinder-style decomposition into within-group noise and between-group variance component, with and without the outlier. Once the outlier is excluded, H3 is at least as stable as *EF-1* by every metric, and its between-stage variance component is smaller.

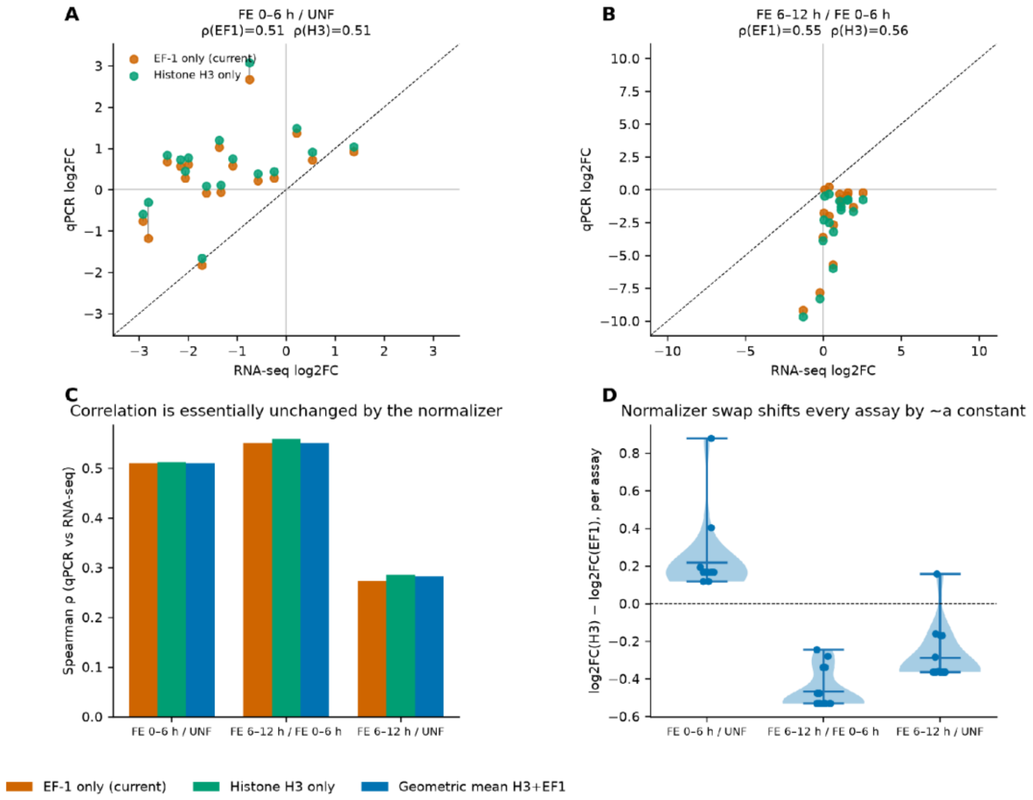


**Figure S5. Sensitivity of the RT-qPCR-RNA-seq comparison (Figure 3) to the reference-gene choice, using the 17 assays with a unique target.** (A, B) qPCR log2 fold change normalized to *EF-1* (orange) or Histone H3 (green) against RNA-seq log2 fold change, for FE 0–6 h / UNF (A) and FE 6–12 h / FE 0–6 h (B); grey lines connect the same assay under each normalizer. (C) Spearman ρ between qPCR and RNA-seq log2 fold changes is nearly identical across the three normalization schemes in all three contrasts. (D) Per-assay difference in log2 fold change between H3- and *EF-1*-normalized values; the narrow spread relative to the mean shows that switching normalizer applies an approximately constant shift within each contrast, which is why Spearman ρ is largely insensitive to this choice while individual, near-zero fold changes can change sign.

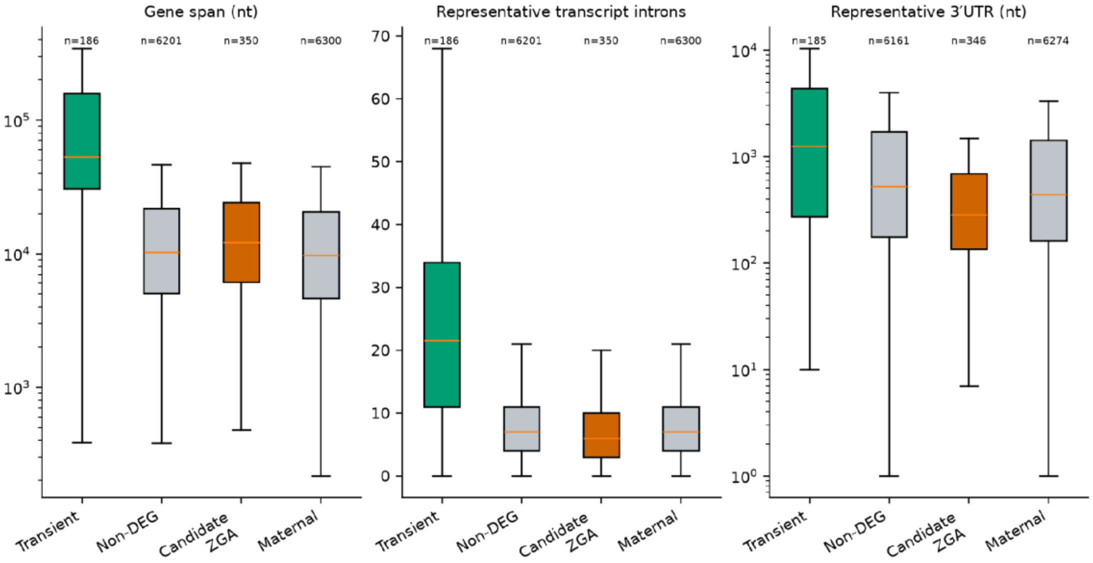


**Figure S6. Annotated architecture of transient-increase genes, expressed non-changing genes, candidate ZGA genes and expressed maternal genes outside the candidate set.** Left, genomic span; middle, intron number of the representative coding transcript; right, positive annotated 3′UTR length. Boxes show medians and interquartile ranges, whiskers 1.5 × IQR, outliers omitted; span and 3′UTR axes are logarithmic. Panel n differs from full class sizes because architecture requires a representative protein-coding transcript, absent for 18 of the 204 transient-increase genes (0 of stable, maternal-decline or candidate ZGA); the 3′UTR panel further excludes one transient-increase gene with zero annotated 3′UTR length. Complete statistics are provided in Data S1.

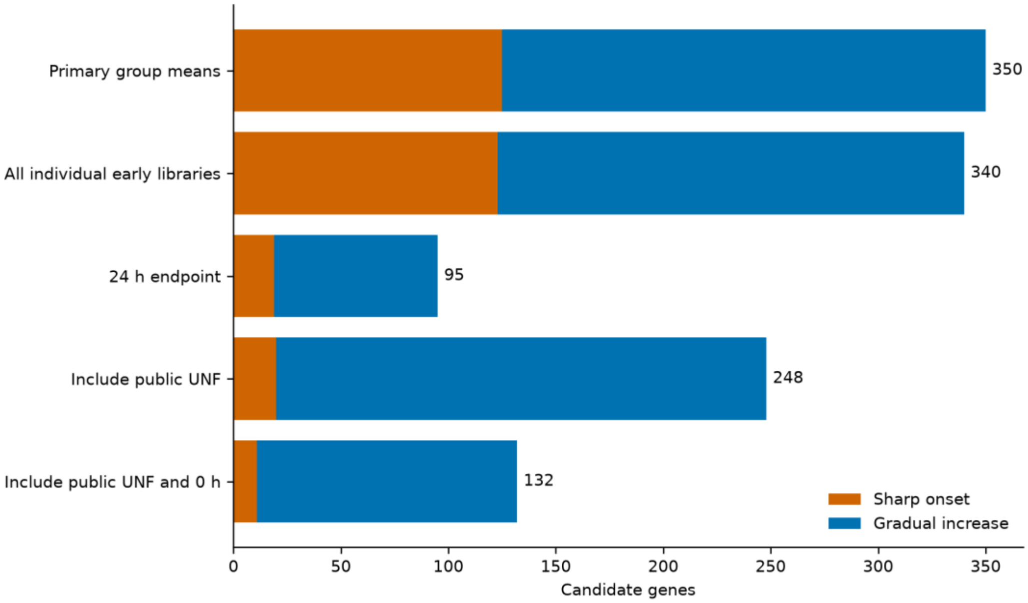

**Figure S7. Sensitivity of later expression candidates to operational definitions.** Orange, sharp-onset; blue, gradual. The primary group-mean definition gives 350 genes; thresholds in each individual early library give 340; a 24 h endpoint gives 95 (76 shared with the primary set); adding public UNF gives 248; adding public UNF and 0 h gives 132. Changes in membership reflect both reference selection and sample comparability.

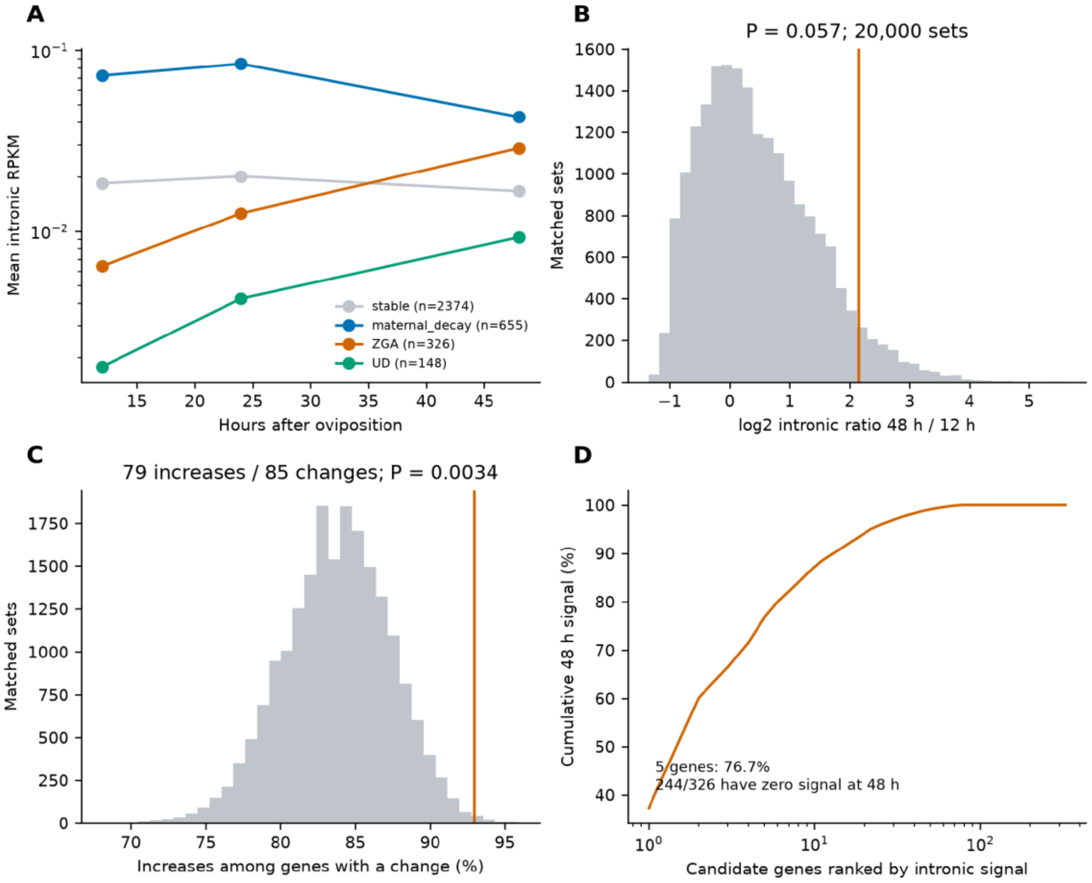


**Figure S8. Intronic signal and its sensitivity to gene sampling.** (A) Mean intronic RPKM of stable, maternal-decline, candidate ZGA and transient-increase (UD) genes across the public series. Sample sizes are smaller than the full class sizes because this analysis requires a protein-coding gene with $\geq$ 500 nt of exon-masked intronic sequence, summed across the introns of all its annotated transcripts, and $\geq$ 1 TPM in at least one public library (e.g., 148 of 204 transient-increase genes qualify; 18 have no protein-coding annotation; Figure S6 legend). (B) Pooled 48 h/12 h intronic ratio of candidates (orange) versus 20,000 control sets matched for exonic read count at 48 h (gray); empirical $P = 0.057$. (C) Fraction of increases among candidates whose intronic signal changed (79/85) versus matched controls; $P = 0.003$. (D) Cumulative share of the 48 h signal by candidates ranked by intronic signal: five genes account for 76.7%, and 244 of 326 have zero intronic reads at 48 h. These tests do not estimate biological-replicate variability.
