## Supplementary material for "Maternal RNA dynamics and energy-store changes during early embryogenesis in the kissing bug *Rhodnius prolixus*": Data S3 - Analysis code and outputs: README.txt

Supplementary Data S3. Analysis code and primary outputs.
Berni, Coelho et al. Maternal RNA remodeling and energy-store turnover precede zygotic gene expression in the kissing bug Rhodnius prolixus.

scripts/  Python and shell scripts used for rRNA depletion, mapping and quantification (rrna_depletion/, quantificar_limpo.sh),
          integration of the public time course and intronic signal (pascual2022_intron_exon.sh, nascent_intron_exon.sh, robustez_zga.py, zga_common.py),
          gene architecture (features_e_arquitetura.py), promoter and motif analyses (revision_local/scripts/02_promoters.py, 04_binding_sites.py, 05_summarize_motifs.py, motivos_zga.py),
          GO, intronic and metabolic analyses (03_go_introns_metabolism.py, figures_manuscript/go_ora.py), RT-qPCR analyses (08_refgene_stability.py, 09_qpcr_normalization_sensitivity.py, 11_figure3_qpcr.py),
          sensitivity analyses of the FE 0-6 h libraries (12_e9_sensitivity.py, 13_figureS1_0a6hD.py, 14_e9_sensitivity_GO_architecture_oxphos.py), positive controls (positive_control_drosophila/) and figures.
          Absolute paths in the scripts refer to the authors' computing environment and must be adapted.
outputs/  GFOLD outputs for the primary contrasts (gfold_scenarioB_rrna_depleted/) and for the substitution/combination of the two FE 0-6 h libraries (gfold_sensitivity_0a6hD/),
          read counts per library, mapping summaries before and after computational rRNA depletion, and the StringTie-to-RefSeq gene correspondence.
          Library names: onf5, onf6 = UNF-a, UNF-b; E9 = FE 0-6 h-a (retained); 0_a_6h_D = FE 0-6 h-b (excluded); D, E = FE 6-12 h-a, -b.
