## Supplementary material for "Maternal RNA dynamics and energy-store changes during early embryogenesis in the kissing bug *Rhodnius prolixus*": Data S3 - Analysis code and outputs: features_e_arquitetura.py

```
#!/usr/bin/env python3
"""
Arquitetura genica dos conjuntos ZGA / classes temporais — recalculada do zero.

  python3 features_e_arquitetura.py

POR QUE ESTE ARQUIVO EXISTE
  Os numeros de arquitetura que estao no manuscrito ("6 vs 8 introns,
  P = 5e-6"; "3'UTR 289 vs 672 nt, P = 1e-8") vieram de uma tabela de features
  montada numa maquina anterior, sobre o conjunto ZGA antigo e com um controle
  que nao esta mais definido do mesmo jeito. Depois da deplecao de rRNA e da
  renormalizacao o conjunto mudou (353 genes), entao estes numeros precisam
  sair do GTF outra vez, com o controle declarado explicitamente.

  A tabela de features e cacheada em features_por_gene.tsv — ler o GTF inteiro
  leva um minuto e nao ha razao para repetir a cada execucao.

CONTROLE
  Genes maternos expressos: our_UNF >= 10 TPM e fora do conjunto ZGA. E o
  contraste que interessa — "os genes que ligam entre 12 e 48 h sao diferentes
  dos que a mae ja depositou" — e nao ZGA contra todo o genoma, que misturaria
  genes nao expressos e favoreceria qualquer diferenca.
"""

import collections
import os

import numpy as np
import pandas as pd
from scipy import stats

import zga_common as Z

CACHE = f"{Z.OUT}/features_por_gene.tsv"


def construir_features():
    """Comprimento do gene, numero de introns e 3'UTR por gene, a partir do GTF.

    Este GTF e uma conversao do GFF3 e nao traz linhas de feature `gene` com
    gene_id utilizavel — foi o mesmo motivo de `gene_biotype` faltar antes. Por
    isso o comprimento do gene e derivado da extensao dos exons (menor inicio ao
    maior fim entre todos os transcritos), nao de uma linha `gene`.

    A 3'UTR e tentada em duas vias: features three_prime_utr, se existirem, e
    senao a partir do fim do CDS ate o fim do transcrito, respeitando a fita. Se
    nenhuma das duas existir no arquivo, a coluna sai vazia e a comparacao de
    3'UTR e reportada como indisponivel em vez de silenciosamente ausente.
    """
    ex = collections.defaultdict(list)       # exons por transcrito
    t2gene = {}
    cds = collections.defaultdict(list)      # CDS por transcrito
    utr3_feat = collections.defaultdict(list)
    strand = {}

    for l in open(Z.GTF):
        f = l.split("\t")
        if len(f) < 9:
            continue
        d = Z._attrs(f[8])
        g = Z._gid(d)
        t = Z._tid(d)
        ini, fim = int(f[3]), int(f[4])
        if f[2] == "exon" and t:
            ex[t].append((ini, fim))
            if g:
                t2gene[t] = g
                strand[g] = f[6]
        elif f[2] == "CDS" and t:
            cds[t].append((ini, fim))
        elif f[2] in ("three_prime_utr", "3UTR", "three_prime_UTR") and g:
            utr3_feat[g].append(fim - ini + 1)

    # extensao genomica e numero de introns, a partir dos exons
    lim = {}
    nintron = collections.defaultdict(int)
    for t, xs in ex.items():
        g = t2gene.get(t)
        if g is None:
            continue
        a, b = min(x[0] for x in xs), max(x[1] for x in xs)
        if g in lim:
            lim[g] = (min(lim[g][0], a), max(lim[g][1], b))
        else:
            lim[g] = (a, b)
        nintron[g] = max(nintron[g], len(xs) - 1)

    # 3'UTR derivada do CDS quando nao houver feature propria
    utr3_cds = collections.defaultdict(list)
    for t, cs in cds.items():
        g = t2gene.get(t)
        if g is None or t not in ex:
            continue
        xs = sorted(ex[t])
        comp = sum(b - a + 1 for a, b in xs)
        fita = strand.get(g, "+")
        if fita == "+":
            fim_cds = max(b for _, b in cs)
            n = sum(max(0, b - max(a, fim_cds)) for a, b in xs)
        else:
            ini_cds = min(a for a, _ in cs)
            n = sum(max(0, min(b, ini_cds) - a) for a, b in xs)
        if 0 <= n <= comp:
            utr3_cds[g].append(n)

    fonte = ("feature three_prime_utr" if len(utr3_feat) >= 1000 else
             ("derivada do CDS" if len(utr3_cds) >= 1000 else "indisponivel"))
    utr = utr3_feat if fonte.startswith("feature") else (utr3_cds if fonte != "indisponivel" else {})
    print(f"  3'UTR: {fonte} ({len(utr)} genes)")

    genes = sorted(set(lim) | set(nintron))
    return pd.DataFrame({
        "gene": genes,
        "glen": [lim[g][1] - lim[g][0] + 1 if g in lim else np.nan for g in genes],
        "n_intron": [nintron.get(g, np.nan) for g in genes],
        "utr3": [np.median(utr[g]) if utr.get(g) else np.nan for g in genes],
    }).set_index("gene")


def carregar_features():
    if os.path.exists(CACHE):
        F = pd.read_csv(CACHE, sep="\t", index_col=0)
        print(f"features lidas do cache: {CACHE} ({len(F)} genes)")
    else:
        print("montando features a partir do GTF (leva ~1 min)...")
        F = construir_features()
        F.to_csv(CACHE, sep="\t")
        print(f"features gravadas em {CACHE} ({len(F)} genes)")
    n3 = int(F.utr3.notna().sum())
    if n3 < 1000:
        print(f"  AVISO: so {n3} genes com 3'UTR neste GTF — a comparacao de 3'UTR "
              "nao pode ser feita e as afirmacoes de 3'UTR devem sair do texto.")
    else:
        print(f"  3'UTR disponivel para {n3} genes")
    return F


def comparar(F, alvo, ctrl, nome_alvo, nome_ctrl):
    linhas = []
    for col, rot in [("glen", "comprimento do gene (nt)"),
                     ("n_intron", "numero de introns"),
                     ("utr3", "3'UTR (nt)")]:
        a = F.loc[[g for g in alvo if g in F.index], col].dropna()
        b = F.loc[[g for g in ctrl if g in F.index], col].dropna()
        if len(a) < 10 or len(b) < 10:
            print(f"  {rot}: n insuficiente (alvo {len(a)}, controle {len(b)}) — pulado")
            continue
        p = stats.mannwhitneyu(a, b)[1]
        print(f"  {rot}: {nome_alvo} mediana {a.median():.0f} (n={len(a)})  "
              f"vs {nome_ctrl} {b.median():.0f} (n={len(b)})   P = {p:.1e}")
        linhas.append(dict(variavel=rot, grupo=nome_alvo, n_alvo=len(a),
                           mediana_alvo=a.median(), n_controle=len(b),
                           mediana_controle=b.median(), P=p))
    return linhas


def main():
    d = Z.carregar()
    A, zga = d["A"], d["zga"]
    F = carregar_features()

    materno = [g for g in A.index[A.our_UNF >= 10] if g not in zga]
    print(f"\nZGA {len(zga)} genes  vs  maternos expressos {len(materno)} genes\n")
    print("ZGA (12-48 h) vs maternos expressos:")
    linhas = comparar(F, sorted(zga), materno, "ZGA", "materno")

    print("\nSubconjunto de inicio abrupto (sharp) vs maternos expressos:")
    linhas += comparar(F, sorted(d["sharp"]), materno, "ZGA sharp", "materno")

    # classes temporais das nossas bibliotecas, direto dos arquivos do GFOLD
    cols = ["gene", "name", "gfold", "E", "log2fdc", "RPKM1", "RPKM2"]
    G1 = pd.read_csv(f"{Z.BASE}/differential_expression/gfold_scenarioB_rrna_depleted/"
                     "FE0_6h_vs_UNF.gfold", sep="\t", comment="#", header=None, names=cols)
    G2 = pd.read_csv(f"{Z.BASE}/differential_expression/gfold_scenarioB_rrna_depleted/"
                     "FE6_12h_vs_FE0_6h.gfold", sep="\t", comment="#", header=None, names=cols)
    m = G1.merge(G2, on="gene", suffixes=("_a", "_b"))
    sinal = lambda v: np.where(v > 0, "U", np.where(v < 0, "D", "n"))
    m["t"] = pd.Series(sinal(m.gfold_a)).str.cat(pd.Series(sinal(m.gfold_b)))
    m["g"] = [g if str(g).startswith("gene-") else "gene-" + str(g) for g in m.gene]
    # Controle das classes: nao-DEG EXPRESSOS. Usar todos os nao-DEG incluiria
    # milhares de genes nao expressos, que sao curtos e pobres em introns — o
    # contraste ficaria inflado por ausencia de expressao, nao por classe.
    expresso = set(A.index[A.our_UNF >= 1])
    naodeg = [g for g in m.g[m.t == "nn"] if g in expresso]
    classes = [("Un", "ativado cedo, sustentado"), ("UD", "onda transiente (0-6 h)"),
               ("nU", "ativado tarde (6-12 h)"), ("Dn", "removido cedo"),
               ("nD", "removido tarde"), ("DU", "depressao transiente")]
    print(f"\nClasses temporais vs nao-DEG expressos (n={len(naodeg)}):")
    for k, rot in classes:
        ids = [g for g in m.g[m.t == k]]
        print(f"\n  {rot}  (n={len(ids)}):")
        linhas += comparar(F, ids, naodeg, rot, "nao-DEG expr")

    pd.DataFrame(linhas).to_csv(f"{Z.OUT}/arquitetura_por_grupo.tsv", sep="\t", index=False)
    print(f"\nTabela: {Z.OUT}/arquitetura_por_grupo.tsv")


if __name__ == "__main__":
    main()
```
