## Supplementary material for "Maternal RNA dynamics and energy-store changes during early embryogenesis in the kissing bug *Rhodnius prolixus*": Data S3 - Analysis code and outputs: figura6.py

```
#!/usr/bin/env python3
"""
Figura 6 — ZGA maior entre 12 e 48 h. Refeita sobre os dados depletados de rRNA
e renormalizados, sem a UNF e o 0 h de Pascual.

  python3 figura6.py

Depende de features_por_gene.tsv, produzido por features_e_arquitetura.py.
Rode aquele primeiro.

PAINEIS
  A  correlacao de Spearman entre as bibliotecas retidas
  B  genes com inicio de novo: quantos passam de <1 TPM a >=10 TPM em cada estagio
  C  painel de reguladores zigoticos canonicos ao longo do tempo
  D  destino das nossas classes temporais no curso de 12-48 h do Pascual
  E  arquitetura: ZGA contra maternos expressos
"""

import os

import matplotlib as mpl
import numpy as np
import pandas as pd

mpl.use("Agg")
import matplotlib.pyplot as plt
from matplotlib.gridspec import GridSpec

import zga_common as Z

FIGDIR = f"{Z.BASE}/figures_manuscript"
os.makedirs(FIGDIR, exist_ok=True)
mpl.rcParams.update({"font.family": "DejaVu Sans", "font.size": 8,
                     "axes.linewidth": 0.6, "axes.spines.top": False,
                     "axes.spines.right": False, "pdf.fonttype": 42,
                     "svg.fonttype": "none"})
UP, DN, NS, INK = "#D55E00", "#0072B2", "#C9CDD3", "#222222"

d = Z.carregar()
A, zga, sharp = d["A"], d["zga"], d["sharp"]
F = pd.read_csv(f"{Z.OUT}/features_por_gene.tsv", sep="\t", index_col=0)

fig = plt.figure(figsize=(7.2, 8.4))
gs = GridSpec(3, 2, figure=fig, height_ratios=[1.0, 1.0, 1.0],
              wspace=0.42, hspace=0.55, left=0.10, right=0.97, top=0.95, bottom=0.05)

# ---- A: correlacao ---------------------------------------------------------
rot = {"h12": "12 h (P)", "h24": "24 h (P)", "h48": "48 h (P)",
       "our_UNF": "UNF", "our_0_6": "0–6 h", "our_6_12": "6–12 h"}
M = np.log2(A[list(rot)] + 1).rename(columns=rot)
C = M.corr(method="spearman")
axA = fig.add_subplot(gs[0, 0])
im = axA.imshow(C.values, cmap="viridis", vmin=float(C.values.min()), vmax=1)
axA.set_xticks(range(len(C))); axA.set_xticklabels(C.columns, rotation=45, ha="right", fontsize=6.5)
axA.set_yticks(range(len(C))); axA.set_yticklabels(C.columns, fontsize=6.5)
for i in range(len(C)):
    for j in range(len(C)):
        axA.text(j, i, f"{C.values[i,j]:.2f}", ha="center", va="center",
                 fontsize=5.2, color="w" if C.values[i, j] < 0.93 else "k")
axA.set_title("Spearman correlation", fontsize=9, loc="left")
fig.colorbar(im, ax=axA, fraction=0.046, pad=0.04).ax.tick_params(labelsize=6)

# ---- B: inicio de novo, por PRIMEIRA travessia do limiar ----------------
# Contar "silencioso antes e >=10 TPM neste estagio" conta o mesmo gene em 12,
# 24 e 48 h, porque quem liga as 12 h continua ligado depois. O que interessa e
# quando cada gene cruza o limiar pela PRIMEIRA vez.
axB = fig.add_subplot(gs[0, 1])
base = A[["our_UNF", "our_0_6", "our_6_12"]].max(axis=1)
silencioso = A.index[base < 1]
primeira = {"12 h": 0, "24 h": 0, "48 h": 0}
for g in silencioso:
    r = A.loc[g]
    for st, rot in [("h12", "12 h"), ("h24", "24 h"), ("h48", "48 h")]:
        if r[st] >= 10:
            primeira[rot] += 1
            break
novos = primeira
axB.bar(range(3), list(novos.values()), color=UP, width=0.6)
for i, v in enumerate(novos.values()):
    axB.text(i, v + max(novos.values()) * 0.02, str(v), ha="center", fontsize=7)
axB.set_xticks(range(3)); axB.set_xticklabels(list(novos))
axB.set_ylabel("Genes reaching ≥ 10 TPM\nfor the first time", fontsize=7.5)
axB.set_title("De novo onset", fontsize=9, loc="left", pad=10)

# ---- C: reguladores zigoticos ---------------------------------------------
# Painel de marcadores, em tres blocos. Genes testados e ausentes em todos os
# estagios (runt, even-skipped, fushi tarazu, labial, pannier, tolloid: < 1 TPM
# em tudo) foram retirados das linhas — dizer isso na legenda informa mais do
# que seis linhas pretas. Os identificadores vem da tabela de ortologos RBH ou,
# para os genes de padronizacao, do simbolo/LOC da anotacao.
BLOCOS = [
    ("Zygotic regulators", [
        ("twist", "gene-LOC141449294"), ("snail/escargot", "gene-esg"),
        ("Dichaete", "gene-LOC141455696"), ("odd-skipped", "gene-LOC141451858"),
        ("sloppy-paired", "gene-LOC141456789"), ("caudal", "gene-LOC141461734"),
        ("tailless", "gene-tll"), ("Deformed", "gene-Dfd")]),
    ("Axial patterning", [
        ("decapentaplegic", "gene-dpp"), ("short gastrulation", "gene-sog"),
        ("engrailed", "gene-LOC141453912"), ("cubitus interruptus", "gene-ci"),
        ("hedgehog", "gene-hh"), ("wingless", "gene-wg")]),
    ("FET orthogroup", [("cabeza (FET)", "gene-caz")]),
    ("Maternal, stable", [
        ("brinker", "gene-brk"), ("Mad", "gene-Mad"),
        ("dorsal", "gene-LOC141456894"), ("twisted gastrulation", "gene-LOC141450135")]),
]
presentes, separadores, faltando = [], [], []
for titulo, itens in BLOCOS:
    achados = [(n, g) for n, g in itens if g in A.index]
    faltando += [n for n, g in itens if g not in A.index]
    if achados:
        if presentes: separadores.append(len(presentes) - 0.5)
        presentes += achados
if faltando:
    print("AVISO: fora da matriz compartilhada: " + ", ".join(faltando))
print(f"painel: {len(presentes)} genes em {len(BLOCOS)} blocos")

axC = fig.add_subplot(gs[1, :])
cols = ["our_UNF", "our_0_6", "our_6_12", "h12", "h24", "h48"]
rotcols = ["UNF", "0–6 h", "6–12 h", "12 h (P)", "24 h (P)", "48 h (P)"]
V = np.log10(A.loc[[g for _, g in presentes], cols].values + 1)
im2 = axC.imshow(V, cmap="magma", aspect="auto")
axC.set_yticks(range(len(presentes)))
axC.set_yticklabels([n for n, _ in presentes], fontsize=6.5, style="italic")
axC.set_xticks(range(len(cols))); axC.set_xticklabels(rotcols, fontsize=7)
axC.axvline(2.5, color="w", lw=1.2)
for i in range(V.shape[0]):
    for j in range(V.shape[1]):
        axC.text(j, i, f"{10**V[i,j]-1:.0f}", ha="center", va="center", fontsize=5.2,
                 color="w" if V[i, j] < V.max() * 0.6 else "k")
for y in separadores:
    axC.axhline(y, color="w", lw=1.6)
axC.set_title("Zygotic regulators, axial patterning and maternal controls (TPM)",
              fontsize=9, loc="left")
fig.colorbar(im2, ax=axC, fraction=0.02, pad=0.02).ax.set_ylabel("log$_{10}$(TPM+1)", fontsize=6)

# ---- D: destino das nossas classes -----------------------------------------
colsg = ["gene", "name", "gfold", "E", "log2fdc", "RPKM1", "RPKM2"]
GD = f"{Z.BASE}/differential_expression/gfold_scenarioB_rrna_depleted"
G1 = pd.read_csv(f"{GD}/FE0_6h_vs_UNF.gfold", sep="\t", comment="#", header=None, names=colsg)
G2 = pd.read_csv(f"{GD}/FE6_12h_vs_FE0_6h.gfold", sep="\t", comment="#", header=None, names=colsg)
m = G1.merge(G2, on="gene", suffixes=("_a", "_b"))
sinal = lambda v: np.where(v > 0, "U", np.where(v < 0, "D", "n"))
m["t"] = pd.Series(sinal(m.gfold_a)).str.cat(pd.Series(sinal(m.gfold_b)))
m["g"] = [g if str(g).startswith("gene-") else "gene-" + str(g) for g in m.gene]
classes = [("Un", "Early, sustained"), ("UD", "Transient wave"), ("nU", "Late activated"),
           ("Dn", "Early cleared"), ("nD", "Late cleared"), ("DU", "Transient depletion")]
axD = fig.add_subplot(gs[2, 0])
lfc = np.log2((A.h48 + 1) / (A.h12 + 1))
med = []
for k, rotulo in classes:
    ids = [g for g in m.g[m.t == k] if g in lfc.index]
    med.append(lfc[ids].median() if ids else np.nan)
y = np.arange(len(classes))
axD.barh(y, med, color=[UP if v > 0 else DN for v in med], height=0.6)
axD.axvline(0, color="#888", lw=0.6)
axD.set_yticks(y); axD.set_yticklabels([r for _, r in classes], fontsize=7)
axD.invert_yaxis(); axD.set_xlabel("median log$_2$ (48 h / 12 h)")
axD.set_title("Fate of early classes at 12–48 h", fontsize=9, loc="left")

# ---- E: arquitetura, tres variaveis e tres grupos -----------------------
# O painel antigo punha numero de introns e 3'UTR no mesmo eixo log, o que nao
# tem sentido dimensional, e omitia comprimento do gene — justamente a variavel
# em que os genes ZGA contrariam o esperado (sao MAIORES que os maternos, nao
# menores). Aqui as tres variaveis ficam em eixos proprios, e a onda transiente
# entra como contraponto: e o grupo com a arquitetura mais extrema do estudo.
gsE = gs[2, 1].subgridspec(1, 3, wspace=0.75)
materno = [g for g in A.index[A.our_UNF >= 10] if g not in zga]
onda = [g for g in m.g[m.t == "UD"] if g in F.index]
naodeg = [g for g in m.g[m.t == "nn"] if g in F.index and g in set(A.index[A.our_UNF >= 1])]
grupos = [("wave", onda, "#E69F00"), ("ctrl", naodeg, NS),
          ("ZGA", sorted(zga), UP), ("mat.", materno, NS)]
from scipy import stats as _st
eixos_E = []
for k, (col, rot, logy) in enumerate([("glen", "Gene length (nt)", True),
                                      ("n_intron", "Introns (n)", False),
                                      ("utr3", "3′UTR (nt)", True)]):
    ax = fig.add_subplot(gsE[0, k]); eixos_E.append(ax)
    dados, cores = [], []
    for _, ids, c in grupos:
        v = F.loc[[g for g in ids if g in F.index], col].dropna()
        dados.append(v.values); cores.append(c)
    bp = ax.boxplot(dados, showfliers=False, patch_artist=True, widths=0.62,
                    medianprops=dict(color=INK, lw=1.0), whiskerprops=dict(lw=0.5),
                    capprops=dict(lw=0.5), boxprops=dict(lw=0.5))
    for pth, c in zip(bp["boxes"], cores): pth.set_facecolor(c)
    if logy: ax.set_yscale("log")
    ax.set_xticks(range(1, 5))
    ax.set_xticklabels([g[0] for g in grupos], fontsize=6)
    ax.set_ylabel(rot, fontsize=7)
    ax.tick_params(labelsize=6)
    # significancia de cada par (onda vs non-DEG; ZGA vs materno)
    def _bigode(v):
        q1, q3 = np.percentile(v, [25, 75]); li = q3 + 1.5 * (q3 - q1)
        return v[v <= li].max() if (v <= li).any() else q3
    topo = max(_bigode(d) for d in dados if len(d))
    for (i, j) in [(0, 1), (2, 3)]:
        if len(dados[i]) > 10 and len(dados[j]) > 10:
            P = _st.mannwhitneyu(dados[i], dados[j])[1]
            txt = "n.s." if P > 0.05 else ("*" if P > 1e-3 else ("**" if P > 1e-10 else "***"))
            y = topo * (1.6 if logy else 1.10) * (1.0 if (i, j) == (0, 1) else (2.6 if logy else 1.22))
            ax.plot([i + 1, j + 1], [y, y], lw=0.5, color=INK)
            ax.text((i + j) / 2 + 1, y * (1.12 if logy else 1.02), txt,
                    ha="center", fontsize=6, color=INK)
    ax.set_ylim(top=topo * (7 if logy else 1.45))
axE = eixos_E[0]
eixos_E[1].set_title("Gene architecture", fontsize=9, loc="center", pad=14)
eixos_E[0].text(0.0, -0.34, "wave, transient wave · ctrl, expressed non-DEG · mat., expressed maternal",
                transform=eixos_E[0].transAxes, fontsize=5.2, color="#666666")

for a, l, dx in zip([axA, axB, axC, axD, axE], "ABCDE", [-0.26, -0.20, -0.07, -0.30, -0.55]):
    a.text(dx, 1.14, l, transform=a.transAxes, fontsize=12, fontweight="bold")

o = f"{FIGDIR}/Figure6_Pascual_ZGA_timing"
fig.savefig(o + ".png", dpi=600, bbox_inches="tight")
fig.savefig(o + ".pdf", bbox_inches="tight")
print(f"\nfigura: {o}.png / .pdf")
print(f"inicio de novo (primeira travessia de 10 TPM): {novos}")
print(f"  genes silenciosos nas nossas bibliotecas: {len(silencioso)}")
print(f"ZGA {len(zga)} (sharp {len(sharp)}), maternos expressos {len(materno)}")
```
