## Supplementary material for "Maternal RNA dynamics and energy-store changes during early embryogenesis in the kissing bug *Rhodnius prolixus*": Data S3 - Analysis code and outputs: fig1.py

```
import pandas as pd, numpy as np, matplotlib as mpl
mpl.use('Agg'); import matplotlib.pyplot as plt
from matplotlib.gridspec import GridSpec
D='/mnt/user-data/uploads/archiv2--sequences--rhodnius/reanalysis_2026/differential_expression/gfold_scenarioB_rrna_depleted/'
cols=['gene','name','gfold','E','log2fdc','RPKM1','RPKM2']
a=pd.read_csv(D+'FE0_6h_vs_UNF.gfold',sep='\t',comment='#',header=None,names=cols)
b=pd.read_csv(D+'FE6_12h_vs_FE0_6h.gfold',sep='\t',comment='#',header=None,names=cols)
mpl.rcParams.update({'font.family':'DejaVu Sans','font.size':8,'axes.linewidth':0.6,'xtick.major.width':0.6,'ytick.major.width':0.6,'axes.spines.top':False,'axes.spines.right':False,'pdf.fonttype':42,'svg.fonttype':'none'})
UP='#D55E00'; DN='#0072B2'; NS='#C9CDD3'; INK='#222222'
fig=plt.figure(figsize=(7.2,6.2))
gs=GridSpec(2,2,figure=fig,wspace=0.35,hspace=0.45)
def scatter(ax,df,xl,yl,title):
    x=np.log10(df.RPKM1+0.1); y=np.log10(df.RPKM2+0.1)
    ns=df.gfold==0; up=df.gfold>0; dn=df.gfold<0
    ax.scatter(x[ns],y[ns],s=3,c=NS,lw=0,rasterized=True)
    ax.scatter(x[dn],y[dn],s=6,c=DN,lw=0,rasterized=True)
    ax.scatter(x[up],y[up],s=6,c=UP,lw=0,rasterized=True)
    lim=[-1.1,max(x.max(),y.max())+0.2]; ax.plot(lim,lim,ls='--',lw=0.5,c='#777')
    ax.set_xlim(lim); ax.set_ylim(lim); ax.set_aspect('equal')
    ax.set_xlabel(xl); ax.set_ylabel(yl); ax.set_title(title,fontsize=9,loc='left')
    ax.text(0.03,0.97,f'Up  {up.sum()}',color=UP,transform=ax.transAxes,va='top',fontweight='bold')
    ax.text(0.97,0.03,f'Down  {dn.sum()}',color=DN,transform=ax.transAxes,ha='right',fontweight='bold')
axA=fig.add_subplot(gs[0,0]); scatter(axA,a,'Unfertilized eggs  log$_{10}$(RPKM+0.1)','FE 0–6 h  log$_{10}$(RPKM+0.1)','Unfertilized vs FE 0–6 h')
axB=fig.add_subplot(gs[0,1]); scatter(axB,b,'FE 0–6 h  log$_{10}$(RPKM+0.1)','FE 6–12 h  log$_{10}$(RPKM+0.1)','FE 0–6 h vs FE 6–12 h')
# C bars
axC=fig.add_subplot(gs[1,0])
labs=['UNF → 0–6 h','0–6 h → 6–12 h']; ups=[(a.gfold>0).sum(),(b.gfold>0).sum()]; dns=[(a.gfold<0).sum(),(b.gfold<0).sum()]
yy=np.arange(2)
axC.barh(yy-0.19,ups,height=0.36,color=UP,label='Up-regulated')
axC.barh(yy+0.19,dns,height=0.36,color=DN,label='Down-regulated')
for i in range(2):
    axC.text(ups[i]+8,i-0.19,str(ups[i]),va='center',color=INK); axC.text(dns[i]+8,i+0.19,str(dns[i]),va='center',color=INK)
axC.set_yticks(yy); axC.set_yticklabels(labs); axC.invert_yaxis(); axC.set_xlabel('Number of genes (GFOLD ≠ 0)')
axC.set_xlim(0,560); axC.legend(frameon=False,loc='lower right',bbox_to_anchor=(1.0,0.36)); axC.set_title('DEGs per transition',fontsize=9,loc='left')
# D trajectories
m=a.merge(b,on='gene',suffixes=('_a','_b'))
s=lambda v: np.where(v>0,'U',np.where(v<0,'D','n'))
m['t']=pd.Series(s(m.gfold_a)).str.cat(pd.Series(s(m.gfold_b)))
cat=[('Un','Early activated, sustained',UP),('UD','Transient early (0–6 h) wave',UP),('nU','Late activated (6–12 h)',UP),
     ('Dn','Early cleared',DN),('nD','Late cleared',DN),('DU','Transient early depletion',DN)]
axD=fig.add_subplot(gs[1,1])
prof={'U':1,'D':-1,'n':0}
cnt=m.t.value_counts()
for i,(k,lab,colr) in enumerate(cat):
    y0=-i*1.0
    pts=[0,prof[k[0]],prof[k[0]]+prof[k[1]]]
    xs=[0,1.3,2.6]; ys=[y0+0.3*p for p in pts]
    axD.plot(xs,ys,color=colr,lw=2,solid_capstyle='round'); axD.scatter(xs,ys,s=14,color=colr,zorder=3,edgecolor='white',lw=0.8)
    axD.text(4.3,y0,f'{cnt.get(k,0)}',va='center',ha='right',color=INK,fontweight='bold'); axD.text(4.5,y0,lab,va='center',color=INK)
axD.set_xlim(-0.4,10.2); axD.set_ylim(-5.6,0.7)
axD.set_xticks([0,1.3,2.6]); axD.set_xticklabels(['UNF','0–6h','6–12h'],fontsize=7); axD.set_yticks([])
axD.spines['left'].set_visible(False); axD.set_title('Temporal classes of DEGs',fontsize=9,loc='left')
for ax,l in zip([axA,axB,axC,axD],'ABCD'):
    ax.text(-0.22,1.08,l,transform=ax.transAxes,fontsize=12,fontweight='bold',va='top')
o='/mnt/user-data/outputs/Figure1_MZT_Rhodnius'
fig.savefig(o+'.png',dpi=600,bbox_inches='tight'); fig.savefig(o+'.pdf',bbox_inches='tight'); fig.savefig(o+'.tiff',dpi=600,bbox_inches='tight',pil_kwargs={'compression':'tiff_lzw'})
m[['gene','name_a','gfold_a','gfold_b','RPKM1_a','RPKM2_a','RPKM2_b','t']].rename(columns={'name_a':'name','RPKM1_a':'RPKM_UNF','RPKM2_a':'RPKM_FE0_6h','RPKM2_b':'RPKM_FE6_12h','gfold_a':'GFOLD_UNFvsFE0_6h','gfold_b':'GFOLD_FE0_6hvsFE6_12h','t':'trajectory'}).to_csv('/mnt/user-data/outputs/TableS_Figure1_DEG_trajectories.tsv',sep='\t',index=False)
print(cnt)
```
