## Supplementary material for "Maternal RNA dynamics and energy-store changes during early embryogenesis in the kissing bug *Rhodnius prolixus*": Data S3 - Analysis code and outputs: fig2.py

```
import pandas as pd, numpy as np, matplotlib as mpl
mpl.use('Agg'); import matplotlib.pyplot as plt
r=pd.read_csv('/mnt/user-data/outputs/TableS_GO_enrichment.tsv',sep='\t')
vert='chordate|forebrain|brain|neural crest|kidney|lung|heart|cardiac|T cell|B cell|lymph|bone|osteo|placenta|mammary|hair|skin|telencephalon|cerebral|spinal|immune|leukocyte|neuron projection|synap|intestinal|epithelial cell apoptotic|axon|blood vessel|vascul|angiogen'
q=r[r.nonredundant & (r.k>=5) & (r.FDR<0.05) & ~r.term.str.contains(vert,case=False)]
order=['Early up (UNF→0–6 h)','Transient early wave','Early down (UNF→0–6 h)','Late up (0–6→6–12 h)','Late down (0–6→6–12 h)']
sel=[]
for s in order:
    for t in q[q.set==s].sort_values('FDR').head(6).GO:
        if t not in sel: sel.append(t)
sub=r[r.GO.isin(sel)&r.set.isin(order)]
names=r.drop_duplicates('GO').set_index('GO').term
ont=r.drop_duplicates('GO').set_index('GO').ontology.map({'biological_process':'BP','molecular_function':'MF','cellular_component':'CC'})
mpl.rcParams.update({'font.family':'DejaVu Sans','font.size':7.5,'axes.linewidth':0.6,'pdf.fonttype':42})
fig,ax=plt.subplots(figsize=(7.2,0.24*len(sel)+1.6))
cmap=mpl.colormaps['Blues']; vmax=9
for yi,t in enumerate(sel):
    ax.axhline(yi,color='#EEEEEE',lw=0.5,zorder=0)
    for xi,s in enumerate(order):
        row=sub[(sub.GO==t)&(sub.set==s)]
        if row.empty: continue
        row=row.iloc[0]
        if row.FDR>=0.05: continue
        v=min(-np.log10(row.FDR),vmax)
        ax.scatter(xi,yi,s=row.k*3.2,c=[cmap(0.3+0.7*v/vmax)],edgecolor='#333',lw=0.4,zorder=3)
ax.set_yticks(range(len(sel))); ax.set_yticklabels([f'{names[t]} ({ont[t]})' for t in sel])
ax.set_xticks(range(len(order))); ax.set_xticklabels([o.replace(' (','\n(') for o in order])
ax.xaxis.tick_top(); ax.set_xlim(-0.5,len(order)-0.5); ax.set_ylim(len(sel)-0.5,-0.5)
for sp in ['right','bottom']: ax.spines[sp].set_visible(False)
# group separators
for x in [1.5,2.5]: ax.axvline(x,color='#BBBBBB',lw=0.6,ls=':')
sm=mpl.cm.ScalarMappable(cmap=mpl.colors.LinearSegmentedColormap.from_list('b',[cmap(0.3),cmap(1.0)]),norm=mpl.colors.Normalize(-np.log10(0.05),vmax))
cb=fig.colorbar(sm,ax=ax,fraction=0.025,pad=0.02); cb.set_label('−log$_{10}$ FDR'); cb.outline.set_linewidth(0.4)
for k in [5,20,50]: ax.scatter([],[],s=k*3.2,c='white',edgecolor='#333',lw=0.4,label=str(k))
ax.legend(title='Genes',frameon=False,loc='upper left',bbox_to_anchor=(1.12,0.45),labelspacing=1.3)
o='/mnt/user-data/outputs/Figure2_GO_MZT_Rhodnius'
fig.savefig(o+'.png',dpi=600,bbox_inches='tight'); fig.savefig(o+'.pdf',bbox_inches='tight')
print(len(sel))
```
