## Supplementary material for "Maternal RNA dynamics and energy-store changes during early embryogenesis in the kissing bug *Rhodnius prolixus*": Data S3 - Analysis code and outputs: go_ora.py

```
import pandas as pd, numpy as np, gzip, re
from goatools.obo_parser import GODag
from scipy.stats import hypergeom
from statsmodels.stats.multitest import multipletests
U='/mnt/user-data/uploads/archiv2--sequences--rhodnius/'
dag=GODag('go-basic.obo',optional_attrs=[],prt=None)
# protein -> gene
p2g={}
with gzip.open(U+'Rpr_RefSeq_GCF_049639745.1/GCF_049639745.1_Rpr_genomic.gtf.gz','rt') as f:
    for l in f:
        if '\tCDS\t' in l:
            g=re.search('gene_id "([^"]+)"',l); p=re.search('protein_id "([^"]+)"',l)
            if g and p: p2g[p.group(1)]=g.group(1)
em=pd.read_csv(U+'results_refseq_noF3/emapper/rpr_refseq_emapper.emapper.annotations',sep='\t',comment=None,skiprows=4,low_memory=False)
em=em[~em['#query'].str.startswith('##')]
g2go={}
for q,gos in zip(em['#query'],em['GOs']):
    if gos=='-' or pd.isna(gos) or q not in p2g: continue
    s=g2go.setdefault('gene-'+p2g[q],set())
    for t in gos.split(','):
        if t in dag:
            s.add(dag[t].id); s.update(dag[t].get_all_parents())
print('genes with GO',len(g2go))
cols=['gene','name','gfold','E','log2fdc','RPKM1','RPKM2']
D=U+'reanalysis_2026/differential_expression/gfold_scenarioB_rrna_depleted/'
a=pd.read_csv(D+'FE0_6h_vs_UNF.gfold',sep='\t',comment='#',header=None,names=cols)
b=pd.read_csv(D+'FE6_12h_vs_FE0_6h.gfold',sep='\t',comment='#',header=None,names=cols)
expr=set(a.gene[(a[['RPKM1','RPKM2']].max(axis=1)>=1)])|set(b.gene[(b[['RPKM1','RPKM2']].max(axis=1)>=1)])
bg=[g for g in expr if g in g2go]; print('background',len(bg))
sets={'Early up (UNF→0–6 h)':set(a.gene[a.gfold>0]),'Early down (UNF→0–6 h)':set(a.gene[a.gfold<0]),
      'Late up (0–6→6–12 h)':set(b.gene[b.gfold>0]),'Late down (0–6→6–12 h)':set(b.gene[b.gfold<0])}
m=a.merge(b,on='gene',suffixes=('_a','_b'))
sets['Transient early wave']=set(m.gene[(m.gfold_a>0)&(m.gfold_b<0)])
term_genes={}
for g in bg:
    for t in g2go[g]: term_genes.setdefault(t,set()).add(g)
terms={t:s for t,s in term_genes.items() if 10<=len(s)<=500}
N=len(bg); rows=[]
for name,S in sets.items():
    S=S&set(bg); n=len(S)
    for t,s in terms.items():
        k=len(S&s)
        if k<3: continue
        p=hypergeom.sf(k-1,N,len(s),n)
        rows.append([name,t,dag[t].name,dag[t].namespace,k,n,len(s),N,p,(k/n)/(len(s)/N),';'.join(sorted(x.replace('gene-','') for x in S&s))])
r=pd.DataFrame(rows,columns=['set','GO','term','ontology','k','n_set','term_size','N_bg','p','fold_enrichment','genes'])
r['FDR']=np.nan
for name in sets:
    i=r.set==name
    if i.any(): r.loc[i,'FDR']=multipletests(r.loc[i,'p'],method='fdr_bh')[1]
r=r.sort_values(['set','p'])
# redundancy reduction: keep term unless a better-ranked kept term shares Jaccard>=0.6 genes
keep=[]
for name,grp in r[r.FDR<0.05].groupby('set',sort=False):
    kept=[]
    for idx,row in grp.iterrows():
        gs=set(row.genes.split(';'))
        if all(len(gs&k)/len(gs|k)<0.6 for k in kept): kept.append(gs); keep.append(idx)
r['nonredundant']=r.index.isin(keep)
r.to_csv('/mnt/user-data/outputs/TableS_GO_enrichment.tsv',sep='\t',index=False)
print(r[r.nonredundant].groupby('set').size())
for name in sets: print(name, len(sets[name]&set(bg)), r[(r.set==name)&r.nonredundant].head(8)[['term','ontology','k','fold_enrichment','FDR']].to_string())
```
