## Supplementary material for "Maternal RNA dynamics and energy-store changes during early embryogenesis in the kissing bug *Rhodnius prolixus*": Data S3 - Analysis code and outputs: pca_FigureS3.py

```
import pandas as pd, numpy as np, matplotlib as mpl
mpl.use('Agg'); import matplotlib.pyplot as plt
A=pd.read_csv('/home/claude/pascual/pca_input_TPM_protein_coding.tsv',sep='\t',index_col=0)
mpl.rcParams.update({'font.family':'DejaVu Sans','font.size':7.5,'axes.linewidth':0.6,'axes.spines.top':False,'axes.spines.right':False,'pdf.fonttype':42})
col={'Ovary':'#7F7F7F','UNF':'#0072B2','0':'#56B4E9','0–6':'#009E73','6–12':'#E69F00','12':'#D55E00','24':'#CC79A7','48':'#882255','F':'#BBBBBB'}
def style(n):
    ds='P' if '(P)' in n else ('X' if 'excluded' in n else 'O')
    if 'Ovary' in n: c=col['Ovary']
    elif 'UNF' in n: c=col['UNF']
    elif '0–6' in n: c=col['0–6']
    elif '6–12' in n: c=col['6–12']
    elif n.startswith('0 h'): c=col['0']
    elif n.startswith('12'): c=col['12']
    elif n.startswith('24'): c=col['24']
    elif n.startswith('48'): c=col['48']
    else: c=col['F']
    mk={'O':'o','P':'s','X':'X'}[ds]
    return c,mk
def pca(X,k=2):
    Xc=X-X.mean(axis=1).values[:,None]
    U,S,Vt=np.linalg.svd(Xc.values,full_matrices=False)
    var=S**2/np.sum(S**2)
    return Vt[:k].T*S[:k], var[:k], U[:,:k], X.mean(axis=1)
def prep(M,ntop=2000):
    L=np.log2(M+1); keep=(M>=1).sum(axis=1)>=2; L=L[keep]
    return L.loc[L.var(axis=1).sort_values(ascending=False).index[:ntop]]
labels={}
def short(n): return n.replace(' (this study)','').replace(' (P)','').replace(' (excluded)','')
fig,ax=plt.subplots(1,3,figsize=(7.4,2.9),gridspec_kw={'wspace':0.45})
# A all libraries
L=prep(A); Y,v,_,_=pca(L)
for i,n in enumerate(L.columns):
    c,m=style(n); ax[0].scatter(Y[i,0],Y[i,1],c=c,marker=m,s=34,edgecolor='k',lw=0.4,zorder=3)
    if 'this study' not in n: ax[0].annotate(short(n),(Y[i,0],Y[i,1]),fontsize=5.5,xytext=(3,2),textcoords='offset points')
ours_i=[i for i,n in enumerate(L.columns) if 'this study' in n]; ax[0].annotate('This study\n(5 libraries)',(Y[ours_i,0].mean(),Y[ours_i,1].mean()),fontsize=5.5,xytext=(8,8),textcoords='offset points')
ax[0].set_xlabel(f'PC1 ({v[0]*100:.0f}%)'); ax[0].set_ylabel(f'PC2 ({v[1]*100:.0f}%)'); ax[0].set_title('All libraries',fontsize=9,loc='left')
# B embryos/eggs without ovary and excluded
keep=[c for c in A.columns if 'excluded' not in c and 'Ovary' not in c]
L=prep(A[keep]); Y,v,_,_=pca(L)
for i,n in enumerate(L.columns):
    c,m=style(n); ax[1].scatter(Y[i,0],Y[i,1],c=c,marker=m,s=34,edgecolor='k',lw=0.4,zorder=3)
    if 'this study' not in n: ax[1].annotate(short(n),(Y[i,0],Y[i,1]),fontsize=5.5,xytext=(3,2) if not n.startswith('24') else (3,6),textcoords='offset points')
ours_i=[i for i,n in enumerate(L.columns) if 'this study' in n]; ax[1].annotate('This study\n(5 libraries)',(Y[ours_i,0].mean(),Y[ours_i,1].mean()),fontsize=5.5,xytext=(8,-14),textcoords='offset points')
ax[1].set_xlabel(f'PC1 ({v[0]*100:.0f}%)'); ax[1].set_ylabel(f'PC2 ({v[1]*100:.0f}%)'); ax[1].set_title('Eggs and embryos',fontsize=9,loc='left')
# C PCA on Pascual SE50 time course (12,24,48) + UNF(P); project ours
ref=['UNF (P)','12 h (P)','24 h (P)','48 h (P)']
L=prep(A[ref]); mu=L.mean(axis=1); Xc=L.sub(mu,axis=0)
U,S,Vt=np.linalg.svd(Xc.values,full_matrices=False); var=S**2/np.sum(S**2)
Yr=Xc.values.T@U[:,:2]
ours=[c for c in A.columns if 'this study' in c]
Yo=(np.log2(A.loc[L.index,ours]+1).sub(mu,axis=0)).values.T@U[:,:2]
# orient PC1 so that 12->48 increases
sgn=np.sign(Yr[3,0]-Yr[1,0]); Yr[:,0]*=sgn; Yo[:,0]*=sgn
ax[2].plot(Yr[1:,0],Yr[1:,1],color='#999',lw=0.8,zorder=1)
for i,n in enumerate(ref):
    c,m=style(n); ax[2].scatter(Yr[i,0],Yr[i,1],c=c,marker=m,s=40,edgecolor='k',lw=0.4,zorder=3); ax[2].annotate(short(n),(Yr[i,0],Yr[i,1]),fontsize=5.5,xytext=(3,3),textcoords='offset points')
for i,n in enumerate(ours):
    c,m=style(n); ax[2].scatter(Yo[i,0],Yo[i,1],c=c,marker=m,s=34,edgecolor='k',lw=0.4,zorder=4)
ax[2].set_xlabel(f'PC1 ({var[0]*100:.0f}%)'); ax[2].set_ylabel(f'PC2 ({var[1]*100:.0f}%)'); ax[2].annotate('This study',(Yo[:,0].mean(),Yo[:,1].mean()),fontsize=5.5,xytext=(-10,8),textcoords='offset points')
ax[2].set_title('Projection onto 12–48 h axis',fontsize=9,loc='left')
from matplotlib.lines import Line2D
h=[Line2D([],[],marker='o',ls='',mfc='w',mec='k',label='This study'),Line2D([],[],marker='s',ls='',mfc='w',mec='k',label='Pascual & Rivera-Pomar 2022'),Line2D([],[],marker='X',ls='',mfc='#BBB',mec='k',label='Excluded F1/F2')]
h+=[Line2D([],[],marker='o',ls='',mfc=col[k],mec='k',label=l) for k,l in [('Ovary','Ovary'),('UNF','Unfertilized'),('0','0 h'),('0–6','0–6 h'),('6–12','6–12 h'),('12','12 h'),('24','24 h'),('48','48 h')]]
fig.legend(handles=h,loc='lower center',ncol=6,frameon=False,fontsize=6.5,bbox_to_anchor=(0.5,-0.2))
for a,l in zip(ax,'ABC'): a.text(-0.25,1.1,l,transform=a.transAxes,fontsize=12,fontweight='bold')
o='/mnt/user-data/outputs/FigureS3_PCA_this_study_Pascual'
fig.savefig(o+'.png',dpi=600,bbox_inches='tight'); fig.savefig(o+'.pdf',bbox_inches='tight')
print('C: ours PC1',Yo[:,0].round(1),' ref',Yr[:,0].round(1))
```
