## Supplementary material for "Maternal RNA dynamics and energy-store changes during early embryogenesis in the kissing bug *Rhodnius prolixus*": Data S3 - Analysis code and outputs: motivos_zga.py

```
#!/usr/bin/env python3
"""
Analise de motivos nos promotores — conjunto ZGA e classes temporais.

  python3 motivos_zga.py

PRECISA
  MEME Suite (sea, streme, tomtom):   conda install -y -c bioconda meme
  statsmodels (para o modelo binomial negativo):  pip install statsmodels
  Base de motivos JASPAR CORE insects em formato MEME. Se nao estiver em
  motivos/jaspar_insects.meme, o script tenta baixar; se falhar, ele diz onde
  colocar o arquivo manualmente.

O QUE ELE FAZ, E POR QUE ASSIM
  1. Extrai promotores: 2 kb a montante do inicio do gene e o nucleo do promotor
     (-500/+100 em relacao ao TSS), respeitando a fita.
  2. Monta controles PAREADOS POR GC, 3 controles por alvo, em faixas de 2,5%.
     Sem esse pareamento qualquer conjunto rico em GC acusa enriquecimento de
     motivos ricos em GC, que foi o erro que essa reanalise desfez.
  3. SEA contra o JASPAR (motivos conhecidos) e STREME (de novo), com Tomtom
     anotando os de novo.
  4. Teste ortogonal: conta k-mers EXATOS (TAGteam CAGGTAR, GAGAG, (GA)4,
     (CT)5, caixa GC) e modela a contagem por binomial negativa ajustando por
     conteudo de GC e log do comprimento. E o teste que decide: o SEA usa
     matrizes de peso e confunde composicao com sitio; o k-mer exato nao.
"""

import os, re, subprocess, sys, urllib.request
import numpy as np
import pandas as pd

import zga_common as Z

DIR = f"{Z.OUT}/motivos"
GENOMA = f"{Z.BASE}/genome_GCF_049639745.1/unpacked/ncbi_dataset/data/GCF_049639745.1/GCF_049639745.1_Rpr_genomic.fna"
JASPAR = f"{DIR}/jaspar_insects.meme"
URLS = ["https://jaspar.elixir.no/download/data/2024/CORE/JASPAR2024_CORE_insects_non-redundant_pfms_meme.txt",
        "https://jaspar.genereg.net/download/data/2022/CORE/JASPAR2022_CORE_insects_non-redundant_pfms_meme.txt"]
KMERS = {"TAGteam (Zelda)": "CAGGTA[AG]", "GAGAG (GAF)": "GAGAG", "(GA)4 (CLAMP)": "GAGAGAGA",
         "(CT)5 (l(3)neo38)": "CTCTCTCTCT", "GC box": "GGGGCGGGG|GGGCGG"}


def falta(p):
    from shutil import which
    return [x for x in p if which(x) is None]


def carregar_genoma():
    seq, nome, buf = {}, None, []
    for l in open(GENOMA):
        if l.startswith(">"):
            if nome: seq[nome] = "".join(buf)
            nome = l[1:].split()[0]; buf = []
        else:
            buf.append(l.strip())
    if nome: seq[nome] = "".join(buf)
    return seq


def limites_dos_genes():
    """Inicio/fim/fita por gene, a partir dos exons (o GTF nao traz linhas gene usaveis)."""
    lim, fita, chrom = {}, {}, {}
    t2g = {}
    for l in open(Z.GTF):
        f = l.split("\t")
        if len(f) < 9: continue
        d = Z._attrs(f[8]); g = Z._gid(d); t = Z._tid(d)
        if f[2] in ("transcript", "mRNA") and t and g: t2g[t] = g
        if f[2] != "exon": continue
        g = g or (t2g.get(t) if t else None)
        if g is None: continue
        a, b = int(f[3]), int(f[4])
        if g in lim: lim[g] = (min(lim[g][0], a), max(lim[g][1], b))
        else: lim[g] = (a, b); fita[g] = f[6]; chrom[g] = f[0]
    return lim, fita, chrom


COMP = str.maketrans("ACGTacgtN", "TGCAtgcaN")


def promotores(genes, seq, lim, fita, chrom, upstream=2000, nucleo=False):
    out = {}
    for g in genes:
        if g not in lim or chrom.get(g) not in seq: continue
        a, b = lim[g]; st = fita[g]; s = seq[chrom[g]]
        if st == "+":
            ini, fim = (a - 500, a + 100) if nucleo else (a - upstream, a)
        else:
            ini, fim = (b - 100, b + 500) if nucleo else (b, b + upstream)
        ini = max(0, ini); fim = min(len(s), fim)
        if fim - ini < 100: continue
        sub = s[ini:fim]
        if st == "-": sub = sub.translate(COMP)[::-1]
        if sub.count("N") > 0.5 * len(sub): continue
        out[g] = sub.upper()
    return out


def gc(s):
    v = s.count("G") + s.count("C")
    return v / max(len(s) - s.count("N"), 1)


def controles_pareados(alvos, universo, promo, razao=3, passo=0.025, semente=7):
    rng = np.random.default_rng(semente)
    gc_u = {g: gc(promo[g]) for g in universo if g in promo}
    faixa = lambda x: int(x / passo)
    pool = {}
    for g, v in gc_u.items(): pool.setdefault(faixa(v), []).append(g)
    escolhidos = []
    for g in alvos:
        if g not in promo: continue
        b = faixa(gc(promo[g]))
        cand = [x for x in pool.get(b, []) if x not in set(alvos)]
        if len(cand) >= razao:
            escolhidos += list(rng.choice(cand, razao, replace=False))
    return sorted(set(escolhidos))


def escrever_fasta(caminho, promo, genes):
    with open(caminho, "w") as fh:
        for g in genes:
            if g in promo: fh.write(f">{g}\n{promo[g]}\n")


def rodar(cmd, log):
    with open(log, "w") as fh:
        return subprocess.run(cmd, stdout=fh, stderr=subprocess.STDOUT).returncode


def nb_glm(alvo, ctrl, promo, padrao, nome):
    import statsmodels.api as sm
    linhas = []
    for grupo, genes in [(1, alvo), (0, ctrl)]:
        for g in genes:
            if g not in promo: continue
            s = promo[g]
            linhas.append(dict(y=len(re.findall(padrao, s)), alvo=grupo,
                               gc=gc(s), loglen=np.log(len(s))))
    D = pd.DataFrame(linhas)
    if D.empty or D.y.sum() == 0:
        return dict(motivo=nome, n_alvo=len(alvo), pct_alvo=np.nan, pct_ctrl=np.nan, P=np.nan)
    X = sm.add_constant(D[["alvo", "gc", "loglen"]])
    try:
        m = sm.GLM(D.y, X, family=sm.families.NegativeBinomial()).fit()
        P = m.pvalues["alvo"]
    except Exception:
        P = np.nan
    a = D[D.alvo == 1]; c = D[D.alvo == 0]
    return dict(motivo=nome, n_alvo=int(a.shape[0]), pct_alvo=100 * (a.y > 0).mean(),
                pct_ctrl=100 * (c.y > 0).mean(), P=P)


def main():
    os.makedirs(DIR, exist_ok=True)
    ausentes = falta(["sea", "streme", "tomtom"])
    if ausentes:
        print(f"AVISO: nao encontrei {', '.join(ausentes)} — instale com: conda install -y -c bioconda meme")
        print("       O script segue e faz a parte de k-mers, que nao depende do MEME.\n")
    if not os.path.exists(JASPAR) and not ausentes:
        for u in URLS:
            try:
                print(f"baixando base de motivos: {u}")
                urllib.request.urlretrieve(u, JASPAR); break
            except Exception as e:
                print(f"  falhou ({e})")
        if not os.path.exists(JASPAR):
            print(f"  Baixe JASPAR CORE insects (formato MEME) e salve em {JASPAR}")

    d = Z.carregar()
    A, zga, mat, stable = d["A"], d["zga"], d["mat"], d["stable"]
    print("\nlendo genoma e coordenadas...")
    seq = carregar_genoma(); lim, fita, chrom = limites_dos_genes()
    universo = [g for g in A.index]
    p2k = promotores(universo, seq, lim, fita, chrom)
    pnc = promotores(universo, seq, lim, fita, chrom, nucleo=True)
    print(f"  promotores de 2 kb: {len(p2k)}   nucleo (-500/+100): {len(pnc)}")

    conjuntos = {"ZGA": sorted(zga), "maternal_decay": sorted(mat)}
    resumo_kmer = []
    for nome, alvo in conjuntos.items():
        for rot, promo in [("2kb", p2k), ("core", pnc)]:
            ctrl = controles_pareados(alvo, sorted(stable), promo)
            fa_a, fa_c = f"{DIR}/{nome}_{rot}_alvo.fa", f"{DIR}/{nome}_{rot}_ctrl.fa"
            escrever_fasta(fa_a, promo, alvo); escrever_fasta(fa_c, promo, ctrl)
            ga = np.mean([gc(promo[g]) for g in alvo if g in promo])
            gc_ = np.mean([gc(promo[g]) for g in ctrl if g in promo])
            print(f"\n{nome} {rot}: {sum(g in promo for g in alvo)} alvos, {len(ctrl)} controles "
                  f"(GC medio {ga:.3f} vs {gc_:.3f})")
            if not ausentes and os.path.exists(JASPAR):
                rodar(["sea", "--p", fa_a, "--n", fa_c, "--m", JASPAR, "--text", "--thresh", "5000",
                       "--o", f"{DIR}/sea_{nome}_{rot}"], f"{DIR}/sea_{nome}_{rot}.log")
                rodar(["streme", "--p", fa_a, "--n", fa_c, "--dna", "--minw", "6", "--maxw", "15",
                       "--oc", f"{DIR}/streme_{nome}_{rot}"], f"{DIR}/streme_{nome}_{rot}.log")
                mf = f"{DIR}/streme_{nome}_{rot}/streme.txt"
                if os.path.exists(mf):
                    rodar(["tomtom", "-no-ssc", "-oc", f"{DIR}/tomtom_{nome}_{rot}", "-verbosity", "1",
                           "-min-overlap", "5", "-dist", "pearson", "-thresh", "0.05", mf, JASPAR],
                          f"{DIR}/tomtom_{nome}_{rot}.log")
            for rotk, pad in KMERS.items():
                r = nb_glm(alvo, ctrl, promo, pad, rotk)
                r.update(conjunto=nome, regiao=rot); resumo_kmer.append(r)

    K = pd.DataFrame(resumo_kmer)
    if K.P.notna().any():
        from scipy import stats
        m = K.P.notna()
        ordem = K.loc[m, "P"].sort_values()
        q = (ordem.values * len(ordem) / np.arange(1, len(ordem) + 1))
        q = np.minimum.accumulate(q[::-1])[::-1]
        K.loc[ordem.index, "q"] = np.clip(q, 0, 1)
    K = K[["conjunto", "regiao", "motivo", "n_alvo", "pct_alvo", "pct_ctrl", "P", "q"]]
    K.to_csv(f"{DIR}/kmer_nb_glm.tsv", sep="\t", index=False)
    print("\n=== k-mers exatos, binomial negativa ajustada por GC e comprimento ===")
    print(K.round(4).to_string(index=False))
    print(f"\nTabela: {DIR}/kmer_nb_glm.tsv")
    print(f"Saidas do MEME em: {DIR}/")


if __name__ == "__main__":
    main()
```
