## Supplementary material for "Maternal RNA dynamics and energy-store changes during early embryogenesis in the kissing bug *Rhodnius prolixus*": Data S3 - Analysis code and outputs: nascent_intron_exon.sh

```
#!/usr/bin/env bash
# ============================================================================
# Nascent-transcription proxy (intron/exon read ratio) for the Rhodnius MZT data
# Irimia-style: Campo-Bes et al. 2026 bioRxiv (doi:10.64898/2026.04.16.718233)
# Run on the local machine where the STAR BAMs live. Takes ~15–30 min.
#   bash nascent_intron_exon.sh
# Requirements: featureCounts (subread) and python3 with pandas/numpy/scipy/matplotlib.
# If featureCounts is missing:  conda create -y -n nascent -c bioconda -c conda-forge subread pandas scipy matplotlib && conda activate nascent
# ============================================================================
set -euo pipefail
BASE=/media/rodrigonunes/archiv2/sequences/rhodnius/reanalysis_2026
GTF=$BASE/genome_GCF_049639745.1/annotation.gtf
BAMDIR=$BASE/star_alignments_rrna_depleted
TRAJ=$BASE/figures_manuscript/TableS_Figure1_DEG_trajectories.tsv
OUT=$BASE/nascent_intron_exon
THREADS=${THREADS:-8}
mkdir -p "$OUT"; cd "$OUT"

SAMPLES=(onf5 onf6 E9 D E)          # UNF, UNF, FE 0–6 h, FE 6–12 h, FE 6–12 h
BAMS=(); for s in "${SAMPLES[@]}"; do BAMS+=("$BAMDIR/$s.Aligned.sortedByCoord.out.bam"); done

echo "[1/3] Building exon and intron SAF annotations"
python3 - "$GTF" <<'PY'
import sys, re, collections
G=lambda g: g if g.startswith('gene-') else 'gene-'+g
TX=lambda t: re.sub(r'\.\d+$','',t.split('|')[0].replace('rna-',''))
gtf=sys.argv[1]
ex=collections.defaultdict(list); gene={}
for l in open(gtf):
    if l.startswith('#'): continue
    f=l.rstrip('\n').split('\t')
    if len(f)<9: continue
    gid=re.search('gene_id "([^"]+)"',f[8])
    if not gid: continue
    g=gid.group(1)
    if f[2]=='exon': ex[g].append((f[0],int(f[3]),int(f[4]),f[6]))
    elif f[2]=='gene': gene[g]=(f[0],int(f[3]),int(f[4]),f[6])
def merge(iv):
    iv=sorted(iv); out=[list(iv[0])]
    for s,e in iv[1:]:
        if s<=out[-1][1]+1: out[-1][1]=max(out[-1][1],e)
        else: out.append([s,e])
    return out
# all exons genome-wide (any gene) are masked from introns to avoid overlapping-gene artefacts
allex=collections.defaultdict(list)
for g,xs in ex.items():
    for c,s,e,st in xs: allex[c].append((s,e))
allex={c:merge(v) for c,v in allex.items()}
import bisect
starts={c:[s for s,_ in v] for c,v in allex.items()}
with open('exons.saf','w') as E, open('introns.saf','w') as I:
    E.write('GeneID\tChr\tStart\tEnd\tStrand\n'); I.write('GeneID\tChr\tStart\tEnd\tStrand\n')
    for g,xs in ex.items():
        c=xs[0][0]; st=xs[0][3]
        m=merge([(s,e) for _,s,e,_ in xs])
        for s,e in m: E.write(f'{G(g)}\t{c}\t{s}\t{e}\t{st}\n')
        for (s1,e1),(s2,e2) in zip(m[:-1],m[1:]):
            a,b=e1+1,s2-1
            if b-a<50: continue
            # subtract any exon from any gene
            segs=[[a,b]]
            i=max(0,bisect.bisect_right(starts[c],b)-1)
            j=i
            while j>=0 and allex[c][j][1]>=a:
                xs_,xe_=allex[c][j]; new=[]
                for sa,sb in segs:
                    if xe_<sa or xs_>sb: new.append([sa,sb]); continue
                    if xs_>sa: new.append([sa,xs_-1])
                    if xe_<sb: new.append([xe_+1,sb])
                segs=new; j-=1
            for sa,sb in segs:
                if sb-sa>=30: I.write(f'{G(g)}\t{c}\t{sa}\t{sb}\t{st}\n')
PY

echo "[2/3] Counting reads (unstranded, single-end, primary unique alignments)"
featureCounts -T $THREADS -F SAF -a exons.saf   -s 0 -Q 10 --primary -o exon_counts.txt   "${BAMS[@]}"
featureCounts -T $THREADS -F SAF -a introns.saf -s 0 -Q 10 --primary -o intron_counts.txt "${BAMS[@]}"

echo "[3/3] Intron/exon ratios, statistics and figure"
python3 - "$TRAJ" <<'PY'
import sys, pandas as pd, numpy as np, matplotlib
G=lambda g: g if g.startswith('gene-') else 'gene-'+g
TX=lambda t: re.sub(r'\.\d+$','',t.split('|')[0].replace('rna-',''))
matplotlib.use('Agg'); import matplotlib.pyplot as plt
from scipy.stats import wilcoxon, mannwhitneyu
S=['onf5','onf6','E9','D','E']
def load(f):
    d=pd.read_csv(f,sep='\t',comment='#',index_col=0)
    L=d['Length']; c=d.iloc[:,5:]; c.columns=S; return c,L
Ec,EL=load('exon_counts.txt'); Ic,IL=load('intron_counts.txt')
# global intronic fraction per library (length-independent sanity check)
glob=pd.DataFrame({'exon_reads':Ec.sum(),'intron_reads':Ic.sum()}); glob['intron_fraction']=glob.intron_reads/(glob.intron_reads+glob.exon_reads)
glob.to_csv('global_intron_fraction.tsv',sep='\t'); print(glob)
# per-gene density ratio (reads per kb intron / reads per kb exon)
g=Ec.index.intersection(Ic.index)
Ed=Ec.loc[g].div(EL[g]/1e3,axis=0); Id=Ic.loc[g].div(IL[g]/1e3,axis=0)
R=pd.DataFrame({'UNF':(Id[['onf5','onf6']].sum(1)+0.5)/(Ed[['onf5','onf6']].sum(1)+0.5),
                'FE_0_6h':(Id['E9']+0.5)/(Ed['E9']+0.5),
                'FE_6_12h':(Id[['D','E']].sum(1)+0.5)/(Ed[['D','E']].sum(1)+0.5)})
keep=(Ec.loc[g].min(1)>=50)&(IL[g]>=500)          # Irimia-like expression filter
R=R[keep]
R['dIE_early']=np.log2(R.FE_0_6h/R.UNF); R['dIE_late']=np.log2(R.FE_6_12h/R.FE_0_6h)
t=pd.read_csv(sys.argv[1],sep='\t').set_index('gene')
R=R.join(t['trajectory'],how='left').fillna({'trajectory':'nn'})
lab={'nn':'Non-DEG','Un':'Early up (sustained)','UD':'Transient early wave','nU':'Late up','Dn':'Early down','nD':'Late down','DU':'Transient depletion'}
R['class']=R.trajectory.map(lab)
R.to_csv('per_gene_intron_exon_ratio.tsv',sep='\t')
# candidate nascent genes: intron/exon rises ≥4x with UNF I/E ≤0.05
cand=R[(R.UNF<=0.05)&((R.dIE_early>=2)|(np.log2(R.FE_6_12h/R.UNF)>=2))]
cand.to_csv('candidate_nascent_genes.tsv',sep='\t')
rows=[]
ctl=R[R['class']=='Non-DEG']
for c in lab.values():
    x=R[R['class']==c]
    if len(x)<5: continue
    rows.append([c,len(x),x.dIE_early.median(),mannwhitneyu(x.dIE_early,ctl.dIE_early).pvalue,x.dIE_late.median(),mannwhitneyu(x.dIE_late,ctl.dIE_late).pvalue])
st=pd.DataFrame(rows,columns=['class','n','median_log2_IE_change_UNF_to_0_6h','p_vs_nonDEG_early','median_log2_IE_change_0_6_to_6_12h','p_vs_nonDEG_late'])
st.to_csv('intron_exon_by_class.tsv',sep='\t',index=False); print(st.to_string()); print('candidate nascent genes:',len(cand))
fig,ax=plt.subplots(1,3,figsize=(9,3.2))
ax[0].bar(range(5),glob.intron_fraction*100,color=['#999','#999','#009E73','#D55E00','#D55E00']); ax[0].set_xticks(range(5)); ax[0].set_xticklabels(S); ax[0].set_ylabel('% intronic reads'); ax[0].set_title('Global intronic fraction')
order=[c for c in lab.values() if c in st['class'].values]
for k,(col,tt) in enumerate([('dIE_early','UNF → 0–6 h'),('dIE_late','0–6 h → 6–12 h')]):
    ax[k+1].boxplot([R[R['class']==c][col] for c in order],showfliers=False)
    ax[k+1].axhline(0,color='k',lw=0.5); ax[k+1].set_xticks(range(1,len(order)+1)); ax[k+1].set_xticklabels(order,rotation=45,ha='right',fontsize=7)
    ax[k+1].set_ylabel('log2 Δ intron/exon'); ax[k+1].set_title(tt)
plt.tight_layout(); plt.savefig('FigureS_intron_exon_ratio.png',dpi=300); plt.savefig('FigureS_intron_exon_ratio.pdf')
PY
echo "Done. Results in $OUT (global_intron_fraction.tsv, intron_exon_by_class.tsv, candidate_nascent_genes.tsv, FigureS_intron_exon_ratio.png)"
```
