## Supplementary material for "Maternal RNA dynamics and energy-store changes during early embryogenesis in the kissing bug *Rhodnius prolixus*": Data S3 - Analysis code and outputs: pascual2022_intron_exon.sh

```
#!/usr/bin/env bash
# ============================================================================
# Nascent transcription at ZGA in Pascual et al. 2022 (PRJNA694974) – intronic signal
# Rhodnius prolixus 12, 24, 48 h (single-end 50 nt, unstranded) + UNF/0 h (R1 only)
# Approach: Salmon against spliced transcripts + intronic segments (exon-masked),
# ZGA genes defined as in the manuscript, expression-matched permutation test.
# Usage:  THREADS=8 bash pascual2022_intron_exon.sh
# Needs (conda):  conda create -y -n ie -c bioconda -c conda-forge salmon fastp bwa samtools pandas numpy scipy matplotlib && conda activate ie
# ============================================================================
set -euo pipefail
export LC_ALL=C LANG=C
BASE=/media/rodrigonunes/archiv2/sequences/rhodnius/reanalysis_2026
GENOME=$BASE/genome_GCF_049639745.1/unpacked/ncbi_dataset/data/GCF_049639745.1/GCF_049639745.1_Rpr_genomic.fna
GTF=$BASE/genome_GCF_049639745.1/annotation.gtf
RNA=$BASE/genome_GCF_049639745.1/unpacked/ncbi_dataset/data/GCF_049639745.1/rna.fna
# Quantificacao deste estudo. O salmon_quant original foi rodado nos FASTQ
# trimados ANTES da deplecao de rRNA (13,9% a 50,1% do TPM em rRNA, desigual
# entre bibliotecas). Preferir salmon_quant_clean quando existir.
if [ -s "$BASE/salmon_quant_clean/onf5/quant.sf" ]; then
  OURQ=$BASE/salmon_quant_clean
  echo "  usando quantificacao depletada de rRNA: $OURQ"
else
  OURQ=$BASE/salmon_quant
  echo "  AVISO: usando $OURQ, que contem rRNA residual (13,9% a 50,1% do TPM)."
  echo "         Rode antes: THREADS=8 bash quantificar_limpo.sh"
fi
RRNA=$BASE/rrna_depletion/ref/depletion_reference.fasta   # same curated rRNA reference used for this study
OUT=$BASE/pascual2022_intron_exon
THREADS=${THREADS:-8}
mkdir -p "$OUT"/fastq; cd "$OUT"

echo "[1/5] Download and trim (R1, 50 nt)"
declare -A RUN=([UNF]=SRR146/077/SRR14606477/SRR14606477_1 [h0]=SRR146/076/SRR14606476/SRR14606476_1 [h12]=SRR146/075/SRR14606475/SRR14606475 [h24]=SRR146/074/SRR14606474/SRR14606474 [h48]=SRR146/073/SRR14606473/SRR14606473)
for s in UNF h0 h12 h24 h48; do
  [ -s fastq/$s.trim.fq.gz ] && continue
  wget -q -c -O fastq/$s.raw.fq.gz https://ftp.sra.ebi.ac.uk/vol1/fastq/${RUN[$s]}.fastq.gz
  fastp -i fastq/$s.raw.fq.gz -o fastq/$s.trim.fq.gz --max_len1 50 -l 30 -w $THREADS -j fastq/$s.json -h /dev/null
  rm fastq/$s.raw.fq.gz
done

echo "[1b/5] rRNA depletion (same curated reference and BWA-MEM procedure used for this study)"
if [ ! -s "$RRNA" ]; then
  echo "  rRNA reference not found at $RRNA - skipping depletion (results will not be comparable to this study)"
  for s in UNF h0 h12 h24 h48; do [ -s fastq/$s.clean.fq.gz ] || ln -sf $s.trim.fq.gz fastq/$s.clean.fq.gz; done
else
  [ -s "$RRNA.bwt" ] || bwa index "$RRNA"
  : > rrna_depletion_summary.tsv
  printf '%s\n' 'sample	total_reads	rRNA_reads	pct_rRNA	clean_reads' >> rrna_depletion_summary.tsv
  for s in UNF h0 h12 h24 h48; do
    if [ ! -s fastq/$s.clean.fq.gz ]; then
      echo "  depleting $s"
      bwa mem -t $THREADS "$RRNA" fastq/$s.trim.fq.gz 2> logs_bwa_$s.log \
        | samtools view -@ $THREADS -b -f 4 - \
        | samtools sort -@ $THREADS -n -o $s.unmapped.bam -
      samtools fastq $s.unmapped.bam 2>> logs_bwa_$s.log | gzip > fastq/$s.clean.fq.gz
      rm -f $s.unmapped.bam
    fi
    nt=$(( $(zcat fastq/$s.trim.fq.gz | wc -l) / 4 ))
    nc=$(( $(zcat fastq/$s.clean.fq.gz | wc -l) / 4 ))
    nr=$(( nt - nc ))
    awk -v s="$s" -v t="$nt" -v r="$nr" -v c="$nc" 'BEGIN{printf "%s\t%d\t%d\t%.2f\t%d\n",s,t,r,(t>0?100*r/t:0),c}' >> rrna_depletion_summary.tsv
  done
  echo "  rRNA content per library:"; cat rrna_depletion_summary.tsv
fi

echo "[2/5] Spliced-only quantification (to define ZGA genes)"
[ -d idx_tx ] || salmon index -t "$RNA" -i idx_tx -p $THREADS
for s in UNF h0 h12 h24 h48; do [ -s qtx_$s/quant.sf ] || salmon quant -i idx_tx -l A -r fastq/$s.clean.fq.gz -p $THREADS --validateMappings -o qtx_$s; done

echo "[3/5] Intronic segments (exon-masked, >=100 nt) for expressed genes"
python3 - "$GTF" "$GENOME" <<'PY'
import sys,re,collections,bisect,pandas as pd
G=lambda g: g if g.startswith('gene-') else 'gene-'+g
TX=lambda t: re.sub(r'\.\d+$','',t.split('|')[0].replace('rna-',''))
ATTR=re.compile(r'(\w+)[= ]"?([^";]+)"?')
def A(a):
    d={}
    for m in ATTR.finditer(a): d.setdefault(m.group(1),m.group(2).strip())
    return d
def gid(d):
    for k in ('gene_id','geneID','gene','Parent','locus_tag'):
        if k in d: return G(d[k].split(':')[-1])
    return None
def tid(d):
    for k in ('transcript_id','Parent','ID'):
        if k in d: return TX(d[k].split(':')[-1])
    return None
nskip=0
gtf,genome=sys.argv[1:3]
t2g={}; ex=collections.defaultdict(list)
for l in open(gtf):
    f=l.split('\t')
    if len(f)<9: continue
    if f[2] in ('transcript','mRNA'):
        d=A(f[8]); t,g=tid(d),gid(d)
        if t and g: t2g[t]=g
    if f[2]=='exon':
        d=A(f[8]); g=gid(d)
        if g is None:
            t=tid(d); g=t2g.get(t) if t else None
        if g is None: nskip+=1; continue
        ex[g].append((f[0],int(f[3]),int(f[4]),f[6]))
if nskip: sys.stderr.write('warning: %d exon lines without a usable gene identifier were skipped\n'%nskip)
tpm={}
for s in ['UNF','h12','h24','h48']:
    q=pd.read_csv(f'qtx_{s}/quant.sf',sep='\t',index_col=0); tpm[s]=q.TPM.groupby(q.index.map(lambda x:t2g.get(TX(x)))).sum()
T=pd.DataFrame(tpm).fillna(0); T.to_csv('pascual_gene_TPM.tsv',sep='\t')
expr=set(T.index[T.max(axis=1)>=1])
def merge(iv):
    iv=sorted(iv); o=[list(iv[0])]
    for s,e in iv[1:]:
        if s<=o[-1][1]+1: o[-1][1]=max(o[-1][1],e)
        else: o.append([s,e])
    return o
allex=collections.defaultdict(list)
for g,xs in ex.items():
    for c,s,e,st in xs: allex[c].append((s,e))
allex={c:merge(v) for c,v in allex.items()}; starts={c:[s for s,_ in v] for c,v in allex.items()}
seq={}; name=None; buf=[]
for l in open(genome):
    if l.startswith('>'):
        if name: seq[name]=''.join(buf)
        name=l[1:].split()[0]; buf=[]
    else: buf.append(l.strip())
seq[name]=''.join(buf)
comp=str.maketrans('ACGTNacgtn','TGCANtgcan')
with open('introns.fa','w') as o:
    for g,xs in ex.items():
        if g not in expr: continue
        c=xs[0][0]; st=xs[0][3]; m=merge([(s,e) for _,s,e,_ in xs]); k=0
        for (s1,e1),(s2,e2) in zip(m[:-1],m[1:]):
            a,b=e1+1,s2-1
            if b-a<100: continue
            segs=[[a,b]]; j=max(0,bisect.bisect_right(starts[c],b)-1)
            while j>=0 and allex[c][j][1]>=a:
                xs_,xe_=allex[c][j]; new=[]
                for sa,sb in segs:
                    if xe_<sa or xs_>sb: new.append([sa,sb]); continue
                    if xs_>sa: new.append([sa,xs_-1])
                    if xe_<sb: new.append([xe_+1,sb])
                segs=new; j-=1
            for sa,sb in segs:
                if sb-sa>=100:
                    s_=seq[c][sa-1:sb]
                    if st=='-': s_=s_.translate(comp)[::-1]
                    o.write(f'>{g}__I{k}\n{s_}\n'); k+=1
PY
cut -d' ' -f1 "$RNA" > tx.fa; cat tx.fa introns.fa > spliced_intron.fa

echo "[4/5] Spliced + intronic quantification"
[ -d idx_ie ] || salmon index -t spliced_intron.fa -i idx_ie -k 25 -p $THREADS
for s in UNF h0 h12 h24 h48; do [ -s qie_$s/quant.sf ] || salmon quant -i idx_ie -l A -r fastq/$s.clean.fq.gz -p $THREADS --validateMappings -o qie_$s; done

echo "[5/5] ZGA gene sets, intronic signal, permutation test, figure"
python3 - "$GTF" "$OURQ" <<'PY'
import sys,re,collections,pandas as pd,numpy as np,matplotlib
G=lambda g: g if g.startswith('gene-') else 'gene-'+g
TX=lambda t: re.sub(r'\.\d+$','',t.split('|')[0].replace('rna-',''))
ATTR=re.compile(r'(\w+)[= ]"?([^";]+)"?')
def A(a):
    d={}
    for m in ATTR.finditer(a): d.setdefault(m.group(1),m.group(2).strip())
    return d
def gid(d):
    for k in ('gene_id','geneID','gene','Parent','locus_tag'):
        if k in d: return G(d[k].split(':')[-1])
    return None
def tid(d):
    for k in ('transcript_id','Parent','ID'):
        if k in d: return TX(d[k].split(':')[-1])
    return None
nskip=0
matplotlib.use('Agg'); import matplotlib.pyplot as plt
gtf,ourq=sys.argv[1:3]
t2g={}; ex=collections.defaultdict(list); bio={}
for l in open(gtf):
    f=l.split('\t')
    if len(f)<9: continue
    if f[2] in ('transcript','mRNA'):
        d=A(f[8]); t,g=tid(d),gid(d)
        if t and g: t2g[t]=g
    if f[2]=='exon':
        d=A(f[8]); g=gid(d)
        if g is None:
            t=tid(d); g=t2g.get(t) if t else None
        if g is None: nskip+=1; continue
        ex[g].append((int(f[3]),int(f[4])))
    if f[2]=='gene':
        d=A(f[8]); g=gid(d)
        if g is not None: bio[g]=d.get('gene_biotype',d.get('gene_type','NA'))
def mlen(iv):
    iv=sorted(iv); tot=0; cs,ce=iv[0]
    for s,e in iv[1:]:
        if s<=ce+1: ce=max(ce,e)
        else: tot+=ce-cs+1; cs,ce=s,e
    return tot+ce-cs+1
exlen=pd.Series({g:mlen(v) for g,v in ex.items()})
T=pd.read_csv('pascual_gene_TPM.tsv',sep='\t',index_col=0)
ours={}
for s in ['onf5','onf6','E9','D','E']:
    q=pd.read_csv(f'{ourq}/{s}/quant.sf',sep='\t',index_col=0)
    ours[s]=q.TPM.groupby(q.index.map(lambda x:t2g.get(TX(x)))).sum()
O=pd.DataFrame(ours).fillna(0)
O=O[[str(i).startswith('gene-') for i in O.index]]
sys.stderr.write('genes quantified: Pascual %d, this study %d\n'%(len(T),len(O)))
A=T.join(pd.DataFrame({'our_UNF':O[['onf5','onf6']].mean(axis=1),'our_0_6':O.E9,'our_6_12':O[['D','E']].mean(axis=1)}),how='inner')
sys.stderr.write('genes shared by both datasets: %d\n'%len(A))
if len(A)==0:
    sys.exit('ERROR: the two datasets share no gene IDs. The transcript names in %s/*/quant.sf do not map to the GTF. '
             'Check the first column of one quant.sf against transcript_id in the GTF.'%ourq)
# protein-coding genes: prefer gene_biotype, fall back to RefSeq transcript prefixes
pc_bio={g for g,b in bio.items() if b=='protein_coding'}
pc_tx={g for t,g in t2g.items() if t.startswith(('XM_','NM_'))}
if len(pc_bio)>=1000: pc,src=pc_bio,'gene_biotype in the GTF'
elif len(pc_tx)>=1000: pc,src=pc_tx,'RefSeq XM_/NM_ transcript prefixes'
else: pc,src=None,'none - keeping all genes'
sys.stderr.write('protein-coding genes: %s (%s)\n'%(len(pc) if pc else 'not determined',src))
if pc: A=A[[g in pc for g in A.index]]
sys.stderr.write('protein-coding genes shared by both datasets: %d\n'%len(A))
# Put both datasets on the same basis. This study's index also contains StringTie (MSTRG)
# transcripts, which absorb a variable share of the TPM budget per library (E9 loses ~48%
# vs ~19% for the others), so raw per-gene TPM is not comparable across our own libraries,
# let alone with Pascual. Renormalize every library over the shared protein-coding genes.
_c=['UNF','h12','h24','h48','our_UNF','our_0_6','our_6_12']
sys.stderr.write('TPM captured on shared protein-coding genes before renormalization: %s\n'
                 %', '.join('%s %.0f%%'%(k,v/1e4) for k,v in A[_c].sum().items()))
A[_c]=A[_c].div(A[_c].sum(axis=0),axis=1)*1e6
A.to_csv('combined_TPM_renormalized.tsv',sep='\t')
pre=A[['h12','our_UNF','our_0_6','our_6_12']].max(1); lfc=np.log2((A.h48+1)/(A.h12+1))
sharp=A.index[(pre<1)&(A.h48>=10)]
grad=A.index[(pre>=1)&(lfc>=2)&(A.h48>=10)&(A[['our_UNF','our_0_6','our_6_12']].max(1)<A.h48/4)]
zga=set(sharp)|set(grad); stable=set(A.index[(A.our_UNF>=10)&(lfc.abs()<0.5)]); mat=set(A.index[(A.our_UNF>=10)&(A.h12>=10)&(lfc<=-1)])
print('ZGA',len(zga),'(sharp',len(sharp),') stable',len(stable),'maternal decay',len(mat))
for _n,_v in [('zga',zga),('sharp',set(sharp)),('stable',stable),('mat',mat)]:
    open(f'set_{_n}.txt','w').write('\n'.join(sorted(_v)))
if not zga or not stable:
    sys.exit('ERROR: gene sets are empty. Diagnostics: %d genes shared, our_UNF max %.1f, h48 max %.1f. '
             'Most likely the quantifications of this study (%s) are on a different annotation than the GTF.'
             %(len(A),A.our_UNF.max() if len(A) else 0,A.h48.max() if len(A) else 0,ourq))
E_,I_={},{}
for s in ['UNF','h0','h12','h24','h48']:
    q=pd.read_csv(f'qie_{s}/quant.sf',sep='\t',index_col=0); isI=q.index.str.contains('__I')
    I_[s]=q[isI].NumReads.groupby(q[isI].index.str.split('__I').str[0]).sum()
    E_[s]=q[~isI].NumReads.groupby(q[~isI].index.map(lambda x:t2g.get(TX(x)))).sum()
    if s=='h12':
        ilen=q[isI].Length.groupby(q[isI].index.str.split('__I').str[0]).sum()
        ilen.to_csv('intron_length_per_gene.tsv',sep='\t',header=['intron_length'])
E=pd.DataFrame(E_).fillna(0); I=pd.DataFrame(I_).reindex(E.index).fillna(0); tot=E.sum()+I.sum()
print('global % intronic reads:\n',(100*I.sum()/tot).round(3))
g=E.index.intersection(ilen.index); g=g[ilen[g]>=500]
Ir=I.loc[g].div(ilen[g]/1e3,axis=0).div(tot/1e6,axis=1)
cls={'Stable':[x for x in stable if x in g],'Maternal decay':[x for x in mat if x in g],'ZGA':[x for x in zga if x in g]}
R=pd.DataFrame({k:Ir.loc[v,['h12','h24','h48']].mean() for k,v in cls.items()}).T; R['n']=[len(v) for v in cls.values()]
print('mean intronic RPKM:\n',R.round(4)); R.to_csv('intronic_RPKM_by_class.tsv',sep='\t')
rng=np.random.default_rng(7); bins=pd.qcut(np.log10(E.loc[g,'h48']+1),20,labels=False,duplicates='drop')
z=cls['ZGA']; nz=[x for x in g if x not in zga]; zb=bins[z].value_counts()
fold=lambda ids:(Ir.loc[ids,'h48'].mean()+1e-4)/(Ir.loc[ids,'h12'].mean()+1e-4)
obs=fold(z); nb=pd.Series(bins[nz]); null=[]
for i in range(2000):
    ids=[]
    for b,n in zb.items(): ids+=list(rng.choice(nb.index[nb==b],n,replace=True))
    null.append(fold(ids))
p=(np.sum(np.array(null)>=obs)+1)/2001
print(f'ZGA intronic fold 48/12 = {obs:.2f}; matched null median {np.median(null):.2f}; P = {p:.4f}')
pd.DataFrame({'intronic_reads_'+s:I.loc[g,s] for s in I.columns}).join(pd.DataFrame({'exonic_reads_'+s:E.loc[g,s] for s in E.columns})).assign(ZGA=lambda d:d.index.isin(zga)).to_csv('per_gene_intron_exon.tsv',sep='\t')
fig,ax=plt.subplots(1,2,figsize=(7,2.8))
for k,c in zip(R.index,['#9AA0A6','#0072B2','#D55E00']): ax[0].plot([12,24,48],R.loc[k,['h12','h24','h48']],'-o',color=c,label=f'{k} (n={int(R.loc[k,"n"])})')
ax[0].set_yscale('log'); ax[0].legend(frameon=False,fontsize=7); ax[0].set_xlabel('Hours after laying'); ax[0].set_ylabel('Mean intronic RPKM')
ax[1].hist(np.log2(null),bins=40,color='#BFC4CA'); ax[1].axvline(np.log2(obs),color='#D55E00',lw=2); ax[1].set_xlabel('log2 intronic fold 48 h/12 h'); ax[1].set_title(f'P = {p:.4f}')
plt.tight_layout(); plt.savefig('FigureS2_intronic_signal_ZGA.png',dpi=300)
PY
echo "Done: $OUT"
```
