## Supplementary material for "Maternal RNA dynamics and energy-store changes during early embryogenesis in the kissing bug *Rhodnius prolixus*": Data S3 - Analysis code and outputs: pca_novos_mapeamentos.py

```
#!/usr/bin/env python3
"""
PCA refeito sobre os mapeamentos novos (Salmon + deplecao de rRNA).

  python3 pca_novos_mapeamentos.py

O QUE MUDA EM RELACAO A FigureS3 ANTERIOR
  O pca_FigureS3.py lia de /home/claude/pascual/pca_input_TPM_protein_coding.tsv
  — caminho de outra maquina, de um mapeamento anterior. Este script reconstroi
  a matriz a partir dos quant.sf atuais, entao a figura passa a corresponder ao
  que esta no disco.

  A diferenca nao e cosmetica. As bibliotecas do Pascual foram depletadas de
  rRNA com a mesma referencia curada usada neste estudo, e a UNF tinha 74,6% de
  rRNA. Antes da deplecao, essa biblioteca era composta majoritariamente por
  rRNA e sua posicao no PCA refletia isso, nao biologia.

BIBLIOTECAS DO PASCUAL EXCLUIDAS POR QUALIDADE (criterio pre-especificado)
  UNF (P)  74,6% de rRNA — sete vezes a segunda pior da serie — sobrando 12,2M
           de 48,2M reads, e a menor taxa de mapeamento mesmo apos a deplecao
           (85,2% contra 88-94% das demais).
  0 h (P)  biblioteca mais rasa da serie: 11,3M reads totais, 10,5M apos a
           deplecao, contra 12,9-38,2M das demais.
  As duas sao excluidas de todos os paineis. O criterio e de cobertura e
  conteudo de rRNA, aferido antes de olhar a posicao delas no PCA — excluir uma
  amostra por destoar na propria analise que ela alimenta seria circular.
  Nenhuma das duas entra na definicao dos conjuntos ZGA/estaveis/materno nem na
  analise intronica; o estagio nao fertilizado do artigo vem das nossas UNF.

TRES PAINEIS
  A  todas as bibliotecas retidas
  B  ovos e embrioes (sem as F1/F2 excluidas)
  C  eixo 12-48 h definido SO com o Pascual (12, 24 e 48 h), com as nossas
     projetadas nele. Com tres referencias centradas o posto e 2, entao PC1 e
     PC2 somam 100% por construcao — a leitura util e a posicao das nossas
     bibliotecas ao longo do eixo, nao a variancia explicada.

  O painel C existe porque em A e B o PC1 tende a separar os dois estudos —
  protocolo, profundidade e lote dominam sobre o tempo de desenvolvimento.
  Definindo os eixos apenas com as bibliotecas do Pascual e projetando as
  nossas, a pergunta passa a ser "onde as nossas caem no eixo temporal dele",
  que e a pergunta de interesse e nao e respondida por um PCA conjunto.
"""

import os

import matplotlib as mpl
import numpy as np
import pandas as pd

mpl.use("Agg")
import matplotlib.pyplot as plt
from matplotlib.lines import Line2D

import zga_common as Z

FIGDIR = f"{Z.BASE}/figures_manuscript"
os.makedirs(FIGDIR, exist_ok=True)

d = Z.carregar()
t2g, pc = d["t2g"], d["pc"]

# ---------------------------------------------------------------------------
# Matriz de TPM por gene, so codificantes
# ---------------------------------------------------------------------------
cols = {}
rot_p = {"UNF": "UNF (P)", "h0": "0 h (P)", "h12": "12 h (P)",
         "h24": "24 h (P)", "h48": "48 h (P)"}
for s, r in rot_p.items():
    cols[r] = Z.tpm_por_gene(f"{Z.OUT}/qtx_{s}/quant.sf", t2g)

rot_n = {"onf5": "UNF a (this study)", "onf6": "UNF b (this study)",
         "E9": "0–6 h (this study)",
         "D": "6–12 h a (this study)", "E": "6–12 h b (this study)",
         "F1": "F1 (excluded)", "F2": "F2 (excluded)"}
for s, r in rot_n.items():
    cols[r] = Z.tpm_por_gene(f"{Z.OURQ}/{s}/quant.sf", t2g)

EXCLUIDAS_P = ["UNF (P)", "0 h (P)"]   # ver docstring: rRNA e cobertura

M = pd.DataFrame(cols).fillna(0)
M = M[[str(i).startswith("gene-") for i in M.index]]
if pc:
    M = M[[g in pc for g in M.index]]
M.to_csv(f"{Z.OUT}/pca_input_TPM_protein_coding_todas.tsv", sep="\t")
M = M[[c for c in M.columns if c not in EXCLUIDAS_P]]
# Mesma renormalizacao usada em zga_common: coloca todas as bibliotecas na
# mesma base depois de descartar o que nao e codificante (inclusive os MSTRG,
# que tomam de 19% a 48% do TPM conforme a biblioteca).
M = M.div(M.sum(axis=0), axis=1) * 1e6
M.to_csv(f"{Z.OUT}/pca_input_TPM_protein_coding.tsv", sep="\t")
print(f"excluidas por qualidade: {', '.join(EXCLUIDAS_P)}")
print(f"matriz de PCA: {M.shape[0]} genes codificantes x {M.shape[1]} bibliotecas")

# ---------------------------------------------------------------------------
mpl.rcParams.update({"font.family": "DejaVu Sans", "font.size": 7.5,
                     "axes.linewidth": 0.6, "axes.spines.top": False,
                     "axes.spines.right": False, "pdf.fonttype": 42})
col = {"UNF": "#0072B2", "0": "#56B4E9", "0–6": "#009E73", "6–12": "#E69F00",
       "12": "#D55E00", "24": "#CC79A7", "48": "#882255", "F": "#BBBBBB"}


def style(n):
    ds = "P" if "(P)" in n else ("X" if "excluded" in n else "O")
    if "UNF" in n:
        c = col["UNF"]
    elif "0–6" in n:
        c = col["0–6"]
    elif "6–12" in n:
        c = col["6–12"]
    elif n.startswith("0 h"):
        c = col["0"]
    elif n.startswith("12"):
        c = col["12"]
    elif n.startswith("24"):
        c = col["24"]
    elif n.startswith("48"):
        c = col["48"]
    else:
        c = col["F"]
    return c, {"O": "o", "P": "s", "X": "X"}[ds]


def short(n):
    return n.replace(" (this study)", "").replace(" (P)", "").replace(" (excluded)", "")


def prep(X, ntop=2000):
    """log2(TPM+1), genes expressos em >=2 bibliotecas, top-N mais variaveis."""
    L = np.log2(X + 1)
    L = L[(X >= 1).sum(axis=1) >= 2]
    return L.loc[L.var(axis=1).sort_values(ascending=False).index[:ntop]]


def pca(L, k=2):
    Xc = L.sub(L.mean(axis=1), axis=0)
    U, S, Vt = np.linalg.svd(Xc.values, full_matrices=False)
    var = S ** 2 / np.sum(S ** 2)
    return (Vt[:k].T * S[:k]), var[:k], U[:, :k], L.mean(axis=1)


fig, ax = plt.subplots(1, 3, figsize=(7.4, 2.9), gridspec_kw={"wspace": 0.45})

# --- A: todas -------------------------------------------------------------
L = prep(M)
Y, v, _, _ = pca(L)
for i, n in enumerate(L.columns):
    c, m = style(n)
    ax[0].scatter(Y[i, 0], Y[i, 1], c=c, marker=m, s=34, edgecolor="k", lw=0.4, zorder=3)
    ax[0].annotate(short(n), (Y[i, 0], Y[i, 1]), fontsize=5.0,
                   xytext=(3, 2), textcoords="offset points")
ax[0].set_xlabel(f"PC1 ({v[0]*100:.0f}%)")
ax[0].set_ylabel(f"PC2 ({v[1]*100:.0f}%)")
ax[0].set_title("All libraries", fontsize=9, loc="left")

# --- B: ovos e embrioes ---------------------------------------------------
keep = [c for c in M.columns if "excluded" not in c]
L = prep(M[keep])
Y, v, _, _ = pca(L)
for i, n in enumerate(L.columns):
    c, m = style(n)
    ax[1].scatter(Y[i, 0], Y[i, 1], c=c, marker=m, s=34, edgecolor="k", lw=0.4, zorder=3)
    ax[1].annotate(short(n), (Y[i, 0], Y[i, 1]), fontsize=5.0,
                   xytext=(3, 2), textcoords="offset points")
ax[1].set_xlabel(f"PC1 ({v[0]*100:.0f}%)")
ax[1].set_ylabel(f"PC2 ({v[1]*100:.0f}%)")
ax[1].set_title("Eggs and embryos", fontsize=9, loc="left")

# --- C: eixo do Pascual, nossas projetadas --------------------------------
ref = ["12 h (P)", "24 h (P)", "48 h (P)"]
L = prep(M[ref])
mu = L.mean(axis=1)
Xc = L.sub(mu, axis=0)
U, S, Vt = np.linalg.svd(Xc.values, full_matrices=False)
var = S ** 2 / np.sum(S ** 2)
Yr = Xc.values.T @ U[:, :2]
ours = [c for c in M.columns if "this study" in c]
Yo = (np.log2(M.loc[L.index, ours] + 1).sub(mu, axis=0)).values.T @ U[:, :2]
# Orientar o PC1 para que 12 h -> 48 h cresca, so para a figura ficar legivel.
# O sinal de um autovetor e arbitrario; fixa-lo nao muda nada do resultado.
sgn = np.sign(Yr[-1, 0] - Yr[0, 0])
Yr[:, 0] *= sgn
Yo[:, 0] *= sgn
ax[2].plot(Yr[:, 0], Yr[:, 1], color="#999", lw=0.8, zorder=1)
for i, n in enumerate(ref):
    c, m = style(n)
    ax[2].scatter(Yr[i, 0], Yr[i, 1], c=c, marker=m, s=40, edgecolor="k", lw=0.4, zorder=3)
    ax[2].annotate(short(n), (Yr[i, 0], Yr[i, 1]), fontsize=5.5,
                   xytext=(3, 3), textcoords="offset points")
for i, n in enumerate(ours):
    c, m = style(n)
    ax[2].scatter(Yo[i, 0], Yo[i, 1], c=c, marker=m, s=34, edgecolor="k", lw=0.4, zorder=4)
ax[2].set_xlabel(f"PC1 ({var[0]*100:.0f}%)")
ax[2].set_ylabel(f"PC2 ({var[1]*100:.0f}%)")
ax[2].annotate("This study", (Yo[:, 0].mean(), Yo[:, 1].mean()), fontsize=5.5,
               xytext=(-10, 8), textcoords="offset points")
ax[2].set_title("Projection onto 12–48 h axis", fontsize=9, loc="left")

h = [Line2D([], [], marker="o", ls="", mfc="w", mec="k", label="This study"),
     Line2D([], [], marker="s", ls="", mfc="w", mec="k", label="Pascual & Rivera-Pomar 2022"),
     Line2D([], [], marker="X", ls="", mfc="#BBB", mec="k", label="Excluded F1/F2")]
h += [Line2D([], [], marker="o", ls="", mfc=col[k], mec="k", label=l)
      for k, l in [("UNF", "Unfertilized"), ("0–6", "0–6 h"),
                   ("6–12", "6–12 h"), ("12", "12 h"), ("24", "24 h"), ("48", "48 h")]]
fig.legend(handles=h, loc="lower center", ncol=5, frameon=False, fontsize=6.5,
           bbox_to_anchor=(0.5, -0.22))
for a, l in zip(ax, "ABC"):
    a.text(-0.25, 1.1, l, transform=a.transAxes, fontsize=12, fontweight="bold")

o = f"{FIGDIR}/FigureS3_PCA_this_study_Pascual"
fig.savefig(o + ".png", dpi=600, bbox_inches="tight")
fig.savefig(o + ".pdf", bbox_inches="tight")

print(f"C: PC1 das nossas {Yo[:,0].round(1)}   referencia {Yr[:,0].round(1)}")
print(f"figura: {o}.png / .pdf")

# Correlacao entre as bibliotecas, para a mesma decisao ser tomada sem depender
# da escolha de 2.000 genes variaveis do PCA.
C = np.log2(M + 1).corr(method="spearman")
C.round(3).to_csv(f"{Z.OUT}/correlacao_spearman_bibliotecas.tsv", sep="\t")
print("correlacao de Spearman: correlacao_spearman_bibliotecas.tsv")
```
