## Supplementary material for "Maternal RNA dynamics and energy-store changes during early embryogenesis in the kissing bug *Rhodnius prolixus*": Data S3 - Analysis code and outputs: run_positive_control.py

```
"""Biological positive control for the gene-architecture test used on the
Rhodnius "transient increase" (UD) class (revision_local/scripts/01_build_reference.py,
architecture_tests.tsv block): does the identical Mann-Whitney U architecture
test (gene span, intron count, 3'UTR length) correctly detect a known signal
when applied to bona fide Drosophila zygotic genes?

Target: "zyg" (purely zygotic, no maternal contribution) genes from
Lott et al. 2011 PLoS Biol 9:e1000590, Dataset S1 (GEO GSE25180),
single-embryo allele-specific RNA-seq across nuclear cycles 10-14.
Control: "mat" (purely maternal) genes from the same dataset/classification.

Gene architecture (span, intron count, 3'UTR length) is computed from the
current D. melanogaster RefSeq annotation (GCF_000001215.4, Release 6 +
ISO1 MT), using the same representative-transcript selection rule as the
Rhodnius pipeline: per gene, the coding transcript with the most CDS, then
most total exonic length.

Also reports effect sizes (rank-biserial correlation) with bootstrap 95% CIs
and median-difference CIs, not just P/q-values, per reviewer comment 13.
"""
import re
from collections import defaultdict
from urllib.parse import unquote
import numpy as np
import pandas as pd
from scipy.stats import mannwhitneyu

GFF = 'dmel_genomic.gff'
LOTT = 'Lott2011_DatasetS1.txt'

# ---------------------------------------------------------------- parse GFF (mirrors 01_build_reference.py)
genes = {}
tx = {}


def attrs(s):
    return {k: unquote(v) for k, v in (x.split('=', 1) for x in s.split(';') if '=' in x)}


for l in open(GFF):
    if l.startswith('#'):
        continue
    parts = l.rstrip().split('\t')
    if len(parts) != 9:
        continue
    c, src, kind, a, b, score, strand, phase, raw = parts
    a, b = int(a) - 1, int(b)
    d = attrs(raw)
    if kind == 'gene':
        genes[d['ID']] = dict(chrom=c, start=a, end=b, strand=strand, symbol=d.get('gene', ''))
    elif kind not in ('exon', 'CDS') and d.get('Parent', '').startswith('gene-'):
        tx[d['ID']] = dict(gene=d['Parent'], strand=strand, exons=[], cds=[])
    elif kind in ('exon', 'CDS'):
        for parent in d.get('Parent', '').split(','):
            if parent in tx:
                tx[parent]['exons' if kind == 'exon' else 'cds'].append((a, b))

bygene = defaultdict(list)
for tid, t in tx.items():
    if not t['cds'] or not t['exons']:
        continue
    ex = sorted(set(t['exons']))
    cds = sorted(set(t['cds']))
    coding = sum(y - x for x, y in cds)
    length = sum(y - x for x, y in ex)
    if t['strand'] == '+':
        edge = max(b for a, b in cds)
        utr = sum(max(0, b - max(a, edge)) for a, b in ex)
    else:
        edge = min(a for a, b in cds)
        utr = sum(max(0, min(b, edge) - a) for a, b in ex)
    bygene[t['gene']].append(dict(transcript=tid, cds_length=coding, transcript_length=length,
                                   introns=len(ex) - 1, utr3=utr))

features = []
for g, ls in bygene.items():
    if g not in genes:
        continue
    rep = sorted(ls, key=lambda x: (-x['cds_length'], -x['transcript_length']))[0]
    gi = genes[g]
    features.append(dict(gene_id=g, symbol=gi['symbol'], gene_span=gi['end'] - gi['start'],
                          introns=rep['introns'], utr3=rep['utr3'], n_isoforms=len(ls)))
F = pd.DataFrame(features).set_index('symbol')
F = F[~F.index.duplicated(keep='first')]
print(f"Drosophila gene architecture table: {len(F)} protein-coding genes with a representative transcript")

# ---------------------------------------------------------------- Lott 2011 classification
L = pd.read_csv(LOTT, sep='\t', usecols=['NAME', 'CHR', 'BEG', 'END', 'CLASS'])
L = L[L.CLASS.isin(['zyg', 'mat', 'matzyg'])].drop_duplicates('NAME').set_index('NAME')
print(f"Lott et al. 2011 classified genes: {L.CLASS.value_counts().to_dict()}")

merged = F.join(L[['CLASS']], how='inner')
print(f"Matched to Drosophila architecture table: {merged.CLASS.value_counts().to_dict()}")

# ---------------------------------------------------------------- positive-control test
rng = np.random.default_rng(7)


def run_test(target, control, label):
    rows = []
    for feature in ['gene_span', 'introns', 'utr3']:
        a = merged.loc[target, feature].dropna()
        b = merged.loc[control, feature].dropna()
        if feature == 'utr3':
            a = a[a > 0]
            b = b[b > 0]
        test = mannwhitneyu(a, b, alternative='two-sided')
        rb = 2 * test.statistic / (len(a) * len(b)) - 1
        av, bv = a.values, b.values
        boot_rb, boot_mdiff = [], []
        for _ in range(5000):
            asamp = av[rng.integers(0, len(av), len(av))]
            bsamp = bv[rng.integers(0, len(bv), len(bv))]
            u = mannwhitneyu(asamp, bsamp, alternative='two-sided').statistic
            boot_rb.append(2 * u / (len(asamp) * len(bsamp)) - 1)
            boot_mdiff.append(np.median(asamp) - np.median(bsamp))
        rows.append(dict(comparison=label, feature=feature, n_target=len(a), n_control=len(b),
                          median_target=a.median(), median_control=b.median(),
                          median_diff=a.median() - b.median(),
                          median_diff_CI_lo=np.quantile(boot_mdiff, .025), median_diff_CI_hi=np.quantile(boot_mdiff, .975),
                          rank_biserial=rb, rb_CI_lo=np.quantile(boot_rb, .025), rb_CI_hi=np.quantile(boot_rb, .975),
                          P=test.pvalue))
    return rows


control = merged.index[merged.CLASS == 'mat']
rows = []
print(f"\nPositive control A: zygotic-only (n={(merged.CLASS=='zyg').sum()}) vs maternal-only (n={len(control)}) genes")
rows += run_test(merged.index[merged.CLASS == 'zyg'], control, 'zyg_vs_mat')
print(f"Positive control B: maternal+zygotic (n={(merged.CLASS=='matzyg').sum()}) vs maternal-only (n={len(control)}) genes "
      f"-- closer analog to Rhodnius UD (present in UNF, also changing)")
rows += run_test(merged.index[merged.CLASS == 'matzyg'], control, 'matzyg_vs_mat')

R = pd.DataFrame(rows)
R.to_csv('positive_control_results.tsv', sep='\t', index=False, float_format='%.6g')
pd.set_option('display.width', 160)
print()
print(R.to_string(index=False))
```
