## Supplementary material for "Maternal RNA dynamics and energy-store changes during early embryogenesis in the kissing bug *Rhodnius prolixus*": Data S3 - Analysis code and outputs: zelda_positive_control.py

```
"""Biological positive control for the TAGteam/Zelda promoter-motif pipeline
used on Rhodnius candidate gene sets (revision_local/scripts/02_promoters.py):
does the identical both-strand exact-kmer enrichment test correctly detect
TAGteam (CAGGTAG/CAGGTAA) enrichment in genuine, ChIP-confirmed Zelda target
promoters in Drosophila?

Target: genes with a called ZLD ChIP-seq peak at the promoter in Harrison,
Li, Kaplan, Botchan & Eisen 2011 PLoS Genet 7:e1002266 ("ZLD Prom cyc14" > 0;
already cited in the manuscript as Harrison et al. 2011/2023), Table S5.
Control: GC- and length-matched genes with no called ZLD promoter peak,
drawn from the same table, same matching logic as the Rhodnius pipeline
(revision_local/scripts/02_promoters.py: matching(), extract(), hits()).

D. melanogaster genome/annotation: current RefSeq GCF_000001215.4
(Release 6 + ISO1 MT), same representative-transcript selection rule as
Rhodnius (most CDS, then most exonic length).
"""
import re
from collections import defaultdict
from urllib.parse import unquote
import numpy as np
import pandas as pd
import matplotlib
matplotlib.use('Agg')
import matplotlib.pyplot as plt
from Bio import SeqIO
from scipy.stats import fisher_exact

GFF = 'dmel_genomic.gff'
FASTA = 'dmel_genomic.fna'
HARRISON = 'Harrison2011_TableS5.xls'

# ---------------------------------------------------------------- gene models (mirrors 01_build_reference.py)
genes = {}
tx = {}


def attrs(s):
    return {k: unquote(v) for k, v in (x.split('=', 1) for x in s.split(';') if '=' in x)}


for l in open(GFF):
    if l.startswith('#'):
        continue
    parts = l.rstrip().split('\t')
    if len(parts) != 9:
        continue
    c, src, kind, a, b, score, strand, phase, raw = parts
    a, b = int(a) - 1, int(b)
    d = attrs(raw)
    if kind == 'gene':
        genes[d['ID']] = dict(chrom=c, start=a, end=b, strand=strand, symbol=d.get('gene', ''))
    elif kind not in ('exon', 'CDS') and d.get('Parent', '').startswith('gene-'):
        tx[d['ID']] = dict(gene=d['Parent'], strand=strand, chrom=c, exons=[], cds=[])
    elif kind in ('exon', 'CDS'):
        for parent in d.get('Parent', '').split(','):
            if parent in tx:
                tx[parent]['exons' if kind == 'exon' else 'cds'].append((a, b))

bygene = defaultdict(list)
for tid, t in tx.items():
    if not t['cds'] or not t['exons']:
        continue
    ex = sorted(set(t['exons']))
    cds = sorted(set(t['cds']))
    coding = sum(y - x for x, y in cds)
    length = sum(y - x for x, y in ex)
    tss = min(a for a, b in ex) if t['strand'] == '+' else max(b for a, b in ex) - 1
    bygene[t['gene']].append(dict(transcript=tid, cds_length=coding, transcript_length=length, tss=tss))

rows = []
for g, ls in bygene.items():
    if g not in genes:
        continue
    rep = sorted(ls, key=lambda x: (-x['cds_length'], -x['transcript_length']))[0]
    gi = genes[g]
    rows.append(dict(gene=gi['symbol'], chrom=gi['chrom'], strand=gi['strand'], tss=rep['tss']))
F = pd.DataFrame(rows).drop_duplicates('gene').set_index('gene')
print(f"Drosophila TSS table: {len(F)} protein-coding genes")

# ---------------------------------------------------------------- Harrison 2011 ZLD ChIP classification
H = pd.read_excel(HARRISON)
H = H[['Gene', 'ZLD Prom cyc13', 'ZLD Prom cyc14']].dropna(subset=['Gene']).drop_duplicates('Gene').set_index('Gene')
merged = F.join(H, how='inner')
target_genes = set(merged.index[merged['ZLD Prom cyc14'] > 0])
nontarget_genes = set(merged.index) - target_genes
print(f"Matched {len(merged)} genes to TSS table; ZLD-bound promoter (ChIP peak): {len(target_genes)}; "
      f"no called peak: {len(nontarget_genes)}")

# ---------------------------------------------------------------- sequence extraction (mirrors 02_promoters.py)
genome = {r.id: str(r.seq).upper() for r in SeqIO.parse(FASTA, 'fasta')}
COMP = str.maketrans('ACGTN', 'TGCAN')


def rc(s):
    return s.translate(COMP)[::-1]


def seq_gc(s):
    return (s.count('G') + s.count('C')) / max(1, sum(s.count(c) for c in 'ACGT'))


def extract(chrom, tss, strand, up, down):
    if strand == '+':
        start, end = tss - up, tss + down
    else:
        start, end = tss - down + 1, tss + up + 1
    start = max(0, start)
    end = min(len(genome.get(chrom, '')), end)
    if chrom not in genome:
        return None, start, end
    s = genome[chrom][start:end]
    return (s if strand == '+' else rc(s)), start, end


def hits(s, words):
    words = set(words) | {rc(w) for w in words}
    seen = set()
    for w in words:
        for m in re.finditer('(?=' + re.escape(w) + ')', s):
            seen.add((m.start(), len(w)))
    return len(seen)


assert hits('GAGAGAG', ['GAGAG']) == 2
assert hits('CTCTC', ['GAGAG']) == 1

KMERS = {'TAGteam': ['CAGGTAG', 'CAGGTAA'], 'GAF_GAGAG': ['GAGAG'], 'GA_repeat_4': ['GAGAGAGA'],
         'CT_repeat_5': ['CTCTCTCTCT'], 'GC_box': ['GGGCGG']}

prom = {}
for region, up, down in [('upstream2k', 2000, 0), ('core', 500, 100)]:
    pp = {}
    for g, r in F.iterrows():
        s, start, end = extract(r.chrom, int(r.tss), r.strand, up, down)
        if s is None:
            continue
        good = len(s) >= .95 * (up + down) and s.count('N') / max(1, len(s)) <= .01
        if good:
            pp[g] = s
    prom[region] = pp
    print(f"{region}: {len(pp)} usable promoter sequences")
del genome


def matching(target, universe, pp, seed):
    rng = np.random.default_rng(seed)
    seen = set()
    tar = []
    for g in sorted(set(target) & set(pp)):
        if pp[g] not in seen:
            tar.append(g)
            seen.add(pp[g])
    controls = []
    for g in sorted((set(universe) & set(pp)) - set(target)):
        if pp[g] not in seen:
            controls.append(g)
            seen.add(pp[g])
    available = np.ones(len(controls), dtype=bool)
    chosen, pairs, matched = [], [], set()
    cg = {g: seq_gc(pp[g]) for g in tar + controls}
    cgarr = np.array([cg[c] for c in controls])
    lengths = np.array([len(pp[c]) for c in controls])
    for round_ in range(3):
        for g in rng.permutation(tar):
            cand = np.flatnonzero(available & (abs(cgarr - cg[g]) <= .03) & (abs(lengths / len(pp[g]) - 1) <= .05))
            if not len(cand):
                continue
            scores = abs(cgarr[cand] - cg[g]) / .01 + rng.uniform(0, .15, len(cand))
            ci = cand[int(np.argmin(scores))]
            c = controls[ci]
            available[ci] = False
            chosen.append(c)
            matched.add(g)
            pairs.append(dict(target=g, control=c))
    return sorted(matched), chosen, pairs


krows = []
for region, pp in prom.items():
    CT = pd.DataFrame({g: {k: hits(s, w) for k, w in KMERS.items()} for g, s in pp.items()}).T
    for seed in [7, 17, 42]:
        tar, ctrl, pairs = matching(target_genes, nontarget_genes, pp, seed)
        for motif in KMERS:
            va = CT.loc[tar, motif].to_numpy()
            vb = CT.loc[ctrl, motif].to_numpy()
            ka = int((va > 0).sum())
            kb = int((vb > 0).sum())
            odds, p = fisher_exact([[ka, len(tar) - ka], [kb, len(ctrl) - kb]], alternative='greater')
            krows.append(dict(region=region, seed=seed, motif=motif, n_target=len(tar), n_control=len(ctrl),
                               with_target=ka, with_control=kb, pct_target=100 * ka / len(tar),
                               pct_control=100 * kb / len(ctrl), odds_ratio=odds, P=p))
K = pd.DataFrame(krows)
K.to_csv('zelda_positive_control_kmers.tsv', sep='\t', index=False, float_format='%.6g')
pd.set_option('display.width', 160)
print()
print(K[K.seed == 7].to_string(index=False))
```
