## Supplementary material for "Maternal RNA dynamics and energy-store changes during early embryogenesis in the kissing bug *Rhodnius prolixus*": Data S3 - Analysis code and outputs: quantificar_limpo.sh

```
#!/usr/bin/env bash
# Requantifica as bibliotecas deste estudo a partir dos FASTQ JA DEPLETADOS de rRNA.
#
# O salmon_quant original foi rodado nos FASTQ trimados antes da deplecao
# (cmd_info.json aponta para trimmed/clean/ no archiv1), e por isso carrega de
# 14,7% a 54,5% do TPM em rRNA — desigual entre bibliotecas, o que distorce
# qualquer comparacao entre elas. Os FASTQ limpos ja existem; falta so
# quantificar em cima deles.
#
# Uso:  THREADS=8 bash quantificar_limpo.sh
set -euo pipefail
export LC_ALL=C LANG=C
BASE=/media/rodrigonunes/archiv2/sequences/rhodnius/reanalysis_2026
IDX=$BASE/salmon_index_GCF_049639745.1/index
CLEAN=$BASE/rrna_depletion/clean_fastq
OUT=$BASE/salmon_quant_clean
THREADS=${THREADS:-8}

mkdir -p "$OUT"
for s in onf5 onf6 E9 D E F1 F2; do
  fq=$CLEAN/$s.clean.fastq.gz
  if [ ! -s "$fq" ]; then echo "  FALTA: $fq — pulando $s"; continue; fi
  if [ -s "$OUT/$s/quant.sf" ]; then echo "  [ok] $s ja quantificado"; continue; fi
  echo "  quantificando $s"
  salmon quant -i "$IDX" -l A -r "$fq" -p "$THREADS" -o "$OUT/$s" > "$OUT/$s.log" 2>&1
done

echo
echo "Fracao do TPM em rRNA, antes e depois:"
python3 - "$BASE" <<'PY'
import sys, os, pandas as pd
base = sys.argv[1]
rrna = ["rna-XR_012457232.1", "rna-XR_012459185.1", "rna-XR_012457231.1",
        "rna-ICG89_mgr02", "MSTRG.7542.4"]
print(f"  {'lib':6s} {'salmon_quant':>14s} {'salmon_quant_clean':>20s}")
for s in ["onf5", "onf6", "E9", "D", "E"]:
    linha = f"  {s:6s}"
    for d in ("salmon_quant", "salmon_quant_clean"):
        p = f"{base}/{d}/{s}/quant.sf"
        if os.path.exists(p):
            q = pd.read_csv(p, sep="\t", index_col=0)
            linha += f" {sum(q.TPM.get(r, 0) for r in rrna)/1e4:13.1f}%"
        else:
            linha += f" {'--':>14s}"
    print(linha)
PY
echo
echo "Feito. O zga_common.py passa a usar salmon_quant_clean sozinho."
echo "Refaca entao, nesta ordem:"
echo "  THREADS=8 bash pascual2022_intron_exon.sh 2>&1 | tee pipeline_final.log"
echo "  python3 robustez_zga.py 2>&1 | tee robustez_zga.log"
echo "  python3 pca_novos_mapeamentos.py 2>&1 | tee pca_novos.log"
echo "  python3 features_e_arquitetura.py 2>&1 | tee arquitetura.log"
```
