## Supplementary material for "Maternal RNA dynamics and energy-store changes during early embryogenesis in the kissing bug *Rhodnius prolixus*": Data S3 - Analysis code and outputs: 01_build_reference.py

```
"""Build a versioned reference from local GFF3, Salmon quantifications and GFOLD.
No input files or historical outputs are modified. Coordinates: 0-based half-open.
"""
from collections import defaultdict
from urllib.parse import unquote
import json,re,sys
import numpy as np
import pandas as pd
from scipy.stats import mannwhitneyu
from common import *

genes={}; tx={}; p2g={}; organelle=set()
def attrs(s): return {k:unquote(v) for k,v in (x.split('=',1) for x in s.split(';') if '=' in x)}
for l in open(GENOME/'genomic.gff'):
    if l.startswith('#'):continue
    c,src,kind,a,b,score,strand,phase,raw=l.rstrip().split('\t'); d=attrs(raw)
    a,b=int(a)-1,int(b)
    if kind=='region' and d.get('genome')=='mitochondrion':organelle.add(c)
    if kind=='gene':
        genes[d['ID']]=dict(chrom=c,start=a,end=b,strand=strand,biotype=d.get('gene_biotype',''),product=d.get('description',''),symbol=d.get('Name',''))
    elif kind not in ('exon','CDS') and d.get('Parent','').startswith('gene-'):
        tx[d['ID']]=dict(gene=d['Parent'],chrom=c,start=a,end=b,strand=strand,exons=[],cds=[],protein='',kind=kind)
    elif kind in ('exon','CDS'):
        for parent in d.get('Parent','').split(','):
            if parent in tx:
                tx[parent]['exons' if kind=='exon' else 'cds'].append((a,b))
                if kind=='CDS' and d.get('protein_id'):
                    tx[parent]['protein']=d['protein_id'];p2g[d['protein_id']]=tx[parent]['gene']

bygene=defaultdict(list); t2g={}; tr=[]
for tid,t in tx.items():
    short=re.sub(r'\.\d+$','',tid.removeprefix('rna-'));t2g[short]=t['gene']
    if not t['cds'] or not t['exons']:continue
    ex=sorted(set(t['exons'])); cds=sorted(set(t['cds']))
    coding=sum(y-x for x,y in cds); length=sum(y-x for x,y in ex)
    if t['strand']=='+':
        edge=max(b for a,b in cds);utr=sum(max(0,b-max(a,edge)) for a,b in ex)
        tss=min(a for a,b in ex)
    else:
        edge=min(a for a,b in cds);utr=sum(max(0,min(b,edge)-a) for a,b in ex)
        tss=max(b for a,b in ex)-1
    row=dict(gene=t['gene'],transcript=tid,protein=t['protein'],chrom=t['chrom'],strand=t['strand'],
             start=min(a for a,b in ex),end=max(b for a,b in ex),tss=tss,cds_length=coding,
             transcript_length=length,introns=len(ex)-1,utr3=utr)
    tr.append(row);bygene[t['gene']].append(row)
features=[]
for g,ls in sorted(bygene.items()):
    rep=sorted(ls,key=lambda x:(-x['cds_length'],-x['transcript_length'],x['transcript']))[0]
    r=rep.copy();r.update(genes[g]);r['gene']=g;r['gene_span']=genes[g]['end']-genes[g]['start']
    r['representative_span']=rep['end']-rep['start'];r['max_introns']=max(x['introns'] for x in ls)
    r['max_utr3']=max(x['utr3'] for x in ls);r['n_coding_isoforms']=len(ls)
    r['outer_tss']=min(x['tss'] for x in ls) if r['strand']=='+' else max(x['tss'] for x in ls)
    r['mitochondrial']=r['chrom'] in organelle;features.append(r)
F=pd.DataFrame(features).set_index('gene');save(F,'gene_features.tsv',True)
save(pd.DataFrame(tr),'transcript_features.tsv');dump(p2g,'protein_to_gene.json')
dump({g:dict(**v,mitochondrial=v['chrom'] in organelle) for g,v in genes.items()},'annotation_genes.json')

inputs=[GENOME/'genomic.gff',GENOME/'GCF_049639745.1_Rpr_genomic.fna']
def qgene(p):
    inputs.append(p);q=pd.read_csv(p,sep='\t',index_col=0)
    ids=q.index.to_series().map(lambda s:t2g.get(re.sub(r'\.\d+$','',s.split('|')[0].removeprefix('rna-'))))
    return q.TPM.groupby(ids).sum()
local=['onf5','onf6','E9','D','E','F1','F2'];pub=['UNF','h0','h12','h24','h48']
cols={s:qgene(BASE/'salmon_quant_clean'/s/'quant.sf') for s in local}
cols.update({f'P_{s}':qgene(BASE/'pascual2022_intron_exon'/f'qtx_{s}'/'quant.sf') for s in pub})
raw=pd.DataFrame(cols).fillna(0)
pc=sorted(set(F.index).intersection(*(set(v.index) for v in cols.values())));raw=raw.loc[pc]
budgets=raw.sum(); X=raw.div(budgets)*1e6
save(pd.DataFrame({'TPM_captured_before_renormalization':budgets}),'normalization_budgets.tsv',True)
save(X,'expression_library_TPM.tsv',True)
A=pd.DataFrame({'our_UNF':X[['onf5','onf6']].mean(axis=1),'our_0_6':X.E9,'our_6_12':X[['D','E']].mean(axis=1),
                'h12':X.P_h12,'h24':X.P_h24,'h48':X.P_h48,'public_UNF':X.P_UNF,'public_h0':X.P_h0})
save(A,'expression_group_TPM.tsv',True)

def define(a,ours,endpoint='h48'):
    early=a[ours].max(axis=1);pre=pd.concat([early,a.h12],axis=1).max(axis=1)
    lfc=np.log2((a[endpoint]+1)/(a.h12+1))
    sharp=a.index[(pre<1)&(a[endpoint]>=10)]
    grad=a.index[(pre>=1)&(lfc>=2)&(a[endpoint]>=10)&(early<a[endpoint]/4)]
    return set(sharp),set(grad)
ours=['our_UNF','our_0_6','our_6_12'];sharp,grad=define(A,ours);zga=sharp|grad
lfc=np.log2((A.h48+1)/(A.h12+1))
sets={'ZGA':sorted(zga),'ZGA_sharp':sorted(sharp),'ZGA_gradual':sorted(grad),
      'stable':sorted(A.index[(A.our_UNF>=10)&(lfc.abs()<.5)]),
      'maternal_decay':sorted(A.index[(A.our_UNF>=10)&(A.h12>=10)&(lfc<=-1)]),
      'maternal_expressed':sorted(set(A.index[A.our_UNF>=10])-zga)}
gcols=['gene','name','gfold','E','log2FC','RPKM1','RPKM2'];gd=BASE/'differential_expression/gfold_scenarioB_rrna_depleted'
paths=[gd/'FE0_6h_vs_UNF.gfold',gd/'FE6_12h_vs_FE0_6h.gfold'];inputs+=paths
g1,g2=[pd.read_csv(p,sep='\t',comment='#',header=None,names=gcols).set_index('gene') for p in paths]
G=g1.add_suffix('_early').join(g2.add_suffix('_late'))
sgn=lambda v:np.where(v>0,'U',np.where(v<0,'D','n'))
G['trajectory']=[a+b for a,b in zip(sgn(G.gfold_early),sgn(G.gfold_late))]
G['RPKM_UNF']=G.RPKM1_early;G['RPKM_0_6']=G.RPKM2_early;G['RPKM_6_12']=G.RPKM2_late
save(G,'early_trajectories.tsv',True)
for code in ['Un','UD','nU','Dn','nD','DU']:sets[code]=sorted(G.index[G.trajectory==code])
for name,mask in [('early_up',G.gfold_early>0),('early_down',G.gfold_early<0),('late_up',G.gfold_late>0),('late_down',G.gfold_late<0)]:sets[name]=sorted(G.index[mask])
sets['nonDEG_expressed']=sorted(set(G.index[(G.trajectory=='nn')&(G.log2FC_early.abs()<.5)&(G.log2FC_late.abs()<.5)&(G[['RPKM_UNF','RPKM_0_6','RPKM_6_12']].max(axis=1)>=1)])&set(A.index))
dump(sets,'gene_sets.json')
zz=A.loc[sorted(zga)].join(F[['symbol','product','transcript','gene_span','introns','utr3']])
zz['class']=['sharp' if g in sharp else 'gradual' for g in zz.index];save(zz,'ZGA_candidates.tsv',True)

sens=[]
AA=A.join(X[local[:5]])
for name,df,ocol,end in [('primary',A,ours,'h48'),('all_individual_libraries',AA,local[:5],'h48'),
                         ('endpoint_24h',A,ours,'h24'),('include_public_UNF',A,ours+['public_UNF'],'h48'),
                         ('include_public_UNF_h0',A,ours+['public_UNF','public_h0'],'h48')]:
    sh,gr=define(df,ocol,end);s=sh|gr
    sens.append(dict(analysis=name,n_sharp=len(sh),n_gradual=len(gr),n_total=len(s),overlap_primary=len(s&zga)))
    if name!='primary':dump(sorted(s),f'set_sensitivity_{name}.json')
save(pd.DataFrame(sens),'ZGA_definition_sensitivity.tsv')
onsets=[]
for threshold in [1,5,10]:
    for name,ids in [('ZGA',zga),('low_in_our_groups',set(A.index[A[ours].max(axis=1)<1]))]:
        remain=set(ids)
        for stage in ['h12','h24','h48']:
            hit={g for g in remain if A.at[g,stage]>=threshold};remain-=hit
            onsets.append(dict(set=name,threshold=threshold,stage=stage,n=len(hit)))
        onsets.append(dict(set=name,threshold=threshold,stage='never',n=len(remain)))
save(pd.DataFrame(onsets),'threshold_crossings.tsv')

rows=[]
for target,control in [('ZGA','maternal_expressed'),('ZGA_sharp','maternal_expressed')]+[(c,'nonDEG_expressed') for c in ['Un','UD','nU','Dn','nD','DU']]:
    for feature in ['gene_span','representative_span','introns','utr3','max_introns','max_utr3']:
        a=F.loc[sorted(set(sets[target])&set(F.index)),feature].dropna();b=F.loc[sorted(set(sets[control])&set(F.index)),feature].dropna()
        if 'utr3' in feature:a=a[a>0];b=b[b>0]
        if len(a)<2 or len(b)<2:continue
        test=mannwhitneyu(a,b,alternative='two-sided')
        rows.append(dict(target=target,control=control,feature=feature,n_target=len(a),n_control=len(b),median_target=a.median(),median_control=b.median(),P=test.pvalue,rank_biserial=2*test.statistic/(len(a)*len(b))-1))
AR=pd.DataFrame(rows);AR['q']=bh(AR.P);save(AR,'architecture_tests.tsv')
traj=[]
for name in ['Un','UD','nU','Dn','nD','DU','ZGA']:
    ids=sorted(set(sets[name])&set(A.index))
    for stage in ['h12','h24','h48']:
        values=np.log2((A.loc[ids,stage]+1)/(A.loc[ids,'h12']+1))
        traj.append(dict(set=name,stage=stage,n=len(ids),median=values.median(),q25=values.quantile(.25),q75=values.quantile(.75)))
save(pd.DataFrame(traj),'late_trajectories.tsv')

summary={'n_shared_pc':len(A),'n_ZGA':len(zga),'n_sharp':len(sharp),'n_gradual':len(grad),
         'early_counts':G.trajectory.value_counts().to_dict(),'reference_transcripts':len(tr),
         'representative_transcript_rule':'longest CDS; longest spliced transcript; lexicographic ID',
         'normalization':'each library renormalized over common RefSeq protein-coding genes before arithmetic group averaging',
         'candidate_rule':'sharp: max(group means,h12)<1 and h48>=10; gradual: pre>=1, log2((h48+1)/(h12+1))>=2, h48>=10 and max(our group means)<h48/4',
         'counts_comparable_with_legacy':False,'organelle_contigs':sorted(organelle)}
dump(summary,'summary_reference.json')
manifest=[dict(path=str(p.resolve()),bytes=p.stat().st_size,sha256=sha(p)) for p in inputs]
dump(manifest,'input_manifest.json')
print(json.dumps(summary,indent=2));print(pd.DataFrame(sens).to_string(index=False))
```
