## Supplementary material for "Maternal RNA dynamics and energy-store changes during early embryogenesis in the kissing bug *Rhodnius prolixus*": Data S3 - Analysis code and outputs: 02_promoters.py

```
"""Local promoter analysis: explicit strand/coordinates, unique matched controls,
both-strand overlapping k-mers, SEA PWM enrichment and STREME discovery.
Sequences are TSS proxies from annotation, not experimentally validated TSSs.
"""
import concurrent.futures as cf
import itertools,json,re,subprocess,time
from collections import Counter
import numpy as np
import pandas as pd
from Bio import SeqIO
from scipy.stats import fisher_exact
from common import *

A,X,F,G,sets=load(); OUT=ROOT/'promoters'; DB=ROOT/'inputs/JASPAR2026_CORE_insects.meme'
genome={r.id:str(r.seq).upper() for r in SeqIO.parse(GENOME/'GCF_049639745.1_Rpr_genomic.fna','fasta')}
COMP=str.maketrans('ACGTN','TGCAN')
def rc(s):return s.translate(COMP)[::-1]
def seq_gc(s):return (s.count('G')+s.count('C'))/max(1,sum(s.count(c) for c in 'ACGT'))
def extract(chrom,tss,strand,up,down):
    # TSS is a 0-based nucleotide; [-up,+down) in transcription orientation.
    if strand=='+':start,end=tss-up,tss+down
    else:start,end=tss-down+1,tss+up+1
    start=max(0,start);end=min(len(genome[chrom]),end)
    s=genome[chrom][start:end]
    return (s if strand=='+' else rc(s)),start,end

# Unit checks for the two strand coordinate conventions and overlapping counts.
def hits(s,words):
    words=set(words)|{rc(w) for w in words};seen=set()
    for w in words:
        for m in re.finditer('(?='+re.escape(w)+')',s):seen.add((m.start(),len(w)))
    return len(seen)
assert hits('GAGAGAG',['GAGAG'])==2
assert hits('CTCTC',['GAGAG'])==1
assert hits('CACGTG',['CACGTG'])==1
genome['_test']='ACGTACGTACGTACGT'
assert extract('_test',8,'+',3,2)==('CGTAC',5,10)
assert extract('_test',8,'-',3,2)==(rc('TACGT'),7,12)
del genome['_test']

prom={};metadata=[]
for region,up,down,tsscol in [('upstream2k',2000,0,'tss'),('core',500,100,'tss'),('upstream5k',5000,0,'tss'),('core_outerTSS',500,100,'outer_tss')]:
    pp={}
    for g,r in F.iterrows():
        if g not in A.index or r.mitochondrial or r.chrom not in genome:continue
        s,start,end=extract(r.chrom,int(r[tsscol]),r.strand,up,down)
        good=len(s)>=.95*(up+down) and s.count('N')/max(1,len(s))<=.01
        metadata.append(dict(gene=g,region=region,chrom=r.chrom,start0=start,end0=end,strand=r.strand,tss0=r[tsscol],transcript=r.transcript,length=len(s),GC=seq_gc(s),N_fraction=s.count('N')/max(1,len(s)),retained=good))
        if good:pp[g]=s
    prom[region]=pp
    with open(OUT/f'all_{region}.fa','w') as fh:
        for g,s in pp.items():fh.write(f'>{g}\n{s}\n')
save(pd.DataFrame(metadata),'promoter_coordinates.tsv')
del genome

KMERS={'TAGteam':['CAGGTAG','CAGGTAA'],'GAF_GAGAG':['GAGAG'],'GA_repeat_4':['GAGAGAGA'],
       'CT_repeat_5':['CTCTCTCTCT'],'GC_box':['GGGCGG'],'E_box':['CACGTG'],'CRE':['TGACGTCA'],'TATA':['TATAAA']}
counts={reg:pd.DataFrame({g:{k:hits(s,w) for k,w in KMERS.items()} for g,s in pp.items()}).T for reg,pp in prom.items()}
for reg,d in counts.items():d.index.name='gene';save(d,f'motif_counts_{reg}.tsv',True)

def matching(target,universe,pp,seed,expr):
    rng=np.random.default_rng(seed)
    # Collapse identical sequence strings; never allow the same sequence in both arms.
    seen=set();tar=[]
    for g in sorted(set(target)&set(pp)):
        if pp[g] not in seen:tar.append(g);seen.add(pp[g])
    controls=[]
    for g in sorted((set(universe)&set(pp))-set(target)):
        if pp[g] not in seen:controls.append(g);seen.add(pp[g])
    available=np.ones(len(controls),dtype=bool);chosen=[];pairs=[];matched=set()
    cg={g:seq_gc(pp[g]) for g in tar+controls}
    cgarr=np.array([cg[c] for c in controls]);lengths=np.array([len(pp[c]) for c in controls])
    exprarr=np.log2(np.array([expr.get(c,0) for c in controls])+1)
    # Three rounds ensure every target has a first opportunity before extra controls.
    for round_ in range(3):
        for g in rng.permutation(tar):
            cand=np.flatnonzero(available & (abs(cgarr-cg[g])<=.03) & (abs(lengths/len(pp[g])-1)<=.05))
            if not len(cand):continue
            # GC/length calipers; expression used only to rank acceptable matches.
            scores=abs(cgarr[cand]-cg[g])/.01+.25*abs(exprarr[cand]-np.log2(expr.get(g,0)+1))+rng.uniform(0,.15,len(cand))
            ci=cand[int(np.argmin(scores))];c=controls[ci];available[ci]=False;chosen.append(c);matched.add(g)
            pairs.append(dict(target=g,control=c,round=round_+1,GC_target=cg[g],GC_control=cg[c]))
    tar=sorted(matched)
    return tar,chosen,pairs

jobs=[];krows=[];balance=[];pairrows=[]
groups=['early_up','UD','early_down','late_up','late_down','ZGA','maternal_decay']
for name in groups:
    universe=sets['stable'] if name in ['ZGA','maternal_decay'] else sets['nonDEG_expressed']
    expr=A.h48 if name in ['ZGA','maternal_decay'] else A[['our_UNF','our_0_6','our_6_12']].max(axis=1)
    for region,pp in prom.items():
        if region in ['upstream5k','core_outerTSS'] and name not in ['ZGA','UD']:continue
        for seed in [7,17,42]:
            tar,ctrl,pairs=matching(sets[name],universe,pp,seed,expr)
            stem=f'{name}_{region}_seed{seed}';fa=OUT/f'{stem}_target.fa';fn=OUT/f'{stem}_control.fa'
            for path,ids in [(fa,tar),(fn,ctrl)]:
                with open(path,'w') as fh:
                    for g in ids:fh.write(f'>{g}\n{pp[g]}\n')
            for p in pairs:p.update(set=name,region=region,seed=seed)
            pairrows+=pairs
            ag=np.array([seq_gc(pp[g]) for g in tar]);bg=np.array([seq_gc(pp[g]) for g in ctrl])
            balance.append(dict(set=name,region=region,seed=seed,n_input=len(sets[name]),n_target=len(tar),n_control=len(ctrl),mean_GC_target=ag.mean(),mean_GC_control=bg.mean(),GC_SMD=(ag.mean()-bg.mean())/np.sqrt((ag.var()+bg.var())/2)))
            # One-sided Fisher enrichment of motif presence against unique GC/length-
            # matched controls. This is not a covariate-adjusted negative-binomial test.
            CT=counts[region]
            for motif in KMERS:
                va=CT.loc[tar,motif].to_numpy();vb=CT.loc[ctrl,motif].to_numpy()
                ka=int((va>0).sum());kb=int((vb>0).sum());od,p=fisher_exact([[ka,len(tar)-ka],[kb,len(ctrl)-kb]],alternative='greater')
                krows.append(dict(set=name,region=region,seed=seed,motif=motif,n_target=len(tar),n_control=len(ctrl),with_target=ka,with_control=kb,pct_target=100*ka/len(tar),pct_control=100*kb/len(ctrl),odds_ratio=od,P=p,mean_count_target=va.mean(),mean_count_control=vb.mean()))
            # Primary/sensitivity SEA analyses; STREME on the two central sets, primary seed.
            dest=OUT/'SEA'/stem;dest.parent.mkdir(exist_ok=True)
            jobs.append(('SEA',stem,['sea','--p',str(fa),'--n',str(fn),'--m',str(DB),'--text','--pvalue','--thresh','1','--notrim','--seed',str(seed),'--verbosity','1']))
            if name in ['ZGA','UD'] and region in ['upstream2k','core'] and seed==7:
                dest=OUT/'STREME'/stem;dest.parent.mkdir(exist_ok=True)
                jobs.append(('STREME',stem,['streme','--p',str(fa),'--n',str(fn),'--dna','--minw','6','--maxw','15','--nmotifs','5','--notrim','--seed',str(seed),'--oc',str(dest),'--verbosity','2']))

save(pd.DataFrame(balance),'promoter_control_balance.tsv');save(pd.DataFrame(pairrows),'promoter_matched_pairs.tsv')
K=pd.DataFrame(krows)
for seed in [7,17,42]:
    ii=K.seed==seed;K.loc[ii,'q_global']=bh(K.loc[ii,'P'])
save(K,'kmer_enrichment.tsv')
dump({'database':str(DB),'database_sha256':sha(DB),'motifs':len(re.findall(r'^MOTIF ',DB.read_text(),re.M)),
      'parameters':{'GC_caliper':.03,'length_caliper_fraction':.05,'max_controls_per_target':3,'seeds':[7,17,42],
      'N_fraction_max':.01,'region_length_min_fraction':.95,'both_strands':True,'overlapping_kmers':True,
      'STREME_max_motifs':5,'background_order':2},'commands':[j[2] for j in jobs]},'promoter_run_manifest.json')

def run(job):
    kind,stem,cmd=job;log=ROOT/'logs'/f'{kind}_{stem}.log';start=time.time()
    if kind=='SEA':
        dest=OUT/'SEA'/stem;dest.mkdir(parents=True,exist_ok=True)
        with open(log,'w') as fh,open(dest/'sea.tsv','w') as out:r=subprocess.run(cmd,stdout=out,stderr=fh)
    else:
        with open(log,'w') as fh:r=subprocess.run(cmd,stdout=fh,stderr=subprocess.STDOUT)
    row=dict(tool=kind,run=stem,returncode=r.returncode,seconds=round(time.time()-start,2))
    print(json.dumps(row),flush=True);return row
with cf.ThreadPoolExecutor(max_workers=3) as pool:
    results=list(pool.map(run,jobs))
save(pd.DataFrame(results),'motif_execution_status.tsv')
if any(r['returncode'] for r in results):raise RuntimeError('A motif program failed; inspect logs before interpreting.')
print('Local promoter analyses completed',flush=True)
```
