## Supplementary material for "Maternal RNA dynamics and energy-store changes during early embryogenesis in the kissing bug *Rhodnius prolixus*": Data S3 - Analysis code and outputs: 03_go_introns_metabolism.py

```
"""Recompute downstream tables with explicit testing universes and reproducible seeds."""
from collections import defaultdict
from functools import lru_cache
import json,re
import numpy as np
import pandas as pd
from scipy.stats import hypergeom,mannwhitneyu
from common import *
A,X,F,G,sets=load()

# GO: parse is_a ancestry (same relationship family as the original analysis).
terms={};aliases={};cur=None
for line in open(ROOT/'inputs/go-basic.obo'):
    line=line.rstrip()
    if line=='[Term]':cur={};continue
    if line.startswith('['):cur=None;continue
    if cur is None:continue
    if line.startswith('id: '):cur['id']=line[4:];terms[cur['id']]=cur;cur['parents']=[]
    elif line.startswith('name: '):cur['name']=line[6:]
    elif line.startswith('namespace: '):cur['namespace']=line[11:]
    elif line.startswith('is_a: '):cur['parents'].append(line.split()[1])
    elif line.startswith('alt_id: '):aliases[line[8:]]=cur['id']
    elif line=='is_obsolete: true':cur['obsolete']=True
@lru_cache(None)
def ancestors(t):
    return frozenset([t]).union(*(ancestors(p) for p in terms.get(t,{}).get('parents',[]) if p in terms))
p2g=json.loads((ROOT/'tables/protein_to_gene.json').read_text())
emfile=BASE.parent/'results_refseq_noF3/emapper/rpr_refseq_emapper.emapper.annotations'
em=pd.read_csv(emfile,sep='\t',skiprows=4,low_memory=False);g2go=defaultdict(set)
for p,go in zip(em['#query'],em.GOs):
    if p not in p2g or pd.isna(go) or go=='-':continue
    for t in str(go).split(','):
        t=aliases.get(t,t)
        if t in terms and not terms[t].get('obsolete'):g2go[p2g[p]].update(ancestors(t))
bg=set(G.index[G[['RPKM_UNF','RPKM_0_6','RPKM_6_12']].max(axis=1)>=1])&set(g2go)
tg=defaultdict(set)
for g in bg:
    for t in g2go[g]:tg[t].add(g)
eligible={t:gs for t,gs in tg.items() if 10<=len(gs)<=500}
rows=[]
for name in ['early_up','UD','early_down','late_up','late_down']:
    target=set(sets[name])&bg;n=len(target)
    for t,gs in sorted(eligible.items()):
        hit=target&gs;k=len(hit);p=hypergeom.sf(k-1,len(bg),len(gs),n)
        rows.append(dict(set=name,GO=t,term=terms[t]['name'],ontology=terms[t]['namespace'],k=k,n_set=n,term_size=len(gs),N_bg=len(bg),P=p,fold_enrichment=(k/n)/(len(gs)/len(bg)),genes=';'.join(sorted(hit))))
GO=pd.DataFrame(rows)
for name in GO['set'].unique():
    ix=GO['set']==name;GO.loc[ix,'q']=bh(GO.loc[ix,'P'])
GO['nonredundant']=False
for name,grp in GO[GO.q<.05].groupby('set'):
    kept=[]
    for idx,r in grp.sort_values(['q','GO']).iterrows():
        gs=set(r.genes.split(';'))
        if all(len(gs&x)/len(gs|x)<.6 for x in kept):kept.append(gs);GO.loc[idx,'nonredundant']=True
save(GO,'GO_enrichment.tsv');save(pd.DataFrame({'gene':sorted(bg)}),'GO_background.tsv')
print('GO',len(bg),'background genes;',len(eligible),'tested terms per set',flush=True)

# Metabolic memberships retained from historical table; quantitative estimates recomputed.
old=pd.read_csv(BASE/'figures_manuscript/TableS7_metabolic_modules.tsv',sep='\t')
old['gene']=old.gene.map(lambda x:x if x.startswith('gene-') else 'gene-'+x)
M=old[['module','gene','product']].drop_duplicates().set_index('gene').join(A[['our_UNF','our_0_6','our_6_12']]).join(G[['gfold_early','gfold_late']])
M=M.dropna(subset=['our_UNF']);M=M[M[['our_UNF','our_0_6','our_6_12']].max(axis=1)>=1]
save(M,'metabolic_gene_expression.tsv',True)
allgenes=set(A.index[A[['our_UNF','our_0_6','our_6_12']].max(axis=1)>=1]);rows=[]
for module,m in M.groupby('module'):
    ids=set(m.index);rest=sorted(allgenes-ids)
    for first,last in [('our_UNF','our_0_6'),('our_0_6','our_6_12')]:
        v=np.log2((A.loc[sorted(ids),last]+1)/(A.loc[sorted(ids),first]+1));w=np.log2((A.loc[rest,last]+1)/(A.loc[rest,first]+1))
        r=mannwhitneyu(v,w,alternative='two-sided')
        rows.append(dict(module=module,contrast=f'{last}_vs_{first}',n=len(v),n_complement=len(w),median_log2FC=v.median(),P=r.pvalue,rank_biserial=2*r.statistic/(len(v)*len(w))-1))
MST=pd.DataFrame(rows);MST['q']=bh(MST.P);save(MST,'metabolic_module_tests.tsv')

# Intronic signal: existing local exon/intron Salmon indices; PC-only denominator.
TR=pd.read_csv(ROOT/'tables/transcript_features.tsv',sep='\t');t2g={re.sub(r'\.\d+$','',t.removeprefix('rna-')):g for t,g in zip(TR.transcript,TR.gene)}
Ed={};Id={};ilen=None
for stage in ['UNF','h0','h12','h24','h48']:
    q=pd.read_csv(BASE/'pascual2022_intron_exon'/f'qie_{stage}'/'quant.sf',sep='\t',index_col=0);mask=q.index.str.contains('__I')
    intr=q[mask];ex=q[~mask]
    Id[stage]=intr.NumReads.groupby(intr.index.str.split('__I').str[0]).sum()
    Ed[stage]=ex.NumReads.groupby(ex.index.map(lambda s:t2g.get(re.sub(r'\.\d+$','',s.split('|')[0].removeprefix('rna-'))))).sum()
    if stage=='h12':ilen=intr.Length.groupby(intr.index.str.split('__I').str[0]).sum()
E=pd.DataFrame(Ed).reindex(A.index).fillna(0);I=pd.DataFrame(Id).reindex(A.index).fillna(0);total=E.sum()+I.sum()
ids=sorted(set(ilen.index[ilen>=500])&set(A.index));IR=I.loc[ids].div(ilen.loc[ids]/1000,axis=0).div(total/1e6,axis=1)
save(IR,'intronic_RPKM.tsv',True);save(I,'intronic_expected_counts.tsv',True);save(E,'exonic_expected_counts.tsv',True)
cg=[]
for group in ['stable','maternal_decay','ZGA','UD']:
    ix=sorted(set(sets[group])&set(IR.index))
    for st in ['h12','h24','h48']:cg.append(dict(set=group,stage=st,n=len(ix),mean_RPKM=IR.loc[ix,st].mean(),median_RPKM=IR.loc[ix,st].median(),genes_nonzero=int((I.loc[ix,st]>0).sum())))
save(pd.DataFrame(cg),'intronic_group_summary.tsv')
z=sorted(set(sets['ZGA'])&set(IR.index));nz=sorted(set(IR.index)-set(sets['ZGA']));eps=1e-4
arr=IR[['h12','h48']].to_numpy();pos={g:i for i,g in enumerate(IR.index)};zi=np.array([pos[g] for g in z]);v=arr[zi]
fold=lambda m:(m[:,1].mean()+eps)/(m[:,0].mean()+eps)
obs=fold(v);up=int((v[:,1]>v[:,0]).sum());down=int((v[:,1]<v[:,0]).sum());frac=up/(up+down)
def simulate(bins,seed=7,n=20000):
    rng=np.random.default_rng(seed);counts=bins.loc[z].value_counts();pools={b:np.array([pos[g] for g in nz if bins[g]==b]) for b in counts.index}
    if any(len(pools[b])<k for b,k in counts.items()):return None
    null=np.empty(n);direction=np.empty(n)
    for it in range(n):
        ix=np.concatenate([rng.choice(pools[b],k,replace=False) for b,k in counts.items()]);m=arr[ix];null[it]=fold(m)
        ups=(m[:,1]>m[:,0]).sum();downs=(m[:,1]<m[:,0]).sum();direction[it]=ups/(ups+downs) if ups+downs else 0
    return null,direction
bins=pd.qcut(np.log10(E.loc[ids,'h48']+1),20,labels=False,duplicates='drop')
null,direction=simulate(bins)
rng=np.random.default_rng(7);boot=np.array([fold(v[rng.choice(len(v),len(v),replace=True)]) for _ in range(10000)])
loo=np.array([fold(np.delete(v,j,axis=0)) for j in range(len(v))]);share=np.sort(v[:,1])[::-1];share=share/share.sum()
stats={'n':len(z),'increased':up,'decreased':down,'fraction_among_changing':frac,'fraction_all':up/len(z),'zero_h48':int((v[:,1]==0).sum()),
       'fold_with_pseudocount':obs,'fold_raw_means':v[:,1].mean()/v[:,0].mean(),
       'P_fold':(1+int((null>=obs).sum()))/(len(null)+1),'P_direction':(1+int((direction>=frac).sum()))/(len(direction)+1),
       'control_direction_median':np.median(direction),'bootstrap_gene_CI':np.quantile(boot,[.025,.975]).tolist(),
       'jackknife_range':[loo.min(),loo.max()],'top5_share':share[:5].sum(),'permutations':len(null),'bootstrap_samples':len(boot),'seed':7,
       'gene_length_min':500,'RPKM_denominator':'reads assigned to shared PC exons and introns','null_matching':'20 quantile bins of exonic count at 48 h; no replacement'}
save(pd.DataFrame({'null_fold':null,'null_increase_fraction':direction}),'intronic_null.tsv');save(pd.DataFrame({'bootstrap_fold':boot}),'intronic_bootstrap.tsv')
per=pd.DataFrame({'RPKM_h12':v[:,0],'RPKM_h48':v[:,1],'jackknife_fold':loo},index=z);save(per,'intronic_gene_diagnostics.tsv',True)
dump(stats,'summary_intronic.json');print(json.dumps(stats,indent=2),flush=True)
dump({'GO_ontology_sha256':sha(ROOT/'inputs/go-basic.obo'),'eggnog_sha256':sha(emfile),'GO_background_n':len(bg),'GO_terms_per_set':len(eligible),'multiple_testing':'BH over every eligible term including zero overlap, separately per set; metabolic BH over all module/contrast tests'},'downstream_manifest.json')
```
