## Supplementary material for "Maternal RNA dynamics and energy-store changes during early embryogenesis in the kissing bug *Rhodnius prolixus*": Data S3 - Analysis code and outputs: 04_binding_sites.py

```
"""Export candidate binding sites and a labelled synthetic technical positive control."""
import json,re,subprocess
import numpy as np
import pandas as pd
from Bio import SeqIO
from common import *
A,X,F,G,sets=load();DB=ROOT/'inputs/JASPAR2026_CORE_insects.meme';text=DB.read_text()
blocks=text.split('MOTIF ');names={'vfl','Trl','Clamp','opa','l(3)neo38','btd','Sp1','Mad','Fer1','Atf-2'}
chosen=[b for b in blocks[1:] if b.splitlines()[0].split()[1] in names]
selected=ROOT/'inputs/selected_insect_motifs.meme';selected.write_text(blocks[0]+''.join('MOTIF '+b for b in chosen))
coords=pd.read_csv(ROOT/'tables/promoter_coordinates.tsv',sep='\t').set_index(['region','gene'])
allrows=[];commands=[]
for region in ['core','upstream2k']:
    seqs={r.id:str(r.seq) for r in SeqIO.parse(ROOT/'promoters'/f'all_{region}.fa','fasta')}
    ids=sorted((set(sets['ZGA'])|set(sets['UD']))&set(seqs))
    fasta=ROOT/'promoters'/f'site_scan_{region}.fa'
    fasta.write_text(''.join(f'>{g}\n{seqs[g]}\n' for g in ids))
    path=ROOT/'promoters'/f'FIMO_{region}.tsv';log=ROOT/'logs'/f'FIMO_{region}.log'
    cmd=['fimo','--text','--thresh','0.0001','--verbosity','1',str(selected),str(fasta)];commands.append(cmd)
    with open(path,'w') as out,open(log,'w') as err:r=subprocess.run(cmd,stdout=out,stderr=err)
    if r.returncode:raise RuntimeError(log)
    sites=pd.read_csv(path,sep='\t',comment='#')
    for _,s in sites.iterrows():
        g=s['sequence_name'];r=coords.loc[(region,g)];start,stop=int(s.start),int(s.stop)
        if r.strand=='+':a,b=int(r.start0)+start-1,int(r.start0)+stop;strand=s.strand
        else:a,b=int(r.end0)-stop,int(r.end0)-start+1;strand='-' if s.strand=='+' else '+'
        allrows.append(dict(gene=g,region=region,chrom=r.chrom,start0=a,end0=b,genomic_strand=strand,motif_id=s.motif_id,motif=s.motif_alt_id,score=s.score,P_site=s['p-value'],matched_sequence=s.matched_sequence,distance_to_TSS=((a+b-1)/2-r.tss0)*(1 if r.strand=='+' else -1),ZGA=g in sets['ZGA'],transient_wave=g in sets['UD']))
save(pd.DataFrame(allrows),'candidate_binding_sites.tsv')

# Technical positive control: independent random sequences, 50% GC, 600 nt.
# 80% of positives contain one implanted canonical TAGteam; this does not measure
# biological power in Rhodnius or validate the annotation-derived TSS positions.
rng=np.random.default_rng(2026);control=[];positive=[]
for i in range(200):
    c=''.join(rng.choice(list('ACGT'),600));p=''.join(rng.choice(list('ACGT'),600))
    if i<160:p=p[:250]+'CAGGTAG'+p[257:]
    control.append(c);positive.append(p)
paths=[]
for label,seqs in [('positive',positive),('control',control)]:
    p=ROOT/'promoters'/f'technical_{label}.fa';p.write_text(''.join(f'>{label}_{i}\n{s}\n' for i,s in enumerate(seqs)));paths.append(p)
cmd=['sea','--p',str(paths[0]),'--n',str(paths[1]),'--m',str(DB),'--text','--pvalue','--thresh','1','--seed','2026','--verbosity','1'];commands.append(cmd)
with open(ROOT/'tables/technical_positive_control_SEA.tsv','w') as out,open(ROOT/'logs/technical_positive_control.log','w') as err:r=subprocess.run(cmd,stdout=out,stderr=err)
if r.returncode:raise RuntimeError('Technical SEA control failed')
dump({'commands':commands,'scope':'FIMO sequence-level candidate sites at P<1e-4, not experimentally validated occupancy; no site q-values in --text mode','technical_control':'synthetic random sequence with implanted TAGteam, never mixed with biological tests'},'binding_sites_manifest.json')
print('Candidate sites',len(allrows),'selected motifs',len(chosen))
```
