## Supplementary material for "Maternal RNA dynamics and energy-store changes during early embryogenesis in the kissing bug *Rhodnius prolixus*": Data S3 - Analysis code and outputs: 05_summarize_motifs.py

```
import json,re,subprocess,xml.etree.ElementTree as ET
import numpy as np
import pandas as pd
from common import *
status=pd.read_csv(ROOT/'tables/motif_execution_status.tsv',sep='\t')
assert (status.returncode==0).all()
frames=[]
for p in sorted((ROOT/'promoters/SEA').glob('*/sea.tsv')):
    name,seed=p.parent.name.rsplit('_seed',1)
    region=next(x for x in ['core_outerTSS','upstream2k','upstream5k','core'] if name.endswith('_'+x))
    group=name[:-(len(region)+1)]
    d=pd.read_csv(p,sep='\t',comment='#');d=d[d.ID.notna()].copy();d['set']=group;d['region']=region;d['seed']=int(seed)
    assert len(d)==296,(p,len(d))
    frames.append(d)
D=pd.concat(frames,ignore_index=True)
for seed in D.seed.unique():
    ix=(D.seed==seed)&D.region.isin(['core','upstream2k']);D.loc[ix,'q_across_primary_tests']=bh(D.loc[ix,'PVALUE'])
    ix=(D.seed==seed)&~D.region.isin(['core','upstream2k']);D.loc[ix,'q_across_sensitivity_tests']=bh(D.loc[ix,'PVALUE'])
save(D,'SEA_all_motifs.tsv')
rows=[]
for (group,region,mid),d in D.groupby(['set','region','ID']):
    rows.append(dict(set=group,region=region,motif_id=mid,motif=d.ALT_ID.iloc[0],min_q=d.QVALUE.min(),max_q=d.QVALUE.max(),seeds_q_below_005=int((d.QVALUE<.05).sum()),min_ratio=d.ENR_RATIO.min(),max_ratio=d.ENR_RATIO.max(),min_global_q=d.q_across_primary_tests.min()))
save(pd.DataFrame(rows),'SEA_control_seed_sensitivity.tsv')
st=[]
for p in sorted((ROOT/'promoters/STREME').glob('*/streme.xml')):
    root=ET.parse(p).getroot()
    for m in root.findall('.//motif'):
        st.append(dict(run=p.parent.name,motif=m.get('id'),width=int(m.get('width')),train_P=float(m.get('train_pvalue')),test_P=float(m.get('test_pvalue')),test_E=float(m.get('test_evalue'))))
    # Tomtom annotates sequence similarity; it does not identify the bound protein.
    cmd=['tomtom','-text','-no-ssc','-min-overlap','5','-dist','pearson','-thresh','0.05',str(p.parent/'streme.txt'),str(ROOT/'inputs/JASPAR2026_CORE_insects.meme')]
    with open(p.parent/'tomtom.tsv','w') as out,open(ROOT/'logs'/f'tomtom_{p.parent.name}.log','w') as err:r=subprocess.run(cmd,stdout=out,stderr=err)
    if r.returncode:raise RuntimeError('Tomtom failed: '+str(p))
S=pd.DataFrame(st);save(S,'STREME_discovery.tsv')
K=pd.read_csv(ROOT/'tables/kmer_enrichment.tsv',sep='\t')
P=pd.read_csv(ROOT/'tables/technical_positive_control_SEA.tsv',sep='\t',comment='#')
pos=P[P.ALT_ID=='vfl'].iloc[0];assert pos.QVALUE<.05
B=pd.read_csv(ROOT/'tables/promoter_control_balance.tsv',sep='\t')
summary={'SEA_primary_seed7_significant_within_run':D[(D.seed==7)&D.region.isin(['core','upstream2k'])&(D.QVALUE<.05)][['set','region','ALT_ID','ENR_RATIO','PVALUE','QVALUE','q_across_primary_tests']].to_dict('records'),
         'SEA_primary_seed7_significant_across_tests':int(((D.seed==7)&(D.q_across_primary_tests<.05)).sum()),
         'Zelda_seed7':D[(D.seed==7)&(D.ALT_ID=='vfl')][['set','region','ENR_RATIO','QVALUE']].to_dict('records'),
         'STREME_min_test_E':S.test_E.min(),'STREME_tests':len(S),'technical_Zelda_Q':pos.QVALUE,
         'kmer_seed7_significant':K[(K.seed==7)&(K.q_global<.05)].to_dict('records'),
         'primary_balance_max_abs_GC_SMD':B[B.region.isin(['core','upstream2k'])].GC_SMD.abs().max(),
         'motif_database_profiles':296,'SEA_runs':int((status.tool=='SEA').sum()),'STREME_runs':int((status.tool=='STREME').sum())}
dump(summary,'summary_motifs.json');print(json.dumps(summary,indent=2))
```
