## Supplementary material for "Maternal RNA dynamics and energy-store changes during early embryogenesis in the kissing bug *Rhodnius prolixus*": Data S3 - Analysis code and outputs: 06_figures.py

```
"""All quantitative panels are generated exclusively from the synchronized tables."""
import json,textwrap
import numpy as np
import pandas as pd
import matplotlib
matplotlib.use('Agg')
import matplotlib.pyplot as plt
from matplotlib.gridspec import GridSpec
from common import *
A,X,F,G,sets=load();FIG=ROOT/'figures'
plt.rcParams.update({'font.family':'DejaVu Sans','font.size':9,'axes.spines.top':False,'axes.spines.right':False,'pdf.fonttype':42,'svg.fonttype':'none'})
orange='#CF6500';blue='#0072B2';grey='#BFC5CA';green='#009E73'
labels={'Un':'Early increase','UD':'Transient increase','nU':'Late increase','Dn':'Early decrease','nD':'Late decrease','DU':'Transient decrease','ZGA':'Candidate ZGA','early_up':'Early up','early_down':'Early down','late_up':'Late up','late_down':'Late down','maternal_decay':'Maternal decline'}
def finish(fig,name):
    fig.savefig(FIG/(name+'.png'),dpi=240,bbox_inches='tight',pad_inches=0.15,facecolor='white')
    fig.savefig(FIG/(name+'.pdf'),bbox_inches='tight',pad_inches=0.15);plt.close(fig)
def tag(ax,t):ax.text(-.12,1.08,t,transform=ax.transAxes,fontweight='bold',fontsize=13)
def table(name):return pd.read_csv(ROOT/'tables'/name,sep='\t')

fig,ax=plt.subplots(2,2,figsize=(8.2,6.8),layout='constrained')
for a,first,last,score,title in [(ax[0,0],'RPKM_UNF','RPKM_0_6','gfold_early','UNF to 0–6 h'),(ax[0,1],'RPKM_0_6','RPKM_6_12','gfold_late','0–6 h to 6–12 h')]:
    a.scatter(np.log10(G[first]+.1),np.log10(G[last]+.1),c=np.where(G[score]>0,orange,np.where(G[score]<0,blue,grey)),s=3,rasterized=True)
    a.plot([-1,5],[-1,5],ls='--',lw=.6,c='black');a.set(xlabel=f'{first.removeprefix("RPKM_")} log10(RPKM + 0.1)',ylabel=f'{last.removeprefix("RPKM_")} log10(RPKM + 0.1)',title=title)
    a.text(.02,.93,f'Up {(G[score]>0).sum()} | Down {(G[score]<0).sum()}',transform=a.transAxes,fontsize=9)
counts=[len(sets[x]) for x in ['early_up','early_down','late_up','late_down']]
ax[1,0].barh(range(4),counts,color=[orange,blue,orange,blue]);ax[1,0].set_yticks(range(4),['Early up','Early down','Late up','Late down']);ax[1,0].invert_yaxis();ax[1,0].set_xlabel('Genes with nonzero GFOLD')
for i,n in enumerate(counts):ax[1,0].text(n+5,i,str(n),va='center')
codes=['Un','UD','nU','Dn','nD','DU'];ys=[[0,1,1],[0,1,0],[0,0,1],[1,0,0],[1,1,0],[1,0,1]]
for i,(code,yy) in enumerate(zip(codes,ys)):
    ax[1,1].plot([0,.4,.8],np.array(yy)*.25-i,marker='o',lw=2,color=orange if i<3 else blue)
    ax[1,1].text(1,-i+.12,f'{len(sets[code])}  {labels[code]}',va='center',fontsize=9)
ax[1,1].set_xlim(-.1,3.4);ax[1,1].set_yticks([]);ax[1,1].set_xticks([0,.4,.8],['UNF','0–6','6–12']);ax[1,1].set_title('Operational temporal classes')
for a,t in zip(ax.ravel(),'ABCD'):tag(a,t)
finish(fig,'Figure1_early_RNA_changes')

GO=table('GO_enrichment.tsv');selected=[];order=['early_up','UD','early_down','late_up','late_down']
for s in order:
    for t in GO[(GO['set']==s)&GO.nonredundant&(GO.k>=5)].sort_values('q').head(4).GO:
        if t not in selected:selected.append(t)
names=GO.drop_duplicates('GO').set_index('GO').term
fig,ax=plt.subplots(figsize=(8.7,max(4.5,.32*len(selected)+1.8)),layout='constrained')
for yi,t in enumerate(selected):
    ax.axhline(yi,c='#EEEEEE',lw=.7,zorder=0)
    for xi,s in enumerate(order):
        r=GO[(GO.GO==t)&(GO['set']==s)].iloc[0]
        if r.q<.05:im=ax.scatter(xi,yi,s=r.k*5,c=-np.log10(r.q),cmap='Blues',vmin=1.3,vmax=7,edgecolors='#555555',lw=.3)
ax.set_yticks(range(len(selected)),[textwrap.fill(names[t],48) for t in selected]);ax.set_xticks(range(5),['Early up','Transient\nincrease','Early down','Late up','Late down']);ax.invert_yaxis();ax.set_xlim(-.5,4.5);ax.set_title('GO enrichment after testing all eligible terms')
fig.colorbar(im,ax=ax,fraction=.035,pad=.03,label='−log10 FDR')
for n in [5,20,50]:ax.scatter([],[],s=n*5,facecolors='white',edgecolors='#555',label=str(n))
ax.legend(title='Genes',bbox_to_anchor=(1.15,1),loc='upper left',frameon=False)
finish(fig,'Figure2_GO')

M=table('metabolic_gene_expression.tsv').set_index('gene');MS=table('metabolic_module_tests.tsv')
fig,axs=plt.subplots(1,2,figsize=(8.5,3.8),layout='constrained')
cols=['our_UNF','our_0_6','our_6_12']
for module,color in [('glycogen',green),('trehalose',blue),('lipase','#CC79A7'),('lipogenesis',orange)]:
    ids=sorted(set(M.index[M.module==module]));v=A.loc[ids,cols].div(A.loc[ids,'our_UNF']+1,axis=0)
    # Fold changes use +1 on both sides, consistent with table methods.
    v=(A.loc[ids,cols]+1).div(A.loc[ids,'our_UNF']+1,axis=0)
    axs[0].plot(range(3),v.median(),marker='o',color=color,label=f'{module} (n={len(ids)})')
axs[0].axhline(1,c='#999',lw=.7);axs[0].set_xticks(range(3),['UNF','0–6 h','6–12 h']);axs[0].set_ylabel('Median (TPM + 1) ratio to UNF');axs[0].legend(fontsize=8,frameon=False,loc='upper center',bbox_to_anchor=(.5,-.16),ncol=2);axs[0].set_title('Metabolic RNA modules')
ox=set(M.index[M.module=='oxphos']);bg=set(A.index[A[cols].max(axis=1)>=1])-ox;data=[]
for first,last in zip(cols[:-1],cols[1:]):
    for ids in [bg,ox]:data.append(np.log2((A.loc[sorted(ids),last]+1)/(A.loc[sorted(ids),first]+1)))
bp=axs[1].boxplot(data,patch_artist=True,showfliers=False)
for box,c in zip(bp['boxes'],[grey,blue,grey,orange]):box.set_facecolor(c)
axs[1].set_xticks([1.5,3.5],['UNF → 0–6 h','0–6 → 6–12 h']);axs[1].set_ylabel('log2[(TPM later + 1)/(TPM earlier + 1)]');axs[1].set_title('OXPHOS versus other expressed genes')
for pos,contrast in [(1.5,'our_0_6_vs_our_UNF'),(3.5,'our_6_12_vs_our_0_6')]:
    q=MS[(MS.module=='oxphos')&(MS.contrast==contrast)].q.iloc[0];axs[1].text(pos,.95,f'q={q:.1e}',transform=axs[1].get_xaxis_transform(),ha='center',fontsize=8)
tag(axs[0],'D');tag(axs[1],'E');finish(fig,'Figure3_metabolic_RNA')

fig=plt.figure(figsize=(8.5,10));gs=GridSpec(3,2,figure=fig,height_ratios=[1,1.8,1],hspace=.55,wspace=.42,left=.16,right=.96,bottom=.06,top=.95)
a=fig.add_subplot(gs[0,0]);b=fig.add_subplot(gs[0,1]);c=fig.add_subplot(gs[1,:]);d=fig.add_subplot(gs[2,:])
acols=cols+['h12','h24','h48'];labs=['UNF','0–6 h','6–12 h','12 h (P)','24 h (P)','48 h (P)']
C=np.log2(A[acols]+1).corr(method='spearman');im=a.imshow(C,cmap='viridis',vmin=.7,vmax=1)
a.set_xticks(range(6),labs,rotation=45,ha='right',fontsize=7);a.set_yticks(range(6),labs,fontsize=7)
for i in range(6):
    for j in range(6):a.text(j,i,f'{C.iloc[i,j]:.2f}',ha='center',va='center',fontsize=6,color='white' if C.iloc[i,j]<.9 else 'black')
a.set_title('Cross-study similarity');fig.colorbar(im,ax=a,fraction=.035,pad=.03)
O=table('threshold_crossings.tsv');o=O[(O['set']=='ZGA')&(O.threshold==5)&(O.stage!='never')]
b.bar(range(3),o.n,color=orange);b.set_xticks(range(3),['12 h','24 h','48 h']);b.set_ylabel('Candidate genes');b.set_title('First observed ≥5 TPM')
for i,n in enumerate(o.n):b.text(i,n+3,str(n),ha='center')
markers=[('twist','gene-LOC141449294'),('esg / snail-family','gene-esg'),('Dichaete','gene-LOC141455696'),('hairy-family','gene-LOC141446787'),('odd-skipped','gene-LOC141451858'),('sloppy-paired-like','gene-LOC141456789'),('caudal','gene-LOC141461734'),('even-skipped','gene-LOC141453725'),('runt','gene-LOC141450740'),('cabeza','gene-caz'),('RpS2','gene-RpS2'),('Zelda','gene-LOC141448870'),('GAF / Trl','gene-Trl'),('CLAMP','gene-LOC141450552'),('pumilio','gene-pum'),('brain tumor','gene-brat')]
markers=[(n,g) for n,g in markers if g in A.index];V=A.loc[[g for n,g in markers],acols];save(V.assign(marker=[n for n,g in markers]),'marker_expression.tsv',True)
im=c.imshow(np.log10(V+1),cmap='magma',aspect='auto');c.set_yticks(range(len(markers)),[n for n,g in markers],fontsize=8);c.set_xticks(range(6),labs,fontsize=8);c.axvline(2.5,c='white',lw=2)
for i in range(len(V)):
    for j in range(6):
        v=V.iloc[i,j];txt='<0.1' if 0<v<.1 else (f'{v:.1f}' if v<10 else f'{v:.0f}')
        c.text(j,i,txt,ha='center',va='center',fontsize=6,color='white' if np.log10(v+1)<2.5 else 'black')
c.set_title('Selected markers and maternal regulators');fig.colorbar(im,ax=c,fraction=.025,pad=.03,label='log10(TPM + 1)')
T=table('late_trajectories.tsv')
for name in ['Un','UD','nU','Dn','nD','DU','ZGA']:
    t=T[T['set']==name];d.plot([12,24,48],t['median'],marker='o',lw=2 if name=='ZGA' else 1,label=labels[name])
d.set(xlabel='Hours after oviposition in public series',ylabel='Median log2 ratio to 12 h');d.legend(ncol=3,fontsize=7,frameon=False);d.axhline(0,c='#aaa',lw=.6)
for aa,l in zip([a,b,c,d],'ABCD'):tag(aa,l)
finish(fig,'Figure4_candidate_expression')

SEA=table('SEA_all_motifs.tsv');K=table('kmer_enrichment.tsv');ST=table('STREME_discovery.tsv')
fig,axs=plt.subplots(2,2,figsize=(8.8,7.8),layout='constrained')
ml=['vfl','Trl','Clamp','opa','l(3)neo38','Spps','btd','Sp1','Mad','Atf-2'];groups=['early_up','UD','early_down','late_up','late_down','ZGA','maternal_decay']
for ax,reg in zip(axs[0],['upstream2k','core']):
    mat=np.full((len(ml),len(groups)),np.nan)
    for i,m in enumerate(ml):
        for j,g in enumerate(groups):
            row=SEA[(SEA.seed==7)&(SEA.region==reg)&(SEA['set']==g)&(SEA.ALT_ID==m)].iloc[0];mat[i,j]=np.log2(max(row.ENR_RATIO,.01))
            if row.QVALUE<.05:ax.text(j,i,'*',ha='center',va='center',fontsize=12)
    im=ax.imshow(mat,cmap='RdBu_r',vmin=-1.5,vmax=1.5,aspect='auto');ax.set_yticks(range(len(ml)),ml);ax.set_xticks(range(len(groups)),[labels[g] for g in groups],rotation=45,ha='right',fontsize=7);ax.set_title('2 kb upstream' if reg=='upstream2k' else 'Core −500/+100 bp')
fig.colorbar(im,ax=list(axs[0]),fraction=.025,pad=.02,label='SEA log2 enrichment ratio')
kc=K[(K.seed==7)&(K.region=='core')&(K['set']=='ZGA')].set_index('motif');mot=['TAGteam','GAF_GAGAG','GA_repeat_4','CT_repeat_5','GC_box'];xs=np.arange(len(mot))
axs[1,0].bar(xs-.18,kc.loc[mot,'pct_target'],.36,color=orange,label='Candidates');axs[1,0].bar(xs+.18,kc.loc[mot,'pct_control'],.36,color=grey,label='Matched controls');axs[1,0].set_xticks(xs,['TAGteam','GAGAG','(GA)4','(CT)5','GC box'],rotation=30,ha='right');axs[1,0].set_ylabel('Promoters with an exact site (%)');axs[1,0].set_title('Both-strand overlapping k-mers');axs[1,0].legend(frameon=False,fontsize=8)
ss=ST.groupby('run').test_E.min().sort_index();axs[1,1].scatter(ss.values,range(len(ss)),color=green,s=45);axs[1,1].set_xscale('log');axs[1,1].axvline(.05,c='black',ls='--',lw=.8);axs[1,1].set_yticks(range(len(ss)),[x.replace('_seed7','').replace('upstream2k','2 kb').replace('_',' ') for x in ss.index],fontsize=8);axs[1,1].set_xlabel('Minimum held-out STREME E-value');axs[1,1].set_title('De novo searches (five motifs per run)');axs[1,1].set_xlim(.025,max(ss)*2)
for ax,l in zip(axs.ravel(),'ABCD'):tag(ax,l)
finish(fig,'Figure5_promoter_motifs')

# QC is based on all normalized library profiles; inclusion in QC is not inclusion in inference.
fig,axs=plt.subplots(1,2,figsize=(8.7,4.8),layout='constrained')
for ax,libraries,title in [(axs[0],list(X.columns),'All libraries'),(axs[1],['onf5','onf6','E9','D','E','P_h12','P_h24','P_h48'],'Primary retained libraries')]:
    D=np.log2(X[libraries]+1);D=D.loc[(X[libraries]>=1).sum(axis=1)>=2];D=D.loc[D.var(axis=1).nlargest(2000).index].T
    mat=D-D.mean(axis=0);u,s,v=np.linalg.svd(mat,full_matrices=False);xy=u[:,:2]*s[:2];var=s*s/(s*s).sum()
    for i,name in enumerate(libraries):
        color=grey if name in ['F1','F2','P_UNF','P_h0'] else (orange if name.startswith('P_') else blue)
        ax.scatter(*xy[i],c=color,marker='s' if name.startswith('P_') else 'o',s=45)
        offsets={'onf5':(15,-32),'onf6':(15,27),'E9':(15,44),'D':(15,-14),'E':(15,10),'F1':(7,22),'F2':(7,5)}
        offset=offsets.get(name,(6,8));ax.annotate(name,xy[i],xytext=offset,textcoords='offset points',fontsize=7,arrowprops=dict(arrowstyle='-',lw=.4,color='#888888'))
    ax.set(xlabel=f'PC1 ({100*var[0]:.1f}%)',ylabel=f'PC2 ({100*var[1]:.1f}%)',title=title);ax.margins(.25)
finish(fig,'FigureS1_library_QC')

stats=json.loads((ROOT/'tables/summary_intronic.json').read_text());N=table('intronic_null.tsv');B=table('intronic_bootstrap.tsv');IG=table('intronic_group_summary.tsv');PG=table('intronic_gene_diagnostics.tsv')
fig,axs=plt.subplots(2,2,figsize=(8.4,6.8),layout='constrained')
for g,c in [('stable',grey),('maternal_decay',blue),('ZGA',orange),('UD',green)]:
    t=IG[IG['set']==g];axs[0,0].plot([12,24,48],t.mean_RPKM,marker='o',c=c,label=f'{g} (n={t.n.iloc[0]})')
axs[0,0].set_yscale('log');axs[0,0].set(xlabel='Hours after oviposition',ylabel='Mean intronic RPKM');axs[0,0].legend(frameon=False,fontsize=7)
axs[0,1].hist(np.log2(N.null_fold),bins=40,color=grey);axs[0,1].axvline(np.log2(stats['fold_with_pseudocount']),c=orange);axs[0,1].set(xlabel='log2 intronic ratio 48 h / 12 h',ylabel='Matched sets',title=f'P = {stats["P_fold"]:.3f}; 20,000 sets')
axs[1,0].hist(100*N.null_increase_fraction,bins=35,color=grey);axs[1,0].axvline(100*stats['fraction_among_changing'],c=orange);axs[1,0].set(xlabel='Increases among genes with a change (%)',ylabel='Matched sets',title=f'79 increases / 85 changes; P = {stats["P_direction"]:.4f}')
share=np.sort(PG.RPKM_h48.to_numpy())[::-1];axs[1,1].plot(np.arange(1,len(share)+1),100*np.cumsum(share)/share.sum(),c=orange);axs[1,1].set_xscale('log');axs[1,1].set(xlabel='Candidate genes ranked by intronic signal',ylabel='Cumulative 48 h signal (%)');axs[1,1].text(.06,.1,f'5 genes: {100*stats["top5_share"]:.1f}%\n244/326 have zero signal at 48 h',transform=axs[1,1].transAxes,fontsize=8)
for ax,l in zip(axs.ravel(),'ABCD'):tag(ax,l)
finish(fig,'FigureS2_intronic_signal')

fig,axs=plt.subplots(1,3,figsize=(9,4.8),layout='constrained');ar=table('architecture_tests.tsv')
for ax,feature,title in zip(axs,['gene_span','introns','utr3'],['Gene span (nt)','Representative transcript introns','Representative 3′UTR (nt)']):
    data=[]
    for name in ['UD','nonDEG_expressed','ZGA','maternal_expressed']:
        v=F.loc[sorted(set(sets[name])&set(F.index)),feature].dropna();v=v[v>0] if feature=='utr3' else v;data.append(v)
    bp=ax.boxplot(data,showfliers=False,patch_artist=True)
    for box,c in zip(bp['boxes'],[green,grey,orange,grey]):box.set_facecolor(c)
    ax.set_xticks(range(1,5),['Transient','Non-DEG','Candidate\nZGA','Maternal'],rotation=30,ha='right');ax.set_title(title,fontsize=9)
    if feature!='introns':ax.set_yscale('log')
    for i,v in enumerate(data):ax.text(i+1,.98,f'n={len(v)}',transform=ax.get_xaxis_transform(),ha='center',va='top',fontsize=6)
finish(fig,'FigureS3_gene_architecture')

ss=table('ZGA_definition_sensitivity.tsv');fig,ax=plt.subplots(figsize=(8,4.7),layout='constrained');y=np.arange(len(ss));ax.barh(y,ss.n_sharp,color=orange,label='Sharp onset');ax.barh(y,ss.n_gradual,left=ss.n_sharp,color=blue,label='Gradual increase');ax.set_yticks(y,['Primary group means','All individual early libraries','24 h endpoint','Include public UNF','Include public UNF and 0 h']);ax.invert_yaxis();ax.set_xlabel('Candidate genes');ax.legend(frameon=False)
for i,n in enumerate(ss.n_total):ax.text(n+3,i,str(n),va='center')
finish(fig,'FigureS4_candidate_sensitivity')
print('Figures generated from synchronized tables')
```
