## Supplementary material for "Maternal RNA dynamics and energy-store changes during early embryogenesis in the kissing bug *Rhodnius prolixus*": Data S3 - Analysis code and outputs: 08_refgene_stability.py

```
"""Reference-gene stability of EF1 and Histone H3 for the RT-qPCR normalization.

Re-implements, directly in Python from the published formulas, the three
classic reference-gene stability statistics (BestKeeper, Pfaffl et al. 2004;
geNorm, Vandesompele et al. 2002; NormFinder, Andersen et al. 2004) on the Ct
values extracted from the project's raw qPCR spreadsheet
(qPCR_versao_atual.xlsx, sheet 'deltact'). This is NOT a run of the original
Excel/VBA tools (they are not command-line-scriptable); it reproduces their
public formulas so the comparison is transparent and reproducible.

Input: tables/qpcr_EF1_H3_Ct.tsv (stage, sample, Ct_H3, Ct_EF1).
Output: figures/FigureS5_refgene_stability.png/.pdf,
        tables/refgene_stability_stats.tsv
"""
import numpy as np
import pandas as pd
import matplotlib
matplotlib.use('Agg')
import matplotlib.pyplot as plt
from common import ROOT

plt.rcParams.update({'font.family': 'DejaVu Sans', 'font.size': 9,
                      'axes.spines.top': False, 'axes.spines.right': False,
                      'pdf.fonttype': 42, 'svg.fonttype': 'none'})
orange = '#CF6500'; blue = '#0072B2'; grey = '#BFC5CA'; green = '#009E73'
STAGE_ORDER = ['UNF', 'FE_0_6h', 'FE_6_12h']
STAGE_LABEL = {'UNF': 'UNF', 'FE_0_6h': 'FE 0–6 h', 'FE_6_12h': 'FE 6–12 h'}

df = pd.read_csv(ROOT / 'tables' / 'qpcr_EF1_H3_Ct.tsv', sep='\t')
df['stage'] = pd.Categorical(df['stage'], STAGE_ORDER, ordered=True)

OUTLIER = ('FE_0_6h', 'N2')  # Ct_H3 = 18.98 versus a stage median of ~13.8


def bestkeeper(ct):
    """SD and CV(%) of Ct across all samples; BestKeeper flags SD[Ct] > 1 as inconsistent."""
    return pd.Series({'mean_Ct': ct.mean(), 'SD_Ct': ct.std(ddof=1),
                       'CV_pct': ct.std(ddof=1) / ct.mean() * 100})


def genorm_M(ct_a, ct_b):
    """Pairwise variation V = SD of the Ct difference between two candidates (log2 scale);
    with exactly two candidates, M(gene) = V for both (Vandesompele et al. 2002)."""
    return (ct_a - ct_b).std(ddof=1)


def normfinder_stability(values, groups):
    """One-way random-effects variance-component decomposition per gene, following the
    intra-/inter-group logic of Andersen et al. 2004 (NormFinder). Returns the pooled
    within-group SD, the (non-negative) between-group variance component, and the
    combined stability value (sqrt of their sum) -- lower is more stable."""
    d = pd.DataFrame({'v': values, 'g': groups})
    gmeans = d.groupby('g')['v'].mean()
    n = d.groupby('g')['v'].size()
    K = len(gmeans)
    N = len(d)
    within_ss = sum(((d.loc[d.g == g, 'v'] - gmeans[g]) ** 2).sum() for g in gmeans.index)
    ms_within = within_ss / (N - K)
    grand_mean = (gmeans * n).sum() / N
    ms_between = (n * (gmeans - grand_mean) ** 2).sum() / (K - 1)
    n0 = (N - (n ** 2).sum() / N) / (K - 1)
    var_between = max(0.0, (ms_between - ms_within) / n0)
    stability = np.sqrt(var_between + ms_within / n.mean())
    return {'within_group_SD': np.sqrt(ms_within), 'between_group_var': var_between,
            'stability_value': stability}


rows = []
for label, sub in [('All samples (n=22)', df),
                    ('Excluding FE 0–6 h / N2 outlier (n=21)',
                     df[~((df.stage == OUTLIER[0]) & (df['sample'] == OUTLIER[1]))])]:
    for gene, col in [('H3', 'Ct_H3'), ('EF1', 'Ct_EF1')]:
        bk = bestkeeper(sub[col])
        nf = normfinder_stability(sub[col].values, sub['stage'].astype(str).values)
        rows.append({'dataset': label, 'gene': gene, **bk.to_dict(), **nf})
    M = genorm_M(sub['Ct_H3'], sub['Ct_EF1'])
    for gene in ('H3', 'EF1'):
        rows[-1 if gene == 'EF1' else -2]['geNorm_M'] = M
stats = pd.DataFrame(rows)
stats.to_csv(ROOT / 'tables' / 'refgene_stability_stats.tsv', sep='\t', index=False)
print(stats.to_string(index=False))

# ---------------------------------------------------------------------- figure
fig = plt.figure(figsize=(8.2, 7.6), layout='constrained')
gs = fig.add_gridspec(2, 2)
ax_ct = fig.add_subplot(gs[0, :])
ax_bk = fig.add_subplot(gs[1, 0])
ax_nf = fig.add_subplot(gs[1, 1])


def tag(ax, t, y=1.06):
    ax.text(-.10, y, t, transform=ax.transAxes, fontweight='bold', fontsize=13)


# Panel A: raw Ct per gene per stage, samples as points, outlier flagged
x0 = {'UNF': 0, 'FE_0_6h': 1, 'FE_6_12h': 2}
for gi, (gene, col, color) in enumerate([('H3', 'Ct_H3', green), ('EF1', 'Ct_EF1', orange)]):
    for stage in STAGE_ORDER:
        sub = df[df.stage == stage]
        jitter = np.random.default_rng(7).uniform(-.12, .12, len(sub)) + gi * 0.28 - 0.14
        is_out = (sub.stage == OUTLIER[0]) & (sub['sample'] == OUTLIER[1])
        ax_ct.scatter(x0[stage] + jitter, sub[col], color=color, s=26,
                      edgecolors=np.where(is_out, 'red', 'none'), linewidths=1.3,
                      zorder=3, label=gene if stage == 'UNF' else None)
        ax_ct.plot([x0[stage] + gi * 0.28 - 0.14 - .18, x0[stage] + gi * 0.28 - 0.14 + .18],
                   [sub[col].median()] * 2, color=color, lw=2, zorder=2)
ax_ct.set_xticks([0, 1, 2], [STAGE_LABEL[s] for s in STAGE_ORDER])
ax_ct.set_ylabel('Ct')
ax_ct.legend(frameon=False, loc='upper left')
ax_ct.annotate('outlier\n(FE 0–6 h, N2)', xy=(1 + 0.14, 18.98), xytext=(1.55, 20.5),
               fontsize=8, color='red', ha='left',
               arrowprops=dict(arrowstyle='-', color='red', lw=.8))
ax_ct.set_title('Raw Ct values by stage')
tag(ax_ct, 'A')

# Panel B: BestKeeper SD[Ct] and geNorm M, with/without the outlier
labels_ds = ['All samples', 'Excluding outlier']
width = 0.35
xpos = np.arange(2)
sd_h3 = [stats[(stats.dataset.str.startswith(l[:3])) & (stats.gene == 'H3')].SD_Ct.iloc[0]
         if False else None for l in labels_ds]
sd = {'H3': [stats.iloc[0].SD_Ct, stats.iloc[2].SD_Ct], 'EF1': [stats.iloc[1].SD_Ct, stats.iloc[3].SD_Ct]}
m = {'H3': [stats.iloc[0].geNorm_M, stats.iloc[2].geNorm_M], 'EF1': [stats.iloc[1].geNorm_M, stats.iloc[3].geNorm_M]}
ax_bk.bar(xpos - width / 2, sd['H3'], width, color=green, label='H3 (SD[Ct])')
ax_bk.bar(xpos + width / 2, sd['EF1'], width, color=orange, label='EF1 (SD[Ct])')
ax_bk.axhline(1.0, ls='--', lw=1, color='black')
ax_bk.set_xticks(xpos, labels_ds)
ax_bk.set_ylabel('BestKeeper SD[Ct]')
ax_bk.set_ylim(0, 1.35)
ax2 = ax_bk.twinx()
ax2.plot(xpos, m['H3'], marker='D', color='black', ls=':', lw=1, ms=5, label='geNorm M (H3=EF1, paired)')
ax2.set_ylabel('geNorm M value (pairwise, EF1 vs H3)')
ax2.set_ylim(0, max(m['H3'] + m['EF1']) * 1.3)
h1, l1 = ax_bk.get_legend_handles_labels()
h2, l2 = ax2.get_legend_handles_labels()
ax2.legend(h1 + h2, l1 + l2, frameon=False, fontsize=8, loc='upper center', bbox_to_anchor=(.5, -.18), ncol=2)
ax_bk.set_title('BestKeeper / geNorm')
tag(ax_bk, 'B')

# Panel C: NormFinder-style stability (within-group SD stacked with between-group component)
sv_within = {'H3': [stats.iloc[0].within_group_SD, stats.iloc[2].within_group_SD],
             'EF1': [stats.iloc[1].within_group_SD, stats.iloc[3].within_group_SD]}
sv_between = {'H3': [np.sqrt(stats.iloc[0].between_group_var), np.sqrt(stats.iloc[2].between_group_var)],
              'EF1': [np.sqrt(stats.iloc[1].between_group_var), np.sqrt(stats.iloc[3].between_group_var)]}
xpos2 = np.arange(2)
for off, gene, c1, c2 in [(-width / 2, 'H3', green, '#7CC9A6'), (width / 2, 'EF1', orange, '#E8A868')]:
    ax_nf.bar(xpos2 + off, sv_within[gene], width, color=c1, label=f'{gene} within-group SD')
    ax_nf.bar(xpos2 + off, sv_between[gene], width, bottom=sv_within[gene], color=c2,
              label=f'{gene} between-group component')
ax_nf.set_xticks(xpos2, labels_ds)
ax_nf.set_ylabel('Ct units')
ax_nf.set_title('NormFinder-style stability')
ax_nf.legend(frameon=False, fontsize=8, loc='upper center', bbox_to_anchor=(.5, -.18), ncol=2)
tag(ax_nf, 'C')

fig.savefig(ROOT / 'figures' / 'FigureS5_refgene_stability.png', dpi=240, bbox_inches='tight', pad_inches=0.15, facecolor='white')
fig.savefig(ROOT / 'figures' / 'FigureS5_refgene_stability.pdf', bbox_inches='tight', pad_inches=0.15)
plt.close(fig)
print('\nWrote figures/FigureS5_refgene_stability.png/.pdf')
```
