## Supplementary material for "Maternal RNA dynamics and energy-store changes during early embryogenesis in the kissing bug *Rhodnius prolixus*": Data S3 - Analysis code and outputs: 09_qpcr_normalization_sensitivity.py

```
"""Sensitivity of the RT-qPCR vs RNA-seq comparison (Fig. 3) to the reference-gene
choice: EF-1 only (as currently used in the manuscript) versus Histone H3 only
versus their geometric mean (as in the original 2019-2021 analysis).

Reads tables/qpcr_target_ref_Ct_merged.tsv (per-sample raw Ct for the 21 target
assays plus H3 and EF1, extracted from the project's raw qPCR spreadsheet) and
tables/qpcr_fc_by_normalization_scheme.tsv (log2FC per gene x contrast x scheme,
merged with the RNA-seq log2FC and status columns from the existing EF1-only
comparison table). Produces FigureS6_qpcr_normalization_sensitivity.png/.pdf and
a stats table (tables/qpcr_scheme_correlations.tsv).

Key point demonstrated here: replacing the normalizer only adds, within each
contrast, the SAME constant shift to every assay's log2FC (the differential
drift of the reference gene(s) between the two conditions) -- so Spearman rho
against RNA-seq is expected to be essentially unaffected (rank invariant to a
constant shift), while the sign and magnitude of individual, small fold changes
can change.
"""
import numpy as np
import pandas as pd
import matplotlib
matplotlib.use('Agg')
import matplotlib.pyplot as plt
from scipy.stats import spearmanr
from common import ROOT

plt.rcParams.update({'font.family': 'DejaVu Sans', 'font.size': 9,
                      'axes.spines.top': False, 'axes.spines.right': False,
                      'pdf.fonttype': 42, 'svg.fonttype': 'none'})
orange = '#CF6500'; blue = '#0072B2'; green = '#009E73'; grey = '#BFC5CA'
SCHEME_COLOR = {'EF1': orange, 'H3': green, 'geomean': blue}
SCHEME_LABEL = {'EF1': 'EF-1 only (current)', 'H3': 'Histone H3 only', 'geomean': 'Geometric mean H3+EF1'}
CONTRASTS = ['0–6 h / não fertilizado', '6–12 h / 0–6 h', '6–12 h / não fertilizado']
CONTRAST_LABEL = {'0–6 h / não fertilizado': 'FE 0–6 h / UNF',
                   '6–12 h / 0–6 h': 'FE 6–12 h / FE 0–6 h',
                   '6–12 h / não fertilizado': 'FE 6–12 h / UNF'}
schemes = ['EF1', 'H3', 'geomean']

fc = pd.read_csv(ROOT / 'tables' / 'qpcr_fc_by_normalization_scheme.tsv', sep='\t')
uniq = fc[fc.status == 'alvo único'].copy()

# ---------------------------------------------------------------- correlations
rows = []
for label in CONTRASTS:
    sub = uniq[uniq.comparison == label]
    row = {'comparison': label, 'n': sub.rnaseq_log2fc.notna().sum()}
    for s in schemes:
        d = sub[['rnaseq_log2fc', f'log2fc_{s}']].dropna()
        rho, p = spearmanr(d[f'log2fc_{s}'], d.rnaseq_log2fc) if len(d) >= 3 else (np.nan, np.nan)
        agree = (np.sign(d[f'log2fc_{s}']) == np.sign(d.rnaseq_log2fc)).mean() if len(d) >= 3 else np.nan
        row[f'rho_{s}'] = rho; row[f'sign_agree_{s}'] = agree
    rows.append(row)
res = pd.DataFrame(rows)
res.to_csv(ROOT / 'tables' / 'qpcr_scheme_correlations.tsv', sep='\t', index=False)
print(res.to_string(index=False))

# ---------------------------------------------------------------------- figure
fig = plt.figure(figsize=(9.5, 7.6), layout='constrained')
gs = fig.add_gridspec(2, 2)
ax_a = fig.add_subplot(gs[0, 0])
ax_b = fig.add_subplot(gs[0, 1])
ax_c = fig.add_subplot(gs[1, 0])
ax_d = fig.add_subplot(gs[1, 1])


def tag(ax, t):
    ax.text(-.14, 1.08, t, transform=ax.transAxes, fontweight='bold', fontsize=13)


# Panel A: scatter for the two adjacent contrasts, EF1 vs H3 overlaid, paired by gene
for ax, label in [(ax_a, CONTRASTS[0]), (ax_b, CONTRASTS[1])]:
    sub = uniq[uniq.comparison == label].dropna(subset=['rnaseq_log2fc'])
    for s in ['EF1', 'H3']:
        ax.scatter(sub.rnaseq_log2fc, sub[f'log2fc_{s}'], color=SCHEME_COLOR[s], s=28,
                   label=SCHEME_LABEL[s], zorder=3, alpha=.85)
    for _, r in sub.iterrows():
        ax.plot([r.rnaseq_log2fc, r.rnaseq_log2fc], [r.log2fc_EF1, r.log2fc_H3],
                color='grey', lw=.6, zorder=1)
    lim = max(sub[['rnaseq_log2fc', 'log2fc_EF1', 'log2fc_H3']].abs().max().max(), 1) * 1.15
    ax.plot([-lim, lim], [-lim, lim], ls='--', lw=.6, c='black', zorder=0)
    ax.axhline(0, lw=.5, c='#AAAAAA'); ax.axvline(0, lw=.5, c='#AAAAAA')
    ax.set_xlim(-lim, lim); ax.set_ylim(-lim, lim)
    ax.set_xlabel('RNA-seq log2FC'); ax.set_ylabel('qPCR log2FC')
    rho_ef1 = res.loc[res.comparison == label, 'rho_EF1'].iloc[0]
    rho_h3 = res.loc[res.comparison == label, 'rho_H3'].iloc[0]
    ax.set_title(f'{CONTRAST_LABEL[label]}\nρ(EF1)={rho_ef1:.2f}  ρ(H3)={rho_h3:.2f}', fontsize=9)
ax_a.legend(frameon=False, fontsize=7.5, loc='upper left')
tag(ax_a, 'A'); tag(ax_b, 'B')

# Panel C: grouped bars of rho per scheme per contrast
xpos = np.arange(len(CONTRASTS))
width = 0.25
for i, s in enumerate(schemes):
    ax_c.bar(xpos + (i - 1) * width, res[f'rho_{s}'], width, color=SCHEME_COLOR[s], label=SCHEME_LABEL[s])
ax_c.set_xticks(xpos, [CONTRAST_LABEL[c] for c in CONTRASTS], fontsize=7.5)
ax_c.set_ylabel('Spearman ρ (qPCR vs RNA-seq)')
ax_c.axhline(0, lw=.6, c='black')
ax_c.legend(frameon=False, fontsize=9, loc='upper center', bbox_to_anchor=(.5, -.18), ncol=3)
ax_c.set_title('Correlation is essentially unchanged by the normalizer')
tag(ax_c, 'C')

# Panel D: per-gene shift log2FC(H3) - log2FC(EF1), one strip per contrast
shift_data = []
for label in CONTRASTS:
    sub = uniq[uniq.comparison == label]
    shift = (sub.log2fc_H3 - sub.log2fc_EF1).dropna()
    shift_data.append(shift.values)
positions = np.arange(len(CONTRASTS))
parts = ax_d.violinplot(shift_data, positions=positions, showmeans=True, widths=0.7)
for pc in parts['bodies']:
    pc.set_facecolor(blue); pc.set_alpha(.35)
rng = np.random.default_rng(7)
for i, s in enumerate(shift_data):
    ax_d.scatter(np.full(len(s), i) + rng.uniform(-.06, .06, len(s)), s, color=blue, s=16, zorder=3)
ax_d.axhline(0, lw=.6, c='black', ls='--')
ax_d.set_xticks(positions, [CONTRAST_LABEL[c] for c in CONTRASTS], fontsize=7.5)
ax_d.set_ylabel('log2FC(H3) − log2FC(EF1), per assay')
ax_d.set_title('Normalizer swap shifts every assay by ~a constant')
tag(ax_d, 'D')

fig.savefig(ROOT / 'figures' / 'FigureS6_qpcr_normalization_sensitivity.png', dpi=240, bbox_inches='tight', pad_inches=0.15, facecolor='white')
fig.savefig(ROOT / 'figures' / 'FigureS6_qpcr_normalization_sensitivity.pdf', bbox_inches='tight', pad_inches=0.15)
plt.close(fig)
print('\nWrote figures/FigureS6_qpcr_normalization_sensitivity.png/.pdf')

for label in CONTRASTS:
    sub = uniq[uniq.comparison == label]
    shift = (sub.log2fc_H3 - sub.log2fc_EF1).dropna()
    print(f"{label}: shift mean={shift.mean():.3f} sd={shift.std():.3f} (n={len(shift)})")
```
