## Supplementary material for "Maternal RNA dynamics and energy-store changes during early embryogenesis in the kissing bug *Rhodnius prolixus*": Data S3 - Analysis code and outputs: 10_figure4_composite.py

```
"""Composite Figure 4: stacks the external biochemistry panels (A-C, Prism-style,
figures_manuscript/Figure4_metabolites_MZT_Rhodnius.png) above the pipeline-generated
metabolic-RNA panels (D-E, Figure3_metabolic_RNA.png from 06_figures.py), adding the
A/B/C panel tags that the external image lacks.

This step is not part of 06_figures.py because panels A-C come from a manually
produced external file, not from the synchronized tables. Re-run this script
whenever either source image changes.
"""
from pathlib import Path
from PIL import Image, ImageDraw, ImageFont
from common import ROOT, BASE

FONT = "/media/rodrigonunes/archiv/conda_pkgs/matplotlib-base-3.3.4-py36hd391965_0/lib/python3.6/site-packages/matplotlib/mpl-data/fonts/ttf/DejaVuSans-Bold.ttf"
TARGET_W = 2200

ac = Image.open(BASE / 'figures_manuscript/Figure4_metabolites_MZT_Rhodnius.png').convert('RGB')
de = Image.open(ROOT / 'figures/Figure3_metabolic_RNA.png').convert('RGB')

ac2 = ac.resize((TARGET_W, round(ac.height * TARGET_W / ac.width)), Image.LANCZOS)
de2 = de.resize((TARGET_W, round(de.height * TARGET_W / de.width)), Image.LANCZOS)

draw = ImageDraw.Draw(ac2)
font = ImageFont.truetype(FONT, 44)
for label, x in [('A', 15), ('B', 735), ('C', 1440)]:
    draw.text((x, 8), label, fill='black', font=font)

gap = 24
canvas = Image.new('RGB', (TARGET_W, ac2.height + gap + de2.height), 'white')
canvas.paste(ac2, (0, 0))
canvas.paste(de2, (0, ac2.height + gap))
canvas.save(ROOT / 'figures/Figure4_composite.png')
print('Wrote figures/Figure4_composite.png', canvas.size)
```
