## Supplementary material for "Maternal RNA dynamics and energy-store changes during early embryogenesis in the kissing bug *Rhodnius prolixus*": Data S3 - Analysis code and outputs: 11_figure3_qpcr.py

```
"""Rebuild Figure 3 (RT-qPCR of 21 assays compared with RNA-seq).

The original figure (produced in an earlier, unscripted session) placed
explanatory text ("no unique RNA-seq target", "no valid CI") inside the plot
area, overlapping data points and error bars in several rows. This script
reads the same authoritative source tables -- the project's qPCR statistics
workbook (Statistics / EF1 summary / Primers sheets, exported to
tables/qpcr_statistics.tsv, tables/qpcr_EF1_summary.tsv,
tables/qpcr_primers.tsv) and the existing RNA-seq comparison
(tables/qpcr_rnaseq_comparison.csv) -- and encodes the same information
without overlapping text:
  - assays without a unique RNA-seq target simply have no orange diamond
    (already marked with "*" on the gene label, per the caption);
  - the one gene x contrast pair with no data at all (RPRC009048 / juvenile
    hormone, no valid Ct at 6-12 h) is left blank rather than annotated;
  - the BH q < 0.05 flag is a small dagger glyph offset above the point
    instead of inline text.
"""
import numpy as np
import pandas as pd
import matplotlib
matplotlib.use('Agg')
import matplotlib.pyplot as plt
from scipy.stats import spearmanr
from common import ROOT

plt.rcParams.update({'font.family': 'DejaVu Sans', 'font.size': 12,
                      'axes.spines.top': False, 'axes.spines.right': False,
                      'xtick.labelsize': 11, 'ytick.labelsize': 11,
                      'pdf.fonttype': 42, 'svg.fonttype': 'none'})
orange = '#CF6500'

stats = pd.read_csv(ROOT / 'tables/qpcr_statistics.tsv', sep='\t')
summary = pd.read_csv(ROOT / 'tables/qpcr_EF1_summary.tsv', sep='\t')
primers = pd.read_csv(ROOT / 'tables/qpcr_primers.tsv', sep='\t').iloc[:21]
rnaseq = pd.read_csv(ROOT / 'tables/qpcr_rnaseq_comparison.csv')

GENE_LABEL = {
    'RpCPG_006135': 'RpCPG_006135', 'RPRC000561': 'RPRC000561*',
    'RPRC002377': 'RPRC002377 (tld)', 'RPRC002460': 'RPRC002460 (piwi2)',
    'RPRC002533': 'RPRC002533', 'RPRC005018': 'RPRC005018 (pumilio)',
    'RPRC005272': 'RPRC005272*', 'RPRC005817': 'RPRC005817',
    'RPRC006017': 'RPRC006017', 'RPRC008002': 'RPRC008002*',
    'RPRC008058': 'RPRC008058 (Notch)', 'RPRC008621': 'RPRC008621 (cv-2)',
    'RPRC009048': 'RPRC009048 (JH-related)', 'RPRC010204': 'RPRC010204',
    'RPRC011859': 'RPRC011859*', 'RPRC012270': 'RPRC012270 (hexokinase)',
    'RPRC013347': 'RPRC013347 (CalpA)', 'RPRC014398': 'RPRC014398 (kruppel)',
    'RPRC014774': 'RPRC014774', 'RPRC015365': 'RPRC015365 (Sog)',
    'XLOC_000260': 'XLOC_000260',
}
GENES = list(GENE_LABEL)
UNIQUE_TARGET = set(primers.loc[primers['No. exact loci'] == 1, 'Original ID']) - {'RPRC008002'}

CONTRASTS = [
    ('A', 'FE 0–6 h versus UNF', 'Unfertilized', '0–6 h', '0–6 h / não fertilizado'),
    ('B', 'FE 6–12 h versus FE 0–6 h', '0–6 h', '6–12 h', '6–12 h / 0–6 h'),
    ('C', 'FE 6–12 h versus UNF', 'Unfertilized', '6–12 h', '6–12 h / não fertilizado'),
]

summary_idx = summary.set_index(['Original ID', 'Condition'])
stats_idx = stats.set_index(['Original ID', 'Group A', 'Group B'])
rnaseq_idx = rnaseq.set_index(['gene', 'comparison'])

fig, axes = plt.subplots(1, 3, figsize=(16, 9), sharey=True, layout='constrained')
ypos = {g: len(GENES) - 1 - i for i, g in enumerate(GENES)}

for ax, (tag, title, condA, condB, rnaseq_label) in zip(axes, CONTRASTS):
    qpcr_vals, rnaseq_vals = [], []
    for gene in GENES:
        y = ypos[gene]
        row = stats_idx.loc[(gene, condA, condB)] if (gene, condA, condB) in stats_idx.index else None
        if row is not None and row['Figure symbol'] != 'Not tested':
            effect = row['Effect B−A (log2)']
            sA = summary_idx.loc[(gene, condA)]; sB = summary_idx.loc[(gene, condB)]
            se = np.sqrt(sA['SD −ΔΔCt'] ** 2 / sA['Valid n'] + sB['SD −ΔΔCt'] ** 2 / sB['Valid n'])
            ci = 1.96 * se
            ax.errorbar(effect, y, xerr=ci, fmt='o', color='black', ms=7, capsize=3, lw=1.4, zorder=3)
            if row['Global BH q'] < 0.05:
                ax.text(effect + ci, y, ' †', ha='left', va='center', fontsize=13, color='black')
            qpcr_vals.append((gene, effect))
        if gene in UNIQUE_TARGET and (gene, rnaseq_label) in rnaseq_idx.index:
            r = rnaseq_idx.loc[(gene, rnaseq_label)]
            if pd.notna(r['rnaseq_log2fc']):
                ax.scatter(r['rnaseq_log2fc'], y, marker='D', color=orange, s=55, zorder=3)
                rnaseq_vals.append((gene, r['rnaseq_log2fc']))
    ax.axvline(0, color='#AAAAAA', lw=.6, zorder=0)
    ax.set_yticks([ypos[g] for g in GENES], [GENE_LABEL[g] for g in GENES], fontsize=12)
    ax.set_xlabel('log2 change', fontsize=13)
    q = dict(qpcr_vals); rn = dict(rnaseq_vals)
    common = sorted(set(q) & set(rn))
    rho, p = spearmanr([q[g] for g in common], [rn[g] for g in common])
    agree = np.mean([np.sign(q[g]) == np.sign(rn[g]) for g in common])
    n_same_sign = sum(np.sign(q[g]) == np.sign(rn[g]) for g in common)
    ax.set_title(f'{title}\nρ = {rho:.2f}, P = {p:.3f} (n = {len(common)}); same sign {n_same_sign}/{len(common)}',
                 fontsize=11.5)

axes[0].scatter([], [], marker='o', color='black', label='RT-qPCR, mean −ΔΔCt (EF-1), 95% CI')
axes[0].scatter([], [], marker='D', color=orange, label='RNA-seq, log2[(mean TPM+1) ratio]')
fig.legend(loc='upper center', bbox_to_anchor=(0.5, 1.11), ncol=2, frameon=False, fontsize=13)

fig.savefig(ROOT / 'figures/Figure3_qpcr_comparison.png', dpi=600, bbox_inches='tight', pad_inches=0.15, facecolor='white')
fig.savefig(ROOT / 'figures/Figure3_qpcr_comparison.pdf', bbox_inches='tight', pad_inches=0.15)
plt.close(fig)
print('Wrote figures/Figure3_qpcr_comparison.png/.pdf')
```
