## Supplementary material for "Maternal RNA dynamics and energy-store changes during early embryogenesis in the kissing bug *Rhodnius prolixus*": Data S3 - Analysis code and outputs: 12_e9_sensitivity.py

```
"""Sensitivity of the early temporal classes (and especially the 204-gene
"transient increase" / UD class) to the choice of the FE 0-6 h library:
E9 (current) vs 0_a_6h_D (the library excluded from the primary analysis)
vs both combined as replicates.

Reproduces the exact class-definition logic of revision_local/scripts/01_build_reference.py
(lines ~85-95: sign of GFOLD in each contrast -> 2-letter trajectory code)
on three sets of GFOLD diff outputs:
  A = UNF vs E9 ; E9 vs D,E                         (current manuscript)
  B = UNF vs 0_a_6h_D ; 0_a_6h_D vs D,E              (0_a_6h_D replacing E9)
  C = UNF vs E9+0_a_6h_D ; E9+0_a_6h_D vs D,E        (both as replicates)
"""
import json
import numpy as np
import pandas as pd
from common import ROOT, BASE

GD = BASE / 'differential_expression/gfold_sensitivity_0a6hD'
GCOLS = ['gene', 'name', 'gfold', 'E', 'log2FC', 'RPKM1', 'RPKM2']


def load_gfold(path):
    return pd.read_csv(path, sep='\t', comment='#', header=None, names=GCOLS).set_index('gene')


def classes(early_path, late_path):
    g1, g2 = load_gfold(early_path), load_gfold(late_path)
    G = g1.add_suffix('_early').join(g2.add_suffix('_late'), how='inner')
    sgn = lambda v: np.where(v > 0, 'U', np.where(v < 0, 'D', 'n'))
    G['trajectory'] = [a + b for a, b in zip(sgn(G.gfold_early), sgn(G.gfold_late))]
    sets = {code: set(G.index[G.trajectory == code]) for code in ['Un', 'UD', 'nU', 'Dn', 'nD', 'DU']}
    return G, sets


SCENARIOS = {
    'A_E9_current': (GD / 'UNF_vs_E9.gfold', GD / 'E9_vs_6_12.gfold'),
    'B_0a6hD_replacing': (GD / 'UNF_vs_0_a_6h_D.gfold', GD / '0_a_6h_D_vs_6_12.gfold'),
    'C_E9_plus_0a6hD': (GD / 'UNF_vs_E9_0_a_6h_D.gfold', GD / 'E9_0_a_6h_D_vs_6_12.gfold'),
}

results = {}
for name, (ep, lp) in SCENARIOS.items():
    G, sets = classes(ep, lp)
    results[name] = (G, sets)
    print(f"\n=== {name} ===")
    for code, label in [('Un', 'early increase'), ('UD', 'transient increase'), ('nU', 'late increase'),
                         ('Dn', 'early decrease'), ('nD', 'late decrease'), ('DU', 'transient decrease')]:
        print(f"  {code} ({label}): n={len(sets[code])}")

# ---------------------------------------------------------------- recovery of the 204 UD genes
current_sets = json.loads((ROOT / 'tables/gene_sets.json').read_text())
current_UD = set(current_sets['UD'])
print(f"\nCurrent manuscript UD (transient increase) class: n={len(current_UD)}")

summary_rows = []
for name in SCENARIOS:
    _, sets = results[name]
    ud = sets['UD']
    inter = current_UD & ud
    union = current_UD | ud
    jaccard = len(inter) / len(union) if union else float('nan')
    recovered_pct = len(inter) / len(current_UD) * 100 if current_UD else float('nan')
    print(f"{name}: UD n={len(ud)}, overlap with current 204 = {len(inter)} "
          f"({recovered_pct:.1f}% of the 204 recovered), Jaccard={jaccard:.3f}")
    summary_rows.append({'scenario': name, 'UD_n': len(ud), 'overlap_with_current_204': len(inter),
                          'pct_of_204_recovered': recovered_pct, 'jaccard': jaccard})

summary = pd.DataFrame(summary_rows)
summary.to_csv(ROOT / 'tables/e9_sensitivity_UD_recovery.tsv', sep='\t', index=False)

# save full per-scenario gene sets for downstream GO/architecture/OXPHOS analysis
sets_out = {name: {code: sorted(s) for code, s in sets.items()} for name, (_, sets) in results.items()}
(ROOT / 'tables/e9_sensitivity_gene_sets.json').write_text(json.dumps(sets_out, indent=2))
print("\nWrote tables/e9_sensitivity_UD_recovery.tsv and tables/e9_sensitivity_gene_sets.json")
```
