## Supplementary material for "Maternal RNA dynamics and energy-store changes during early embryogenesis in the kissing bug *Rhodnius prolixus*": Data S3 - Analysis code and outputs: 13_figureS1_0a6hD.py

```
"""Rebuild Figure S1 (library-level PCA QC) including 0_a_6h_D, the FE 0-6 h
library excluded from the primary analysis.

0_a_6h_D was never carried through 01_build_reference.py's gene-level TPM
table (expression_library_TPM.tsv only has onf5,onf6,E9,D,E,F1,F2,P_*), so
this script quantifies it the same way (same Salmon index/quant.sf, same
GFF-derived transcript->gene map built from tables/transcript_features.tsv)
and adds it as one extra column -- it does not touch expression_library_TPM.tsv
or any other table, so no other figure/analysis in the manuscript is affected.

Panels:
  A. All libraries, as in the current manuscript's FigureS1 panel A, plus 0_a_6h_D.
  B. Primary retained libraries, as in the current manuscript's FigureS1 panel B,
     with 0_a_6h_D added (red, labeled "excluded") so its position relative to
     the retained set is visible directly, not just asserted.
  C. Local-run-only zoom (onf5, onf6, E9, 0_a_6h_D, D, E) -- no F1/F2 (different
     batch/protocol) or public references -- mirroring the original 2020 PCA
     ("Fertilized eggs 0h-12h") that this reanalysis is checking against.
"""
import re
import numpy as np
import pandas as pd
import matplotlib
matplotlib.use('Agg')
import matplotlib.pyplot as plt
from common import ROOT, load

A, X, F, G, sets = load()
orange = '#CF6500'; blue = '#0072B2'; grey = '#BFC5CA'; red = '#D55E00'
plt.rcParams.update({'font.family': 'DejaVu Sans', 'font.size': 9, 'axes.spines.top': False,
                      'axes.spines.right': False, 'pdf.fonttype': 42, 'svg.fonttype': 'none'})

# ---------------------------------------------------------------- quantify 0_a_6h_D
TR = pd.read_csv(ROOT / 'tables/transcript_features.tsv', sep='\t')
TR['short'] = TR.transcript.str.removeprefix('rna-').str.replace(r'\.\d+$', '', regex=True)
t2g = dict(zip(TR.short, TR.gene))


def qgene(p):
    q = pd.read_csv(p, sep='\t', index_col=0)
    ids = q.index.to_series().map(lambda s: t2g.get(re.sub(r'\.\d+$', '', s.split('|')[0].removeprefix('rna-'))))
    return q.TPM.groupby(ids).sum()


new_raw = qgene(ROOT.parent / 'salmon_quant_clean/0_a_6h_D/quant.sf')
# Re-derive TPM over the same protein-coding gene set X was built on, same renormalization logic
pc = X.index
new_tpm = new_raw.reindex(pc).fillna(0)
new_tpm = new_tpm / new_tpm.sum() * 1e6
X2 = X.copy()
X2['0_a_6h_D'] = new_tpm
print(f"0_a_6h_D quantified: {new_tpm.sum():.0f} TPM captured over {len(pc)} shared protein-coding genes "
      f"(budget check; compare to other libraries' pre-renorm capture in normalization_budgets.tsv)")


def tag(ax, t):
    ax.text(-.12, 1.08, t, transform=ax.transAxes, fontweight='bold', fontsize=13)


def pca_panel(ax, libraries, title, highlight=None, offsets=None):
    D = np.log2(X2[libraries] + 1)
    D = D.loc[(X2[libraries] >= 1).sum(axis=1) >= 2]
    D = D.loc[D.var(axis=1).nlargest(2000).index].T
    mat = D - D.mean(axis=0)
    u, s, v = np.linalg.svd(mat, full_matrices=False)
    xy = u[:, :2] * s[:2]
    var = s * s / (s * s).sum()
    offsets = offsets or {}
    for i, name in enumerate(libraries):
        if highlight and name in highlight:
            color = red
        elif name in ['F1', 'F2', 'P_UNF', 'P_h0']:
            color = grey
        elif name.startswith('P_'):
            color = orange
        else:
            color = blue
        marker = 's' if name.startswith('P_') else ('D' if (highlight and name in highlight) else 'o')
        ax.scatter(*xy[i], c=color, marker=marker, s=60 if (highlight and name in highlight) else 45,
                   edgecolors='black' if (highlight and name in highlight) else 'none', linewidths=.8, zorder=3)
        offset = offsets.get(name, (6, 8))
        ax.annotate(name, xy[i], xytext=offset, textcoords='offset points', fontsize=7,
                    fontweight='bold' if (highlight and name in highlight) else 'normal',
                    arrowprops=dict(arrowstyle='-', lw=.4, color='#888888'))
    ax.set(xlabel=f'PC1 ({100*var[0]:.1f}%)', ylabel=f'PC2 ({100*var[1]:.1f}%)', title=title)
    ax.margins(.3)


fig, axs = plt.subplots(1, 3, figsize=(12.8, 4.8), layout='constrained')

libs_all = list(X.columns) + ['0_a_6h_D']
offsets_all = {'onf5': (15, -32), 'onf6': (15, 27), 'E9': (15, 44), 'D': (15, -14), 'E': (15, 10),
               'F1': (7, 22), 'F2': (7, 5), '0_a_6h_D': (10, -28)}
pca_panel(axs[0], libs_all, 'A. All libraries (0_a_6h_D added)', highlight={'0_a_6h_D'}, offsets=offsets_all)

libs_primary = ['onf5', 'onf6', 'E9', 'D', 'E', 'P_h12', 'P_h24', 'P_h48', '0_a_6h_D']
pca_panel(axs[1], libs_primary, 'B. Primary retained set + 0_a_6h_D', highlight={'0_a_6h_D'}, offsets=offsets_all)

libs_local = ['onf5', 'onf6', 'E9', '0_a_6h_D', 'D', 'E']
pca_panel(axs[2], libs_local, 'C. Local-run libraries only\n(no F1/F2, no public series)', highlight={'0_a_6h_D'})

for ax, t in zip(axs, 'ABC'):
    tag(ax, t)

fig.savefig(ROOT / 'figures/FigureS1_library_QC_with_0a6hD.png', dpi=240, bbox_inches='tight', pad_inches=0.15, facecolor='white')
fig.savefig(ROOT / 'figures/FigureS1_library_QC_with_0a6hD.pdf', bbox_inches='tight', pad_inches=0.15)
plt.close(fig)
print('Wrote figures/FigureS1_library_QC_with_0a6hD.png/.pdf')
```
