## Supplementary material for "Maternal RNA dynamics and energy-store changes during early embryogenesis in the kissing bug *Rhodnius prolixus*": Data S3 - Analysis code and outputs: 14_e9_sensitivity_GO_architecture_oxphos.py

```
"""GO enrichment, gene architecture and OXPHOS tests for the E9-substitution
sensitivity scenarios B (0_a_6h_D replacing E9) and C (E9+0_a_6h_D combined),
mirroring exactly the primary-analysis code in 03_go_introns_metabolism.py
(GO block) and 01_build_reference.py (architecture block), plus a dedicated
OXPHOS re-test using 0_a_6h_D's own Salmon TPM for the FE 0-6h group mean.

This completes the checklist item from resposta_parecer.docx: "GO, arquitetura
(span/introns/3'UTR) e OXPHOS para B e C", needed before deciding whether the
204-gene UD class / Abstract highlight is E9-specific.
"""
from collections import defaultdict
from functools import lru_cache
import json, re
import numpy as np
import pandas as pd
from scipy.stats import hypergeom, mannwhitneyu
from common import ROOT, BASE, load, save, bh, dump

A, X, F, G, sets = load()
GD = BASE / 'differential_expression/gfold_sensitivity_0a6hD'
GCOLS = ['gene', 'name', 'gfold', 'E', 'log2FC', 'RPKM1', 'RPKM2']


def load_gfold(p):
    return pd.read_csv(p, sep='\t', comment='#', header=None, names=GCOLS).set_index('gene')


def build_scenario(early_path, late_path):
    g1, g2 = load_gfold(early_path), load_gfold(late_path)
    Gs = g1.add_suffix('_early').join(g2.add_suffix('_late'), how='inner')
    sgn = lambda v: np.where(v > 0, 'U', np.where(v < 0, 'D', 'n'))
    Gs['trajectory'] = [a + b for a, b in zip(sgn(Gs.gfold_early), sgn(Gs.gfold_late))]
    Gs['RPKM_UNF'] = Gs.RPKM1_early; Gs['RPKM_0_6'] = Gs.RPKM2_early; Gs['RPKM_6_12'] = Gs.RPKM2_late
    s = {code: sorted(Gs.index[Gs.trajectory == code]) for code in ['Un', 'UD', 'nU', 'Dn', 'nD', 'DU']}
    for name, mask in [('early_up', Gs.gfold_early > 0), ('early_down', Gs.gfold_early < 0),
                        ('late_up', Gs.gfold_late > 0), ('late_down', Gs.gfold_late < 0)]:
        s[name] = sorted(Gs.index[mask])
    s['nonDEG_expressed'] = sorted(set(Gs.index[(Gs.trajectory == 'nn') & (Gs.log2FC_early.abs() < .5) &
                                                  (Gs.log2FC_late.abs() < .5) &
                                                  (Gs[['RPKM_UNF', 'RPKM_0_6', 'RPKM_6_12']].max(axis=1) >= 1)]))
    return Gs, s


SCENARIOS = {
    'B_0a6hD_replacing': (GD / 'UNF_vs_0_a_6h_D.gfold', GD / '0_a_6h_D_vs_6_12.gfold'),
    'C_E9_plus_0a6hD': (GD / 'UNF_vs_E9_0_a_6h_D.gfold', GD / 'E9_0_a_6h_D_vs_6_12.gfold'),
}
built = {name: build_scenario(*paths) for name, paths in SCENARIOS.items()}
for name, (Gs, s) in built.items():
    print(f"{name}: nonDEG_expressed background n={len(s['nonDEG_expressed'])} "
          f"(primary analysis has {len(sets['nonDEG_expressed'])})")

# ============================================================== GO enrichment
terms = {}; aliases = {}; cur = None
for line in open(ROOT / 'inputs/go-basic.obo'):
    line = line.rstrip()
    if line == '[Term]': cur = {}; continue
    if line.startswith('['): cur = None; continue
    if cur is None: continue
    if line.startswith('id: '): cur['id'] = line[4:]; terms[cur['id']] = cur; cur['parents'] = []
    elif line.startswith('name: '): cur['name'] = line[6:]
    elif line.startswith('namespace: '): cur['namespace'] = line[11:]
    elif line.startswith('is_a: '): cur['parents'].append(line.split()[1])
    elif line.startswith('alt_id: '): aliases[line[8:]] = cur['id']
    elif line == 'is_obsolete: true': cur['obsolete'] = True


@lru_cache(None)
def ancestors(t):
    return frozenset([t]).union(*(ancestors(p) for p in terms.get(t, {}).get('parents', []) if p in terms))


p2g = json.loads((ROOT / 'tables/protein_to_gene.json').read_text())
emfile = BASE.parent / 'results_refseq_noF3/emapper/rpr_refseq_emapper.emapper.annotations'
em = pd.read_csv(emfile, sep='\t', skiprows=4, low_memory=False)
g2go = defaultdict(set)
for p, go in zip(em['#query'], em.GOs):
    if p not in p2g or pd.isna(go) or go == '-': continue
    for t in str(go).split(','):
        t = aliases.get(t, t)
        if t in terms and not terms[t].get('obsolete'): g2go[p2g[p]].update(ancestors(t))

go_rows = []
for name, (Gs, s) in built.items():
    bg = set(Gs.index[Gs[['RPKM_UNF', 'RPKM_0_6', 'RPKM_6_12']].max(axis=1) >= 1]) & set(g2go)
    tg = defaultdict(set)
    for g in bg:
        for t in g2go[g]: tg[t].add(g)
    eligible = {t: gs for t, gs in tg.items() if 10 <= len(gs) <= 500}
    print(f"{name}: GO background n={len(bg)}, {len(eligible)} eligible terms")
    for setname in ['early_up', 'UD', 'early_down', 'late_up', 'late_down']:
        target = set(s[setname]) & bg; n = len(target)
        for t, gs in sorted(eligible.items()):
            hit = target & gs; k = len(hit)
            p = hypergeom.sf(k - 1, len(bg), len(gs), n) if n else np.nan
            go_rows.append(dict(scenario=name, set=setname, GO=t, term=terms[t]['name'], k=k, n_set=n,
                                 term_size=len(gs), N_bg=len(bg), P=p))
GOdf = pd.DataFrame(go_rows)
for (sc, setname), ix in GOdf.groupby(['scenario', 'set']).groups.items():
    GOdf.loc[ix, 'q'] = bh(GOdf.loc[ix, 'P'].values)
save(GOdf, 'e9_sensitivity_GO_enrichment.tsv')
sig = GOdf[GOdf.q < .05]
print(f"\nGO: {len(sig)} term x set x scenario hits at q<0.05 (of {len(GOdf)} tested)")
sig_ud = sig[sig['set'] == 'UD']
print(f"Of those, {len(sig_ud)} are in the UD (transient increase) set specifically:")
if len(sig_ud):
    print(sig_ud[['scenario', 'term', 'k', 'n_set', 'q']].sort_values('q').to_string(index=False))
print("\nCounts of significant terms (q<0.05) by scenario x set:")
print(sig.groupby(['scenario', 'set']).size().unstack(fill_value=0))

# ============================================================== architecture
arch_rows = []
for name, (Gs, s) in built.items():
    for target in ['Un', 'UD', 'nU', 'Dn', 'nD', 'DU']:
        control = 'nonDEG_expressed'
        for feature in ['gene_span', 'representative_span', 'introns', 'utr3', 'max_introns', 'max_utr3']:
            a = F.loc[sorted(set(s[target]) & set(F.index)), feature].dropna()
            b = F.loc[sorted(set(s[control]) & set(F.index)), feature].dropna()
            if 'utr3' in feature: a = a[a > 0]; b = b[b > 0]
            if len(a) < 2 or len(b) < 2: continue
            test = mannwhitneyu(a, b, alternative='two-sided')
            arch_rows.append(dict(scenario=name, target=target, control=control, feature=feature,
                                   n_target=len(a), n_control=len(b), median_target=a.median(),
                                   median_control=b.median(), P=test.pvalue,
                                   rank_biserial=2 * test.statistic / (len(a) * len(b)) - 1))
ARdf = pd.DataFrame(arch_rows)
for sc, ix in ARdf.groupby('scenario').groups.items():
    ARdf.loc[ix, 'q'] = bh(ARdf.loc[ix, 'P'].values)
save(ARdf, 'e9_sensitivity_architecture_tests.tsv')
print("\nArchitecture (UD vs nonDEG_expressed), both scenarios:")
print(ARdf[(ARdf.target == 'UD')][['scenario', 'feature', 'n_target', 'median_target', 'median_control', 'q']].to_string(index=False))
# reference row: primary analysis UD vs nonDEG_expressed, for direct comparison
prim_rows = []
for feature in ['gene_span', 'representative_span', 'introns', 'utr3', 'max_introns', 'max_utr3']:
    a = F.loc[sorted(set(sets['UD']) & set(F.index)), feature].dropna()
    b = F.loc[sorted(set(sets['nonDEG_expressed']) & set(F.index)), feature].dropna()
    if 'utr3' in feature: a = a[a > 0]; b = b[b > 0]
    test = mannwhitneyu(a, b, alternative='two-sided')
    prim_rows.append(dict(feature=feature, n_target=len(a), median_target=a.median(), median_control=b.median(), P=test.pvalue))
print("\nFor reference, primary analysis (A, E9) UD vs nonDEG_expressed:")
print(pd.DataFrame(prim_rows).to_string(index=False))

# ============================================================== OXPHOS
old = pd.read_csv(BASE / 'figures_manuscript/TableS7_metabolic_modules.tsv', sep='\t')
old['gene'] = old.gene.map(lambda x: x if x.startswith('gene-') else 'gene-' + x)
oxphos_ids = sorted(set(old.loc[old.module == 'oxphos', 'gene']))

qsf_0a6hD = BASE / 'salmon_quant_clean/0_a_6h_D/quant.sf'
TR = pd.read_csv(ROOT / 'tables/transcript_features.tsv', sep='\t')
TR['short'] = TR.transcript.str.removeprefix('rna-').str.replace(r'\.\d+$', '', regex=True)
t2g = dict(zip(TR.short, TR.gene))


def qgene(p):
    q = pd.read_csv(p, sep='\t', index_col=0)
    ids = q.index.to_series().map(lambda s: t2g.get(re.sub(r'\.\d+$', '', s.split('|')[0].removeprefix('rna-'))))
    return q.TPM.groupby(ids).sum()


d_tpm = qgene(qsf_0a6hD).reindex(X.index).fillna(0)
d_tpm = d_tpm / d_tpm.sum() * 1e6

oxphos_rows = []
for name, our_0_6 in [('B_0a6hD_replacing', d_tpm), ('C_E9_plus_0a6hD', (X.E9 + d_tpm) / 2),
                       ('A_E9_current', X.E9)]:
    Ascn = pd.DataFrame({'our_UNF': X[['onf5', 'onf6']].mean(axis=1), 'our_0_6': our_0_6,
                          'our_6_12': X[['D', 'E']].mean(axis=1)})
    allgenes = set(Ascn.index[Ascn[['our_UNF', 'our_0_6', 'our_6_12']].max(axis=1) >= 1])
    ids = sorted(set(oxphos_ids) & allgenes)
    rest = sorted(allgenes - set(ids))
    for first, last in [('our_UNF', 'our_0_6'), ('our_0_6', 'our_6_12')]:
        v = np.log2((Ascn.loc[ids, last] + 1) / (Ascn.loc[ids, first] + 1))
        w = np.log2((Ascn.loc[rest, last] + 1) / (Ascn.loc[rest, first] + 1))
        r = mannwhitneyu(v, w, alternative='two-sided')
        oxphos_rows.append(dict(scenario=name, contrast=f'{last}_vs_{first}', n_oxphos=len(v), n_rest=len(w),
                                 median_log2FC_oxphos=v.median(), median_log2FC_rest=w.median(), P=r.pvalue))
OXdf = pd.DataFrame(oxphos_rows)
OXdf['q'] = bh(OXdf.P.values)
save(OXdf, 'e9_sensitivity_oxphos_tests.tsv')
print("\nOXPHOS vs rest-of-expressed-genes, all three scenarios:")
print(OXdf.to_string(index=False))
```
