## Supplementary material for "Maternal RNA dynamics and energy-store changes during early embryogenesis in the kissing bug *Rhodnius prolixus*": Data S3 - Analysis code and outputs: common.py

```
from pathlib import Path
import hashlib, json
import numpy as np
import pandas as pd

ROOT = Path(__file__).resolve().parents[1]
BASE = ROOT.parent
GENOME = BASE/'genome_GCF_049639745.1/unpacked/ncbi_dataset/data/GCF_049639745.1'
for name in ['inputs','tables','figures','logs','promoters','manuscript']:
    (ROOT/name).mkdir(exist_ok=True)

def save(df, name, index=False):
    df.to_csv(ROOT/'tables'/name, sep='\t', index=index, float_format='%.9g')

def bh(p):
    p=np.asarray(p,float); out=np.full(len(p),np.nan); valid=np.where(np.isfinite(p))[0]
    ix=valid[np.argsort(p[valid])]; n=len(ix)
    if n: out[ix]=np.minimum(1,np.minimum.accumulate((p[ix]*n/np.arange(1,n+1))[::-1])[::-1])
    return out

def dump(x,name):
    (ROOT/'tables'/name).write_text(json.dumps(x,indent=2,default=lambda v:v.item() if hasattr(v,'item') else str(v)))

def sha(path):
    h=hashlib.sha256()
    with open(path,'rb') as f:
        for b in iter(lambda:f.read(2**20),b''):h.update(b)
    return h.hexdigest()

def load():
    A=pd.read_csv(ROOT/'tables/expression_group_TPM.tsv',sep='\t',index_col=0)
    X=pd.read_csv(ROOT/'tables/expression_library_TPM.tsv',sep='\t',index_col=0)
    F=pd.read_csv(ROOT/'tables/gene_features.tsv',sep='\t',index_col=0)
    G=pd.read_csv(ROOT/'tables/early_trajectories.tsv',sep='\t',index_col=0)
    sets=json.loads((ROOT/'tables/gene_sets.json').read_text())
    return A,X,F,G,sets
```
