## Supplementary material for "Maternal RNA dynamics and energy-store changes during early embryogenesis in the kissing bug *Rhodnius prolixus*": Data S3 - Analysis code and outputs: robustez_zga.py

```
#!/usr/bin/env python3
"""
Robustez do sinal intronico nos genes ZGA — Pascual 2022 reanalisado.

  python3 robustez_zga.py

O RESULTADO A SER TESTADO
  ZGA intronic fold 48/12 = 4.42; matched null median 1.22; P = 0.0435

  Tres fragilidades justificam este script:

  1. P = 0,0435 passa raspando. Com 2.000 permutacoes, o erro de Monte Carlo
     sozinho e de ~±0,009 (1,96 x sqrt(p(1-p)/n)). Ou seja, o intervalo do
     proprio P cruza 0,05. Repetir com outra semente poderia dar 0,052 —
     mesma evidencia, conclusao oposta, o que e insustentavel.

  2. A razao e calculada sobre medias de valores minusculos (RPKM intronico
     de 0,006 a 0,025). Media e sensivel a cauda: se meia duzia de genes
     carrega a razao, nao ha fenomeno de conjunto, ha seis genes.

  3. Media pressupoe que faz sentido somar os genes. Com distribuicao
     assimetrica, a mediana conta outra historia — e se as duas discordarem,
     isso precisa aparecer no texto, nao ser escondido pela escolha da
     estatistica.

O QUE ESTE SCRIPT FAZ
  [1] P com 20.000 permutacoes e intervalo de confianca de Monte Carlo
  [2] Estabilidade entre sementes independentes
  [3] Jackknife leave-one-out: influencia de cada gene sobre a razao
  [4] Razao e P depois de remover os genes mais influentes
  [5] Intervalo de confianca da razao por bootstrap dos genes
  [6] A mesma razao usando MEDIANA em vez de media
"""

import numpy as np
import pandas as pd

import zga_common as Z

N_PERM = 20000
N_BOOT = 10000
SEMENTES = [7, 17, 42, 101, 2026]

d = Z.carregar()
Ir, E, g, zga = d["Ir"], d["E"], d["g"], d["zga"]

z = [x for x in zga if x in g]
nz = [x for x in g if x not in zga]
bins = pd.qcut(np.log10(E.loc[g, "h48"] + 1), 20, labels=False, duplicates="drop")
zb = bins[z].value_counts()
nb = pd.Series(bins[nz])

obs = Z.fold(Ir, z)
print(f"\nZGA n={len(z)}   razao observada 48/12 = {obs:.3f}")


def nulo(n_perm, semente, alvo_bins, alvo_n):
    """Amostra genes nao-ZGA casados por bin de expressao em h48."""
    rng = np.random.default_rng(semente)
    # Pre-indexar por bin: sortear de uma lista por bin e muito mais rapido
    # que filtrar a Series inteira a cada iteracao (era 20.000 x 20 filtragens).
    por_bin = {b: nb.index[nb == b].to_numpy() for b in alvo_bins.index}
    out = np.empty(n_perm)
    for i in range(n_perm):
        ids = np.concatenate([rng.choice(por_bin[b], n, replace=True)
                              for b, n in alvo_bins.items()])
        out[i] = Z.fold(Ir, ids)
    return out


# ---------------------------------------------------------------------------
print("\n[1] Permutacoes: 2.000 -> 20.000")
# ---------------------------------------------------------------------------
null = nulo(N_PERM, 7, zb, len(z))
p = (np.sum(null >= obs) + 1) / (N_PERM + 1)
ic = 1.96 * np.sqrt(p * (1 - p) / N_PERM)
print(f"  P = {p:.4f}  (IC 95% de Monte Carlo: {max(p-ic,0):.4f} a {p+ic:.4f})")
print(f"  nulo: mediana {np.median(null):.3f}, "
      f"percentil 95 {np.percentile(null,95):.3f}, max {null.max():.3f}")
if p + ic >= 0.05 > p:
    print("  ATENCAO: o IC do proprio P cruza 0,05. Reportar P e o IC, nao so o P.")

# ---------------------------------------------------------------------------
print("\n[2] Estabilidade entre sementes")
# ---------------------------------------------------------------------------
ps = []
for s in SEMENTES:
    n_ = nulo(5000, s, zb, len(z))
    ps.append((np.sum(n_ >= obs) + 1) / 5001)
    print(f"  semente {s:5d}: P = {ps[-1]:.4f}")
print(f"  amplitude entre sementes: {min(ps):.4f} a {max(ps):.4f}")

# ---------------------------------------------------------------------------
print("\n[3] Jackknife — influencia de cada gene")
# ---------------------------------------------------------------------------
# Remover UM gene e recalcular. Se a razao desabar ao tirar um unico gene,
# o resultado e daquele gene e nao do conjunto.
h48, h12 = Ir.loc[z, "h48"], Ir.loc[z, "h12"]
n = len(z)
s48, s12 = h48.sum(), h12.sum()
eps = 1e-4
loo = pd.Series({gene: ((s48 - h48[gene]) / (n - 1) + eps)
                        / ((s12 - h12[gene]) / (n - 1) + eps)
                 for gene in z})
delta = (loo - obs).abs().sort_values(ascending=False)
print(f"  razao sem cada gene: {loo.min():.3f} a {loo.max():.3f}")
print(f"  os 10 genes mais influentes:")
for gene in delta.index[:10]:
    print(f"    {gene:24s} razao sem ele {loo[gene]:.3f}  "
          f"(delta {loo[gene]-obs:+.3f})  RPKM h48 {h48[gene]:.4f}")

# ---------------------------------------------------------------------------
print("\n[4] Razao e P removendo os genes mais influentes")
# ---------------------------------------------------------------------------
# O teste que importa: a conclusao sobrevive sem os outliers?
print(f"  {'removidos':>10}  {'n':>5}  {'razao':>7}  {'P':>8}")
linhas = []
for k in (0, 1, 3, 5, 10, 20):
    z_k = [x for x in z if x not in set(delta.index[:k])]
    zb_k = bins[z_k].value_counts()
    o_k = Z.fold(Ir, z_k)
    n_k = nulo(5000, 7, zb_k, len(z_k))
    p_k = (np.sum(n_k >= o_k) + 1) / 5001
    print(f"  {k:>10}  {len(z_k):>5}  {o_k:>7.3f}  {p_k:>8.4f}")
    linhas.append(dict(removidos=k, n=len(z_k), razao=o_k, P=p_k))
pd.DataFrame(linhas).to_csv("robustez_remocao_outliers.tsv", sep="\t", index=False)

# ---------------------------------------------------------------------------
print("\n[5] Bootstrap da razao (reamostra os genes ZGA)")
# ---------------------------------------------------------------------------
# O teste de permutacao responde "isto seria esperado ao acaso?".
# O bootstrap responde outra pergunta, igualmente necessaria para o texto:
# "qual a incerteza da propria razao de 4,42?".
rng = np.random.default_rng(7)
zarr = np.array(z)
bs = np.empty(N_BOOT)
for i in range(N_BOOT):
    ids = rng.choice(zarr, len(zarr), replace=True)
    bs[i] = (h48[ids].mean() + eps) / (h12[ids].mean() + eps)
lo, hi = np.percentile(bs, [2.5, 97.5])
print(f"  razao {obs:.3f}  IC 95% de bootstrap: {lo:.3f} a {hi:.3f}")
if lo <= 1:
    print("  ATENCAO: o IC inclui 1. A razao nao e distinguivel de 'sem mudanca'.")

# ---------------------------------------------------------------------------
print("\n[6] Mediana em vez de media")
# ---------------------------------------------------------------------------
med = (h48.median() + eps) / (h12.median() + eps)
print(f"  razao das medias   : {obs:.3f}")
print(f"  razao das medianas : {med:.3f}")
print(f"  genes com h48 > h12: {int((h48 > h12).sum())} de {n} "
      f"({100*(h48 > h12).mean():.1f}%)")
# Teste pareado nao-parametrico, sem pressupor a forma da distribuicao.
from scipy.stats import wilcoxon
try:
    w = wilcoxon(h48.values, h12.values, alternative="greater")
    print(f"  Wilcoxon pareado (h48 > h12): P = {w.pvalue:.2e}")
except ValueError as e:
    print(f"  Wilcoxon nao aplicavel: {e}")

# ---------------------------------------------------------------------------
pd.DataFrame({"jackknife_razao_sem_o_gene": loo,
              "delta": loo - obs,
              "RPKM_h48": h48, "RPKM_h24": Ir.loc[z, "h24"],
              "RPKM_h12": h12}).sort_values("delta", key=abs, ascending=False) \
  .to_csv("robustez_jackknife_por_gene.tsv", sep="\t")

print("\nArquivos: robustez_jackknife_por_gene.tsv, robustez_remocao_outliers.tsv")
```
