## Supplementary material for "Maternal RNA dynamics and energy-store changes during early embryogenesis in the kissing bug *Rhodnius prolixus*": Data S3 - Analysis code and outputs: run_depletion.sh

```
#!/usr/bin/env bash
source /media/rodrigonunes/archiv2/sequences/rhodnius/reanalysis_2026_pipeline/config.sh
RRNA_DIR="${WORKDIR}/rrna_depletion"
CLEAN_FASTQ_DIR="${RRNA_DIR}/clean_fastq"
DEPLETION_REF="${RRNA_DIR}/ref/depletion_reference.fasta"
NCPU=$(nproc)

declare -A SAMPLE_FASTQ=(
  [onf5]="${FASTQ_DIR}/0-6_nonfert_onf5.fastq.gz"
  [onf6]="${FASTQ_DIR}/0-6_nonfert_onf6.fastq.gz"
  [F1]="${FASTQ_DIR}/0-6_fert_F1.fastq.gz"
  [F2]="${FASTQ_DIR}/0-6_fert_F2.fastq.gz"
  [E9]="${FASTQ_DIR}/0-6_fert_E9.fastq.gz"
  [D]="${FASTQ_DIR}/6-12_fert_D.fastq.gz"
  [E]="${FASTQ_DIR}/6-12_fert_E.fastq.gz"
)

for sample in onf5 onf6 F1 F2 E9 D E; do
  fastq="${SAMPLE_FASTQ[$sample]}"
  clean_out="${CLEAN_FASTQ_DIR}/${sample}.clean.fastq.gz"
  log="${RRNA_DIR}/logs/${sample}_bwa_deplete.log"

  if [ -s "$clean_out" ]; then
    echo "[skip] $sample já filtrado"
    continue
  fi

  echo "[filtrando] $sample <- $fastq"
  bwa mem -t "$NCPU" "$DEPLETION_REF" "$fastq" 2> "$log" \
    | samtools view -@ "$NCPU" -b -f 4 - \
    | samtools sort -@ "$NCPU" -n -o "${CLEAN_FASTQ_DIR}/${sample}.unmapped.bam" -

  samtools fastq "${CLEAN_FASTQ_DIR}/${sample}.unmapped.bam" 2>> "$log" | gzip > "$clean_out"
  rm -f "${CLEAN_FASTQ_DIR}/${sample}.unmapped.bam"

  n_total=$(( $(zcat "$fastq" | wc -l) / 4 ))
  n_clean=$(( $(zcat "$clean_out" | wc -l) / 4 ))
  n_removed=$(( n_total - n_clean ))
  pct=$(awk -v r="$n_removed" -v t="$n_total" 'BEGIN{printf "%.2f", (r/t)*100}')
  echo "  $sample: total=$n_total removido=$n_removed (${pct}%) limpo=$n_clean"
done
echo "=== TODAS AS AMOSTRAS FILTRADAS ==="
```
