## Supplementary material for "Maternal RNA dynamics and energy-store changes during early embryogenesis in the kissing bug *Rhodnius prolixus*": Data S3 - Analysis code and outputs: run_star_clean.sh

```
#!/usr/bin/env bash
source /media/rodrigonunes/archiv2/sequences/rhodnius/reanalysis_2026_pipeline/config.sh
CLEAN_FASTQ_DIR="${WORKDIR}/rrna_depletion/clean_fastq"
CLEAN_ALIGN_DIR="${WORKDIR}/star_alignments_rrna_depleted"
mkdir -p "$CLEAN_ALIGN_DIR"
NCPU=$(nproc)

for sample in onf5 onf6 F1 F2 E9 D E; do
  fastq="${CLEAN_FASTQ_DIR}/${sample}.clean.fastq.gz"
  if [ ! -s "$fastq" ]; then
    echo "[ERRO] $sample: fastq limpo nao encontrado em $fastq"
    continue
  fi
  out_prefix="${CLEAN_ALIGN_DIR}/${sample}."
  if [ -f "${out_prefix}Aligned.sortedByCoord.out.bam" ] && [ -f "${out_prefix}Log.final.out" ]; then
    echo "[skip] $sample ja alinhado (limpo)"
    continue
  fi
  echo "[align] $sample <- $fastq"
  STAR \
    --runMode alignReads \
    --genomeDir "$STAR_INDEX_DIR" \
    --readFilesIn "$fastq" \
    --readFilesCommand zcat \
    --outSAMtype BAM SortedByCoordinate \
    --quantMode TranscriptomeSAM GeneCounts \
    --outFilterMultimapNmax "$STAR_OUT_FILTER_MULTIMAP_NMAX" \
    --outFilterMismatchNoverLmax "$STAR_OUT_FILTER_MISMATCH_NOVER_LMAX" \
    --runThreadN "$NCPU" \
    --outFileNamePrefix "$out_prefix" \
    > "${LOG_DIR}/03b_star_align_clean_${sample}.log" 2>&1
  samtools index "${out_prefix}Aligned.sortedByCoord.out.bam"
done

echo ""
echo "=== Mapping rate summary (dados limpos de rRNA) ==="
printf "%-10s %-15s %-15s\n" "sample" "input_reads" "uniquely_mapped_%"
for log in "${CLEAN_ALIGN_DIR}"/*Log.final.out; do
  sample=$(basename "$log" | sed 's/\.Log\.final\.out//')
  reads=$(grep "Number of input reads" "$log" | awk -F'\t' '{print $2}')
  rate=$(grep "Uniquely mapped reads %" "$log" | awk -F'\t' '{print $2}')
  printf "%-10s %-15s %-15s\n" "$sample" "$reads" "$rate"
done | tee "${WORKDIR}/mapping_rate_summary_rrna_depleted.tsv"
echo "=== TODAS AS AMOSTRAS REALINHADAS ==="
```
