## Supplementary material for "Maternal RNA dynamics and energy-store changes during early embryogenesis in the kissing bug *Rhodnius prolixus*": Data S3 - Analysis code and outputs: zga_common.py

```
#!/usr/bin/env python3
"""
Definicoes compartilhadas da reanalise Pascual 2022 — ZGA em Rhodnius.

POR QUE ESTE ARQUIVO EXISTE
  A definicao dos conjuntos ZGA / estaveis / decaimento materno estava escrita
  dentro do heredoc do pascual2022_intron_exon.sh. Qualquer analise nova que
  precisasse desses conjuntos teria que copiar o codigo — e copia de definicao
  diverge em silencio. Um limiar mudado num arquivo e nao no outro produz duas
  respostas diferentes para a mesma pergunta, sem erro nenhum.

  Aqui a definicao e uma so. Quem mudar um limiar muda para todo mundo.

USO
  import zga_common as Z
  d = Z.carregar()
  d['zga'], d['stable'], d['mat'], d['Ir'], d['E'], d['I'], d['A']
"""

import collections
import os
import re

import numpy as np
import pandas as pd

BASE = "/media/rodrigonunes/archiv2/sequences/rhodnius/reanalysis_2026"
GTF = f"{BASE}/genome_GCF_049639745.1/annotation.gtf"
OUT = f"{BASE}/pascual2022_intron_exon"
# ---------------------------------------------------------------------------
# Quantificacao deste estudo: preferir as bibliotecas depletadas de rRNA.
#
# O salmon_quant original foi rodado nos FASTQ trimados ANTES da deplecao — o
# cmd_info.json aponta para trimmed/clean/, no archiv1. Consequencia: 14,7%
# (onf5) a 54,5% (E9) do TPM dessas quantificacoes esta em rRNA (18S
# XR_012457232, 28S XR_012459185, 5.8S XR_012457231, rRNA mitocondrial
# ICG89_mgr02 e o modelo MSTRG.7542.4 sobre um locus de rRNA). O STAR/GFOLD nao
# tem esse problema: nos read_cnt o rRNA e 0,00%.
#
# A renormalizacao sobre codificantes mascara o efeito, mas depender dela e
# fragil. Se salmon_quant_clean existir, ele e usado.
OURQ_CLEAN = f"{BASE}/salmon_quant_clean"
OURQ_RAW = f"{BASE}/salmon_quant"
if os.path.isdir(OURQ_CLEAN) and os.path.exists(f"{OURQ_CLEAN}/onf5/quant.sf"):
    OURQ = OURQ_CLEAN
else:
    OURQ = OURQ_RAW
    import sys as _sys
    _sys.stderr.write(
        "AVISO: usando salmon_quant (COM rRNA residual: 14,7% a 54,5% do TPM).\n"
        "       Para corrigir, quantifique os FASTQ ja depletados:\n"
        "       for s in onf5 onf6 E9 D E F1 F2; do salmon quant "
        "-i salmon_index_GCF_049639745.1/index -l A "
        "-r rrna_depletion/clean_fastq/$s.clean.fastq.gz -p 8 "
        "-o salmon_quant_clean/$s; done\n")

AMOSTRAS_P = ["UNF", "h0", "h12", "h24", "h48"]
NOSSAS = ["onf5", "onf6", "E9", "D", "E"]
EXCLUIDAS = ["F1", "F2"]

G = lambda g: g if g.startswith("gene-") else "gene-" + g
TX = lambda t: re.sub(r"\.\d+$", "", t.split("|")[0].replace("rna-", ""))
ATTR = re.compile(r'(\w+)[= ]"?([^";]+)"?')


def _attrs(a):
    d = {}
    for m in ATTR.finditer(a):
        d.setdefault(m.group(1), m.group(2).strip())
    return d


def _gid(d):
    for k in ("gene_id", "geneID", "gene", "Parent", "locus_tag"):
        if k in d:
            return G(d[k].split(":")[-1])
    return None


def _tid(d):
    for k in ("transcript_id", "Parent", "ID"):
        if k in d:
            return TX(d[k].split(":")[-1])
    return None


def ler_gtf():
    """Devolve (t2g, exons_por_gene, biotipo_por_gene)."""
    t2g, ex, bio = {}, collections.defaultdict(list), {}
    for l in open(GTF):
        f = l.split("\t")
        if len(f) < 9:
            continue
        if f[2] in ("transcript", "mRNA"):
            d = _attrs(f[8])
            t, g = _tid(d), _gid(d)
            if t and g:
                t2g[t] = g
        if f[2] == "exon":
            d = _attrs(f[8])
            g = _gid(d) or (t2g.get(_tid(d)) if _tid(d) else None)
            if g:
                ex[g].append((int(f[3]), int(f[4])))
        if f[2] == "gene":
            d = _attrs(f[8])
            g = _gid(d)
            if g:
                bio[g] = d.get("gene_biotype", d.get("gene_type", "NA"))
    return t2g, ex, bio


def tpm_por_gene(caminho_quant, t2g):
    q = pd.read_csv(caminho_quant, sep="\t", index_col=0)
    return q.TPM.groupby(q.index.map(lambda x: t2g.get(TX(x)))).sum()


def carregar(verbose=True):
    os.chdir(OUT)
    t2g, ex, bio = ler_gtf()

    T = pd.read_csv("pascual_gene_TPM.tsv", sep="\t", index_col=0)

    ours = {s: tpm_por_gene(f"{OURQ}/{s}/quant.sf", t2g)
            for s in NOSSAS + EXCLUIDAS}
    O = pd.DataFrame(ours).fillna(0)
    O = O[[str(i).startswith("gene-") for i in O.index]]

    A = T.join(pd.DataFrame({
        "our_UNF": O[["onf5", "onf6"]].mean(axis=1),
        "our_0_6": O.E9,
        "our_6_12": O[["D", "E"]].mean(axis=1),
    }), how="inner")

    # Codificantes de proteina — mesma regra do script original:
    # gene_biotype quando existe, senao prefixo XM_/NM_ do RefSeq.
    pc_bio = {g for g, b in bio.items() if b == "protein_coding"}
    pc_tx = {g for t, g in t2g.items() if t.startswith(("XM_", "NM_"))}
    pc = pc_bio if len(pc_bio) >= 1000 else (pc_tx if len(pc_tx) >= 1000 else None)
    if pc:
        A = A[[g in pc for g in A.index]]

    # ----- mesma base para as duas bases de dados -----
    # O indice deste estudo tambem contem transcritos do StringTie (MSTRG), que
    # absorvem uma fatia desigual do orcamento de TPM de cada biblioteca: ~19%
    # em onf5/onf6/D/E mas 48% no E9. Em TPM bruto por gene, o E9 fica desinflado
    # ~1,6x em relacao as demais — artefato de contabilidade do indice, nao
    # biologia. Sem esta correcao nossas bibliotecas parecem "desligadas" e o
    # conjunto ZGA incha de 353 para 395 genes.
    _c = ["UNF", "h12", "h24", "h48", "our_UNF", "our_0_6", "our_6_12"]
    _c = [c for c in _c if c in A.columns]
    if verbose:
        print("TPM capturado nos codificantes compartilhados, antes da renormalizacao: "
              + ", ".join(f"{k} {v/1e4:.0f}%" for k, v in A[_c].sum().items()))
    A[_c] = A[_c].div(A[_c].sum(axis=0), axis=1) * 1e6

    # ----- conjuntos genicos (identicos ao passo 5 do pipeline) -----
    pre = A[["h12", "our_UNF", "our_0_6", "our_6_12"]].max(axis=1)
    lfc = np.log2((A.h48 + 1) / (A.h12 + 1))
    sharp = A.index[(pre < 1) & (A.h48 >= 10)]
    grad = A.index[(pre >= 1) & (lfc >= 2) & (A.h48 >= 10)
                   & (A[["our_UNF", "our_0_6", "our_6_12"]].max(axis=1) < A.h48 / 4)]
    zga = set(sharp) | set(grad)
    stable = set(A.index[(A.our_UNF >= 10) & (lfc.abs() < 0.5)])
    mat = set(A.index[(A.our_UNF >= 10) & (A.h12 >= 10) & (lfc <= -1)])

    # ----- contagens exonicas e intronicas -----
    E_, I_, ilen = {}, {}, None
    for s in AMOSTRAS_P:
        q = pd.read_csv(f"qie_{s}/quant.sf", sep="\t", index_col=0)
        isI = q.index.str.contains("__I")
        I_[s] = q[isI].NumReads.groupby(q[isI].index.str.split("__I").str[0]).sum()
        E_[s] = q[~isI].NumReads.groupby(q[~isI].index.map(lambda x: t2g.get(TX(x)))).sum()
        if s == "h12":
            ilen = q[isI].Length.groupby(q[isI].index.str.split("__I").str[0]).sum()

    E = pd.DataFrame(E_).fillna(0)
    I = pd.DataFrame(I_).reindex(E.index).fillna(0)
    tot = E.sum() + I.sum()

    g = E.index.intersection(ilen.index)
    g = g[ilen[g] >= 500]
    Ir = I.loc[g].div(ilen[g] / 1e3, axis=0).div(tot / 1e6, axis=1)

    if verbose:
        print(f"genes compartilhados (codificantes): {len(A)}")
        print(f"ZGA {len(zga)} (sharp {len(sharp)})  estaveis {len(stable)}  "
              f"decaimento materno {len(mat)}")
        print(f"genes com intron >=500 nt quantificavel: {len(g)}")

    return dict(A=A, O=O, T=T, t2g=t2g, ex=ex, bio=bio, pc=pc,
                zga=zga, sharp=set(sharp), grad=set(grad),
                stable=stable, mat=mat,
                E=E, I=I, Ir=Ir, g=g, ilen=ilen, tot=tot)


def fold(Ir, ids, eps=1e-4):
    """Razao das MEDIAS de RPKM intronico entre 48 h e 12 h."""
    return (Ir.loc[ids, "h48"].mean() + eps) / (Ir.loc[ids, "h12"].mean() + eps)
```
